# Deuterium Labeling Reveals Physiological Regulation of Compartmentalized Bile Acid Metabolism

**DOI:** 10.64898/2026.12.03.771164

**Authors:** Xiaorong Fu, Benjamin A. Kugler, Sami F. Qadri, Shunxing Rong, Adrianna Maurer, Mauricio Velasquez, Justin A. Fletcher, Blanka Kucejova, Melissa Inigo-Vollmer, Amin Amin, Sean Slater, Matthew A. Mitsche, Stanislaw Deja, Jeffrey G. McDonald, Jay D. Horton, John P. Thyfault, Shawn C. Burgess

**Affiliations:** Center for Human Nutrition; Department of Internal Medicine; Department of Clinical Nutrition; Department of Molecular Genetics; Department of Pharmacology, The University of Texas Southwestern Medical Center, Dallas, TX 75390, USA; Departments of Cell Biology and Physiology; Internal Medicine and KU Diabetes Institute; Kansas Center for Metabolism and Obesity Research, Kansas Medical Center, Kansas City, KS, USA; Kansas City VA Medical Center, Kansas City, MO, USA; Department of Medicine, University of Helsinki, Helsinki University Hospital and Minerva Foundation Institute for Medical Research, Helsinki, Finland.

**Keywords:** cholesterol synthesis, bile acid synthesis, reverse cholesterol transport, exercise, bile acid sequestrant, deuterated water, metabolic flux analysis

## Abstract

Bile acid (BA) synthesis is a major mechanism of cholesterol disposal, yet which cholesterol pools supply this pathway remains unclear. Using deuterated water (^2^H_2_O) labeling, high-resolution mass spectrometry and metabolic flux analysis (MFA), we resolved three cholesterol sources for BA synthesis in mice: newly synthesized hepatic cholesterol, preexisting hepatic cholesterol and a distinct unlabeled cholesterol source channeled to BA synthesis without equilibrating with the measured hepatic pool. Nonstationary MFA confirmed channeling after accounting for cholesterol and BA turnover and revealed greater channeling to the cholic acid-derived than the chenodeoxycholic acid-derived pathway. Cholesterol sources varied with nutritional state and SREBP-2 activation. Exercise and BA sequestration both increased BA synthesis, but exercise increased the channeled contribution, whereas sequestration markedly increased hepatic cholesterol synthesis and its conversion to BAs. These findings reveal physiologically responsive compartmentalization of BA synthesis and suggest a strategy for investigating cholesterol dynamics in humans.

**Graphical Abstract:** 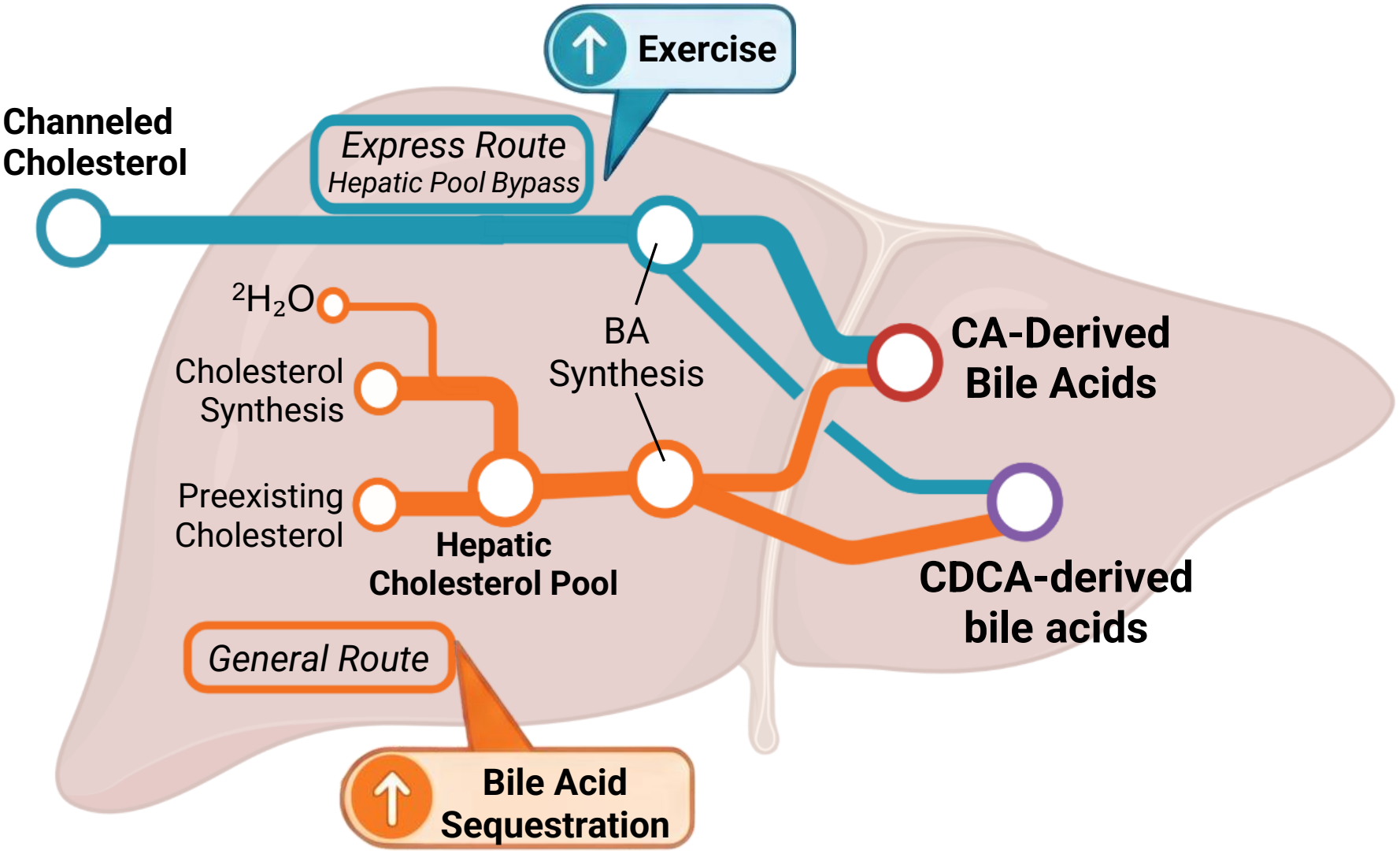

## Introduction

Cholesterol is synthesized in most tissues, with the liver and intestine being major sites of synthesis ^1^. Cholesterol synthesis is transcriptionally regulated by sterol regulatory element binding protein-2 (SREBP-2) ^2^, and dysregulation of cholesterol metabolism contributes to cancer, demyelinating disease, fatty liver disease, and, most notably, atherosclerosis ^3–6^. The primary mechanism for cholesterol catabolism is conversion to bile acids (BAs) in the liver ^7^, although direct secretion into bile via ABCG5/8 is also an important disposal mechanism ^8,9^. BAs secreted into the small intestine promote lipid absorption. Most return to the liver via enterohepatic circulation, but ∼5% are excreted per cycle ^7^. Homeostasis is maintained by BA-mediated FXR activation to repress Cyp7a1 transcription, and in rodents cholesterol-derived oxysterols induce Cyp7a1 transcription by LXR activation ^10^. Beyond this feedback regulation, BAs activate receptors that broadly regulate nutrient and energy metabolism ^11–14^.

Long-standing evidence suggests that certain cholesterol pools are earmarked for catabolism to BAs. Radiolabeled cholesterol in LDL, HDL, or chylomicrons is rapidly converted to BAs, suggesting selective channeling of lipoprotein-derived cholesterol ^15^. Preferential utilization of HDL cholesterol further suggests that reverse cholesterol transport may be a prioritized source. Radiotracer studies ^16–20^ and ^13^C mass isotopomer distribution analysis ^21^ demonstrate that newly synthesized cholesterol is rapidly incorporated into BAs but does not fully displace preexisting cholesterol. These observations suggest three potential sources: newly synthesized hepatic cholesterol, preexisting hepatic cholesterol, and a distinct unlabeled cholesterol source channeled to BA synthesis without equilibrating with the measured hepatic pool. Moreover, distinct zonal distributions of BA synthetic enzymes across the hepatic lobule may contribute to compartmentalized BA synthesis ^22^. Whether individual BA species access the same cholesterol pools or whether their utilization changes with physiological conditions remains poorly understood.

Interventions that improve cholesterol homeostasis by stimulating BA metabolism may also act on specific cholesterol pools. BA sequestrants (BASeq) lower LDL cholesterol by increasing BA excretion and may promote conversion of newly synthesized cholesterol to BAs ^16,23^. However, they also markedly increase cholesterol synthesis, raising the question of whether specific pools are preferentially utilized or BA labeling simply reflects increased availability of new cholesterol. Exercise also increases BA synthesis and improves cholesterol homeostasis ^24–26^. Exercise increases markers of reverse cholesterol transport in humans ^27^ and promotes cholesterol efflux from macrophages and cholesterol transport to the liver in mice ^28,29^, suggesting that exercise may preferentially promote the catabolism of extrahepatic cholesterol.

Conventional approaches for resolving cholesterol-source contributions are technically challenging in mice and impractical for routine studies in humans. Deuterated water (^2^H_2_O) labels newly synthesized cholesterol by incorporating ^2^H into hydrogen positions derived from NADPH, acetyl-CoA, and water ^1,30^ (Fig. 1), which can be quantified by mass spectrometry (MS) ^31,32^. The effective number of hydrogen-labeling sites in hepatic cholesterol is ∼30 in vivo ^33^, and many of these hydrogens are retained during BA synthesis. In contrast, BAs made from preexisting cholesterol acquire ^2^H at only a few sites that vary among BA species (Fig. 1). These distinct labeling patterns allow cholesterol precursor contributions to be quantified. Moreover, failure of a homogeneous hepatic cholesterol pool to account for the isotopic composition of BAs indicates compartmentalized or selective utilization of cholesterol pools. Isotopomer spectral analysis (ISA) uses overdetermined cholesterol isotopomer distributions to estimate precursor contributions and fractional synthesis, providing a conceptual basis for identifying such compartmentation ^34^. A more general approach, metabolic flux analysis (MFA), exploits the information contained in isotopomer distributions to resolve precursor contributions.

**Figure 1.**
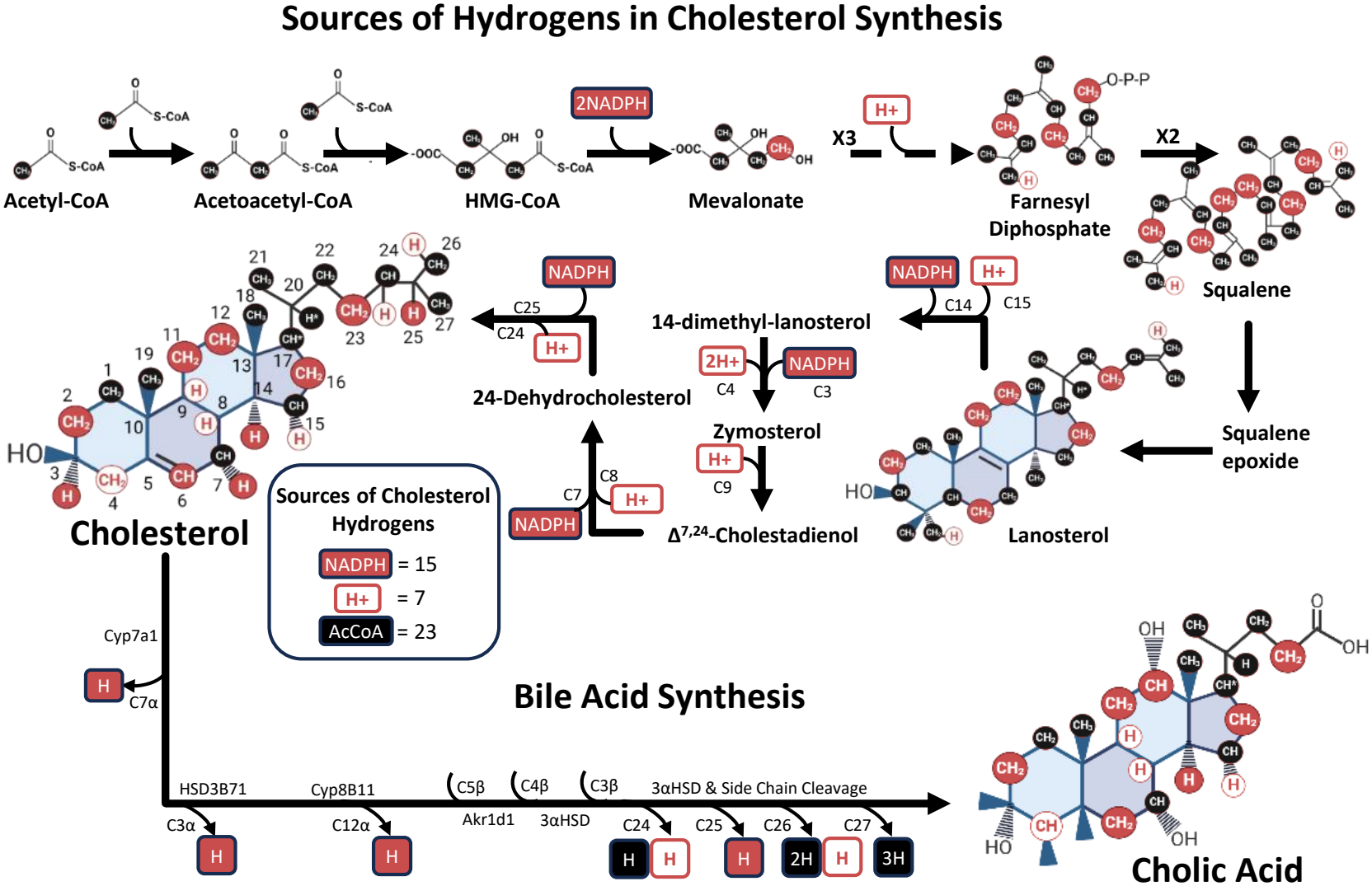
Sources of deuterium incorporation into cholesterol and cholic acid during ^2^H_2_O labeling. The abbreviated Bloch pathway illustrates how ^2^H is incorporated into cholesterol via NADP^2^H-mediated deuteride transfer, direct exchange with ^2^H_2_O, or ^2^H-labeled acetyl-CoA. Acetyl-CoA becomes labeled through upstream processes such as glycolysis, pyruvate–alanine exchange, and the citrate lyase reaction. The total number of labeling sites (N) can vary depending on metabolic conditions. Conversion of cholesterol to cholic acid removes 12 hydrogen atoms and introduces 3 new hydrogen atoms.

Using MFA, we examined how BA turnover and precursor–product relationships influence estimates of cholesterol channeling and how nutritional state, constitutive activation of cholesterol synthesis, BASeq treatment, and exercise alter cholesterol utilization for BA synthesis. This work establishes an approach for investigating the compartmentation and physiological regulation of cholesterol catabolism.

## Results and Discussion

### Fragment-specific analysis of ^2^H labeling in cholesterol

In mice fed a high-fat diet (HFD) and given ^2^H_2_O overnight, BASeq treatment increased 2H incorporation into hepatic BAs, as expected from its known stimulation of BA synthesis ^35,36^. However, conventional analysis assuming a single binomial labeling distribution yielded treatment-dependent values for the number of potential labeling sites (N) and paradoxically lower estimates of fractional BA synthesis in BASeq-treated mice (Supplemental Fig. 1). This could occur because BAs synthesized from preexisting cholesterol have a much lower effective N than those synthesized from newly synthesized cholesterol (Fig. 1). Because cholesterol hydrogens originating from different precursors may be labeled to different extents, we examined fragment-specific ^2^H incorporation into cholesterol to estimate the number of effective labeling sites that BAs inherit from newly synthesized cholesterol.

In contrast to BAs, ^2^H incorporation into newly synthesized cholesterol can be described by a single binomial distribution, with an effective *N* that depends on the labeling efficiencies of hydrogens derived from NADPH/H^+^ and acetyl-CoA ^31,32^ (Fig. 1). We analyzed two cholesterol ions containing different numbers and proportions of hydrogens derived from these sources to determine their respective contributions to the effective *N* of cholesterol. The pseudomolecular ion at m/z 369 was measured by high-resolution Orbitrap LC-MS and the m/z 247 fragment by high-resolution Orbitrap GC-MS ^37,38^, which resolve ^2^H from ^13^C isotopologues (Fig. 2A,B; Supplemental Fig. 2). Across a range of ^2^H_2_O doses, weighted molecular ^2^H enrichment was tightly correlated between the two ions but consistently higher in the m/z 369 ion, reflecting its greater number of hydrogen positions (Fig. 2C). Binomial analysis yielded effective N values of ∼30 and ∼20 for the m/z 369 and m/z 247 ions, respectively (Supplemental Table 2), with the former agreeing with previous measurements in rats ^33^. After normalization to their respective N values, both ions yielded nearly identical estimates of fractional cholesterol synthesis (Fig. 2D). Similar agreement was observed in HepG2 cells despite lower N values in vitro, consistent with previous reports ^31,32,39^ (Supplemental Fig. 3A,B; Supplemental Table 2). Thus, the two ions provide independent measurements of cholesterol synthesis while retaining different information about the hydrogen positions that acquire ^2^H.

**Figure 2.**
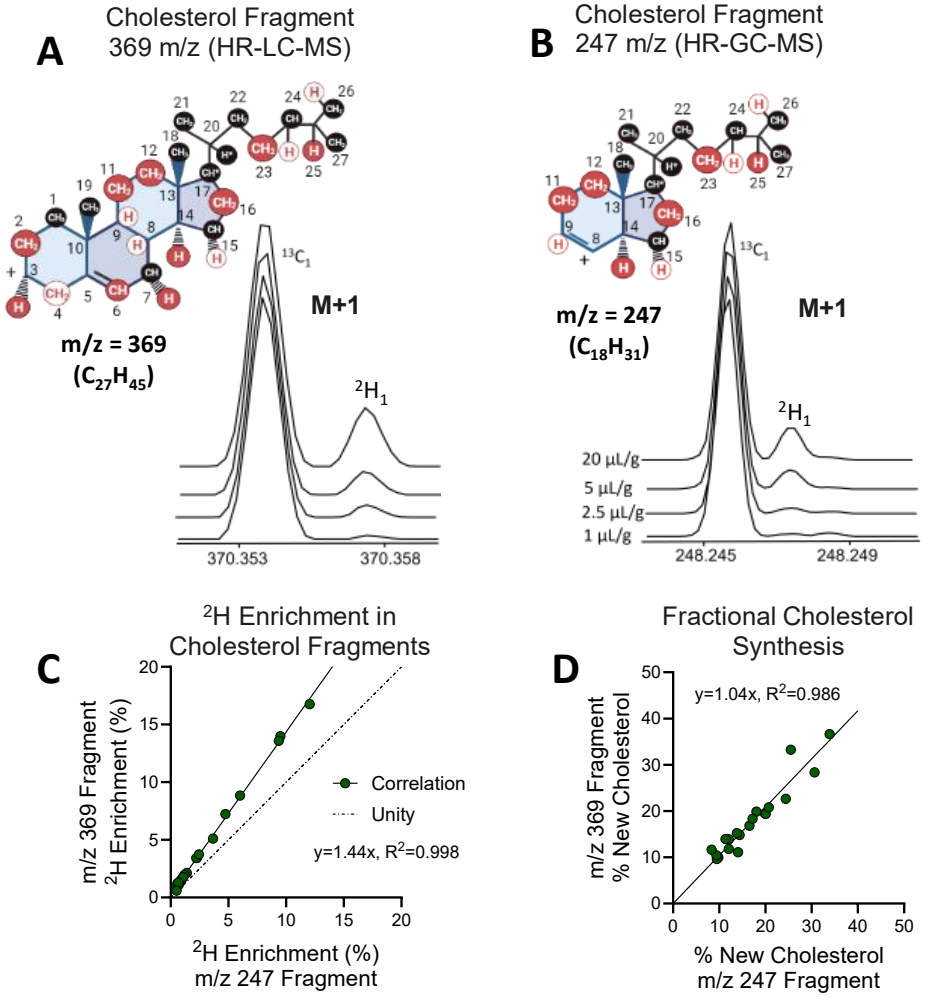
Determination of cholesterol synthesis from two fragments of hepatic cholesterol. Male C57BL/6J mice were administered 1-20 µL/g ^2^H_2_O/saline intraperitoneally, and liver was collected 24 h later. High-resolution mass spectra of the cholesterol ions at (A) m/z 369 detected by Orbitrap LC-MS and (B) m/z 247 detected by Orbitrap GC-MS. (C) Correlation of weighted molecular ^2^H enrichment and (D) correlation of fractional cholesterol synthesis determined from the m/z 369 and m/z 247 ions. Data are shown as mean ± SEM (n = 5 per chow-fed group; n = 8 per HFD ± BASeq group).

### Analysis of ^2^H labeling in cholesterol fragments resolves source-specific labeling efficiencies

Next, we used the labeling patterns of the two fragments to quantify the contributions of hydrogens derived from NADPH/H^+^ and acetyl-CoA. Cholesterol contains 45 carbon-bound hydrogens: 7 from water (H^+^), 15 from NADPH, and 23 from acetyl-CoA ^30^ (Fig. 1; Supplemental Table 2). N values below 45 presumably reflect incomplete ^2^H incorporation at these sites. Previous studies suggest rapid exchange of hydrogen between NADPH and water ^40–42^, whereas labeling of acetyl-CoA-derived hydrogens appears more dependent on metabolic conditions ^39,40,43^.

The m/z 369 ion contains 23 acetyl-CoA-derived and 22 NADPH/H^+^-derived hydrogens, whereas the m/z 247 fragment contains 17 and 14, respectively. In vivo, the m/z 369 and m/z 247 ions exhibited deficits of ∼15 and ∼11 labeling sites, respectively (Fig. 3B). Solving the simultaneous equations shown in Fig. 3A indicated essentially complete labeling of NADPH/H^+^-derived positions but only ∼33% labeling of acetyl-CoA-derived positions (Fig. 3C). In HepG2 cells, NADPH/H^+^ sites were also fully labeled, whereas acetyl-CoA-derived hydrogens showed negligible ^2^H incorporation. Thus, the ∼10-site difference in N between in vivo and in vitro cholesterol reflects differences in acetyl-CoA labeling (Fig. 3D), as previously proposed by Diraison and colleagues ^39^. These findings establish source-specific ^2^H-labeling efficiencies for cholesterol hydrogens derived from NADPH/H^+^ and acetyl-CoA.

**Figure 3.**
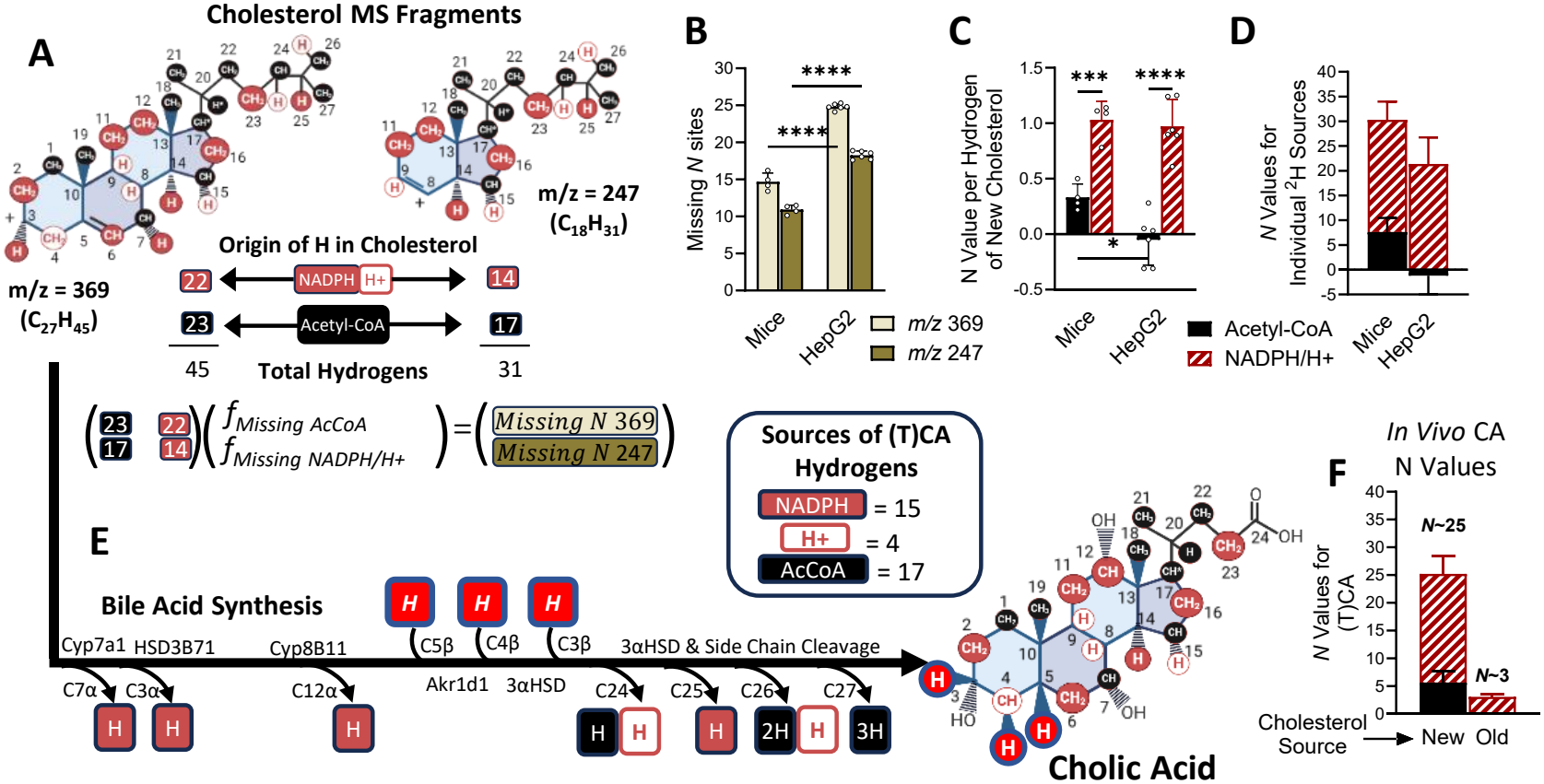
Distinct cholesterol fragments reveal the relative contributions of NADPH and acetyl-CoA to deuterium incorporation during cholesterol and cholic acid (CA) synthesis. (A) Cholesterol ions at m/z 369 and m/z 247 contain different numbers of potential hydrogen-labeling sites originating from NADPH/H^+^ and acetyl-CoA. A matrix equation calculates the fraction (f) of missing labeling sites derived from each source using the total number of hydrogens from these sources and the number of missing labeling sites in each ion. (B) Number of missing labeling sites in the two cholesterol ions under in vivo or in vitro conditions. (C) Fraction of NADPH/H^+^ and acetyl-CoA sites that can be labeled (1 − f_missing_). (D) Number of labeling sites in cholesterol originating from NADPH/H^+^ and acetyl-CoA. (E) Hydrogen transitions during conversion of cholesterol to CA. (F) In vivo N values for CA derived from newly synthesized cholesterol were obtained by multiplying the fractions in panel C by the number of NADPH/H^+^- and acetyl-CoA-derived hydrogens in CA (inset; Supplemental Table 2). For CA derived from preexisting cholesterol, N values were calculated from the three NADPH/H^+^ sites introduced during BA synthesis. Data are shown as mean ± SD (n = 4 mice and n = 6 cell-culture experiments). Significance was determined by two-way ANOVA with Holm-Šídák’s multiple-comparisons test.

### Cholesterol source-specific ^2^H labeling in bile acids

The labeling efficiencies determined for cholesterol hydrogens allow distinct N values to be estimated for BAs synthesized from newly synthesized or preexisting cholesterol. During conversion of cholesterol to cholic acid (CA), six hydrogens from NADPH/H^+^ and six from acetyl-CoA are lost, while three new hydrogens are added at carbons 3, 4, and 5 (Fig. 3E) ^7,16,44^. These hydrogen transitions yield 36 carbon-bound hydrogens in CA: 17 derived from acetyl-CoA and 19 from NADPH/H^+^. Because acetyl-CoA-derived hydrogens are only partially labeled in vivo, the net loss of nine hydrogens reduces the effective N value from ∼30 in cholesterol to ∼25 in CA (Fig. 3F). In contrast, CA synthesized from preexisting cholesterol has an N value of ∼3, reflecting only the hydrogens introduced during BA synthesis. These distinct N values, together with the proportions of each cholesterol source, determine the CA mass isotopomer distribution (MID). The same calculations were performed for deoxycholic acid (DCA), chenodeoxycholic acid (CDCA), and α/β-muricholic acids (MCAs) (Supplemental Fig. 4).

### BA MID modeling differentiates the contributions of new and preexisting cholesterol

We next tested whether the distinct labeling distributions of BAs synthesized from newly synthesized versus preexisting cholesterol could be used to quantify their respective contributions to BA synthesis. Because taurine conjugates constitute the vast majority of hepatic BAs in mice ^45^, we focused the analysis on taurocholic acid (TCA), taurodeoxycholic acid (TDCA), taurochenodeoxycholic acid (TCDCA), and tauro-α- and tauro-β-muricholic acids (TαMCA and TβMCA). To measure ^2^H labeling of the cholesterol-derived sterol moiety, precursor ions were monitored using the taurine-derived product ion fixed at m/z 124 (Fig. 4A; Supplemental Table 3). The CA MID obtained from TCA reflects contributions from (1) preexisting TCA, (2) newly synthesized TCA derived from preexisting cholesterol, and (3) newly synthesized TCA derived from newly synthesized cholesterol. Using the N values established in Fig. 3 and measured body-water enrichment, we simulated the expected MID from each source (Fig. 4B–D). Preexisting TCA appears only as M0; TCA synthesized from preexisting cholesterol contains primarily M0 and M1; and TCA synthesized from newly synthesized cholesterol contains greater proportions of higher mass isotopologues. The experimentally observed MID represents a weighted sum of these three distributions, which was resolved by least-squares regression (Fig. 4E).

**Figure 4.**
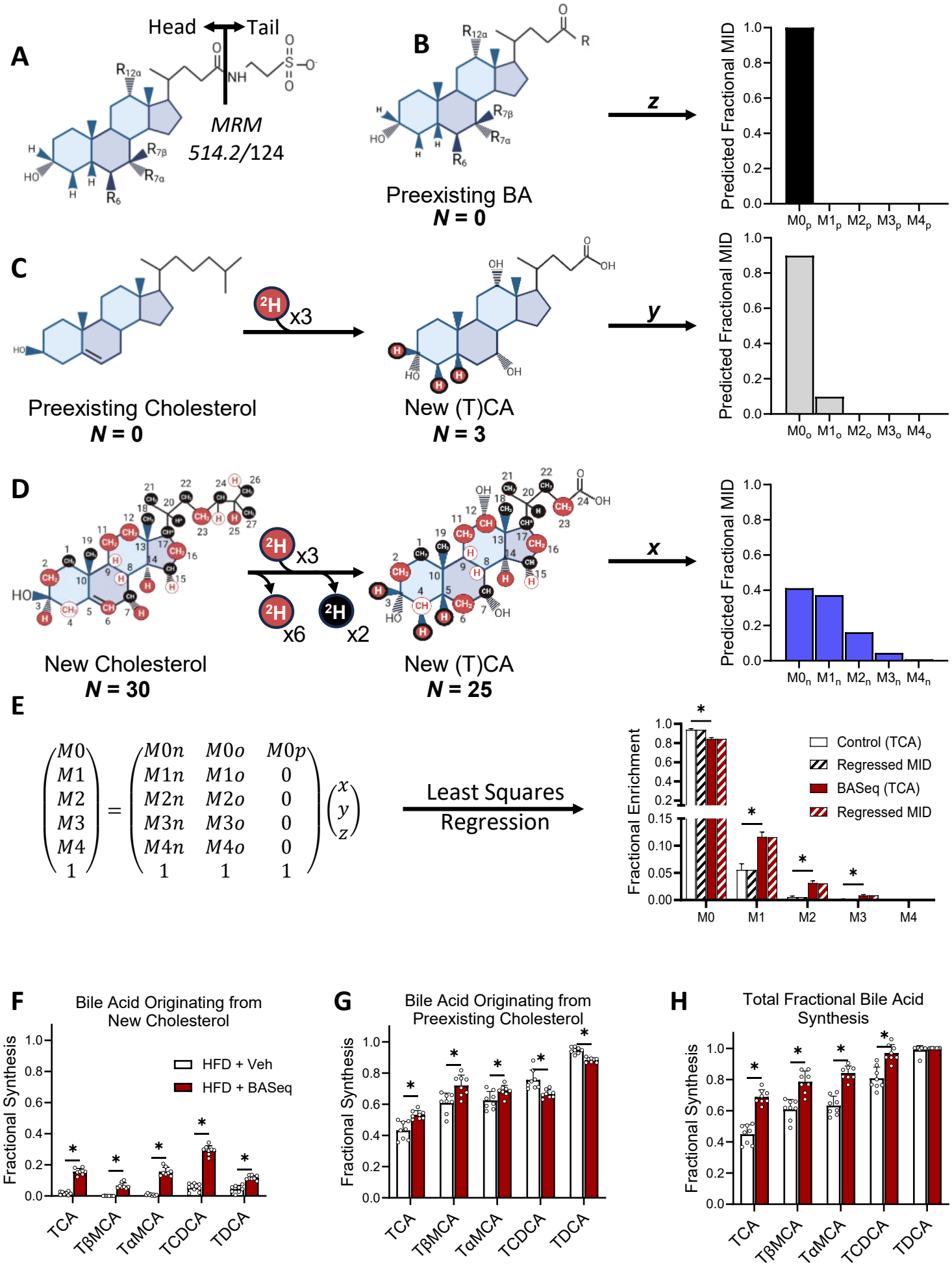
Analysis of BA synthesis from newly synthesized and preexisting cholesterol in mice treated with a bile acid sequestrant. (A) The taurine-derived product ion NH(CH2)2SO3− at m/z 124 was monitored in MRM mode. Theoretical mass isotopologue distributions (MIDs) of the CA moiety in TCA were simulated based on body-water ^2^H enrichment (4% shown) and the number of labeling sites (N) for CA that was (B) preexisting (N = 0), (C) synthesized from preexisting cholesterol (N = 3), or (D) synthesized from newly synthesized cholesterol (N = 25; see Fig. 3). (E) Matrix model of the observed BA MID as a weighted sum of the three source distributions. Fractional contributions were determined by linearly constrained least-squares regression (Equation 6). (F) Fractional BA synthesis from newly synthesized cholesterol, (G) from preexisting cholesterol, and (H) total fractional BA synthesis in HFD ± BASeq-treated mice. Data are shown as mean ± SD (n = 8 per group). Significance was determined by unpaired two-tailed t tests (p < 0.05).

We next applied the source-regression analysis to the BASeq experiment. BASeq markedly increased fractional BA synthesis from newly synthesized cholesterol (Fig. 4F), although most BA synthesis in both groups originated from preexisting cholesterol (Fig. 4G). Total fractional synthesis differed substantially among BA species, indicating different degrees of pool replacement during the 16-h labeling period. BASeq increased fractional synthesis of all BAs except TDCA, which was already nearly completely replaced in both vehicle- and BASeq-treated mice (Fig. 4H). Complete BA MIDs for these groups are provided in Supplemental Table 4, and body-water enrichment is shown in Supplemental Table 5.

### An independent unlabeled cholesterol source is channeled to bile acid synthesis

In addition to newly synthesized and preexisting hepatic cholesterol, Bloch and colleagues proposed that “bile acids, though formed in the liver, could arise from circulating cholesterol as the immediate precursor rather than from that stored in the liver” ^44^. This idea was later supported by studies demonstrating rapid conversion of circulating cholesterol to BAs using radiolabeled lipoproteins ^15^. Additional studies in rodents and humans using biliary diversion, radiotracers, and ^13^C-acetate infusions similarly identified preexisting cholesterol as a major source for BA synthesis ^17–19,21^. In humans, multicompartmental tracer modeling identified hepatic cholesterol precursor compartments supplying BA synthesis, with most cholesterol entering the BA precursor compartment derived from circulating lipoproteins rather than directly from newly synthesized hepatic cholesterol ^19^. However, the predominance of preexisting cholesterol in newly synthesized BAs could also reflect the slower fractional synthesis of cholesterol relative to BAs, making it difficult to establish the contribution of an independent cholesterol pool channeled to BA synthesis.

A more direct test of cholesterol channeling was made by comparing the isotopic composition of BAs with that of hepatic cholesterol. If BA synthesis draws from a homogeneous hepatic cholesterol pool without selective channeling, the ratio of newly synthesized to preexisting cholesterol supplying BA synthesis should reflect that of the hepatic cholesterol pool. In both vehicle- and BASeq-treated mice, however, the fraction of newly synthesized hepatic cholesterol exceeded its fractional contribution to TCA synthesis (Fig. 5A). All hepatic taurine-conjugated BAs examined, except TCDCA, were derived from less newly synthesized cholesterol than was present in the liver (Fig. 5B). To examine the influence of incomplete BA turnover, chow-fed mice received ^2^H_2_O for 6 days during a fasting-refeeding study, resulting in 91–99% replacement of BA pools. Nevertheless, newly synthesized cholesterol comprised 60% of the hepatic pool, while no more than 46% of BAs were synthesized from newly synthesized cholesterol (Fig. 5C), suggesting that an unlabeled cholesterol pool is channeled to BA synthesis without equilibrating with the hepatic pool.

**Figure 5.**
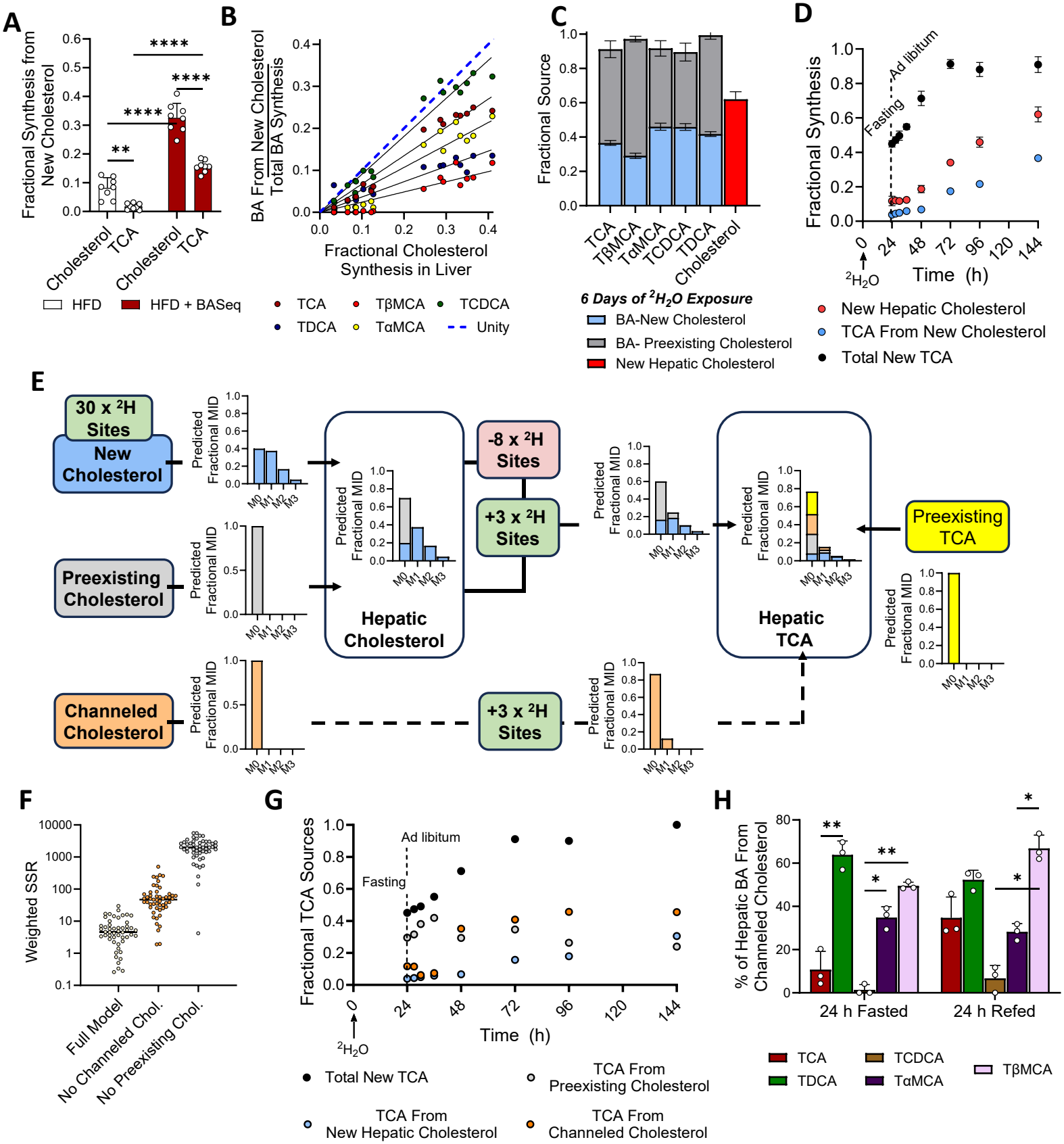
Channeling of an unlabeled cholesterol source to bile acid synthesis. (A) Fractional synthesis of hepatic cholesterol compared with the contribution of newly synthesized cholesterol to TCA synthesis after 16 h of ^2^H_2_O exposure in HFD ± BASeq-treated mice. (B) Relationship between fractional hepatic cholesterol synthesis and the fractional contribution of newly synthesized cholesterol to newly synthesized BAs. (C) Contributions of newly synthesized and preexisting cholesterol to hepatic BAs after 6 days of ^2^H_2_O exposure in chow-fed mice, shown together with fractional hepatic cholesterol synthesis (n = 3). (D) Time course of fractional cholesterol and TCA synthesis in fasted-refed mice over 6 days of ^2^H_2_O exposure, modeled as in Fig. 4 (n = 3 per time point). (E) Modified 2H-labeling model incorporating a distinct unlabeled cholesterol source channeled to BA synthesis. (F) Requirement for distinct unlabeled cholesterol sources in the INCA model. Weighted SSRs are shown for datasets analyzed with the full model or after independently constraining either channeled cholesterol or preexisting hepatic cholesterol to zero. (G) Contributions of newly synthesized hepatic, preexisting hepatic, and channeled cholesterol to the TCA pool during the 6-day experiment shown in panel D. (H) Contributions of channeled cholesterol to hepatic BA pools after 24 h of fasting and 24 h of refeeding. Data are shown as mean ± SD. Significance was determined by two-way ANOVA (A, H) or one-way ANOVA with multiple-comparisons test (G).

Analysis of the fasting-refeeding time course revealed that after a 24-h fast, newly synthesized hepatic cholesterol comprised approximately 11% of the cholesterol pool, yet 45% of the TCA pool was already new (Fig. 5D). Thus, BA synthesis continues even when cholesterol synthesis is suppressed by fasting. Most newly synthesized TCA was derived from preexisting cholesterol, and the contribution from newly synthesized cholesterol remained below its fractional abundance in liver throughout the 6-day labeling period. Complete TCA and cholesterol MIDs are provided in Supplemental Table 6, and body-water enrichment is shown in Supplemental Table 5.

To quantify cholesterol channeling into BA synthesis, we modified the model from Fig. 4 to include an unlabeled cholesterol source that bypasses the measured hepatic pool (Fig. 5E). The model was implemented using Isotopomer Network Compartmental Analysis (INCA) to fit the observed hepatic cholesterol and BA MIDs and resolve three cholesterol sources for BA synthesis: (1) newly synthesized hepatic cholesterol, (2) preexisting hepatic cholesterol, and (3) channeled cholesterol. Independently constraining either unlabeled cholesterol source to zero markedly increased the weighted sum of squared residuals (SSR), demonstrating that both sources were required to adequately reproduce the experimental labeling patterns (Fig. 5F). Source estimates were similar when using the m/z 247 cholesterol fragment, the m/z 369 ion, or both simultaneously, with little improvement in parameter resolution when both measurements were included (Supplemental Fig. 5B,C), again confirming conserved labeling information in these fragments.

Using this model, we reexamined the time-course data from Fig. 5D to assess how the three cholesterol sources contributed to TCA synthesis over 6 days of ^2^H_2_O labeling (Fig. 5G). As expected, contributions from newly synthesized hepatic cholesterol increased, while those from preexisting hepatic cholesterol declined reciprocally. In contrast, the contribution from channeled cholesterol plateaued early during refeeding, suggesting sustained utilization of a distinct cholesterol source.

### Cholesterol channeling varies with nutritional state and bile acid species

To test whether cholesterol channeling responds to nutritional state, we compared its contribution to BA synthesis in fasted and refed mice. Surprisingly, approximately 50–90% of hepatic BAs were replaced during a 24-h fast, rising to 70–100% after 24 h of refeeding (Supplemental Fig. 5D). The contribution of channeled cholesterol varied markedly among BA species, particularly during fasting. Approximately 10% of the hepatic TCA pool originated from channeled cholesterol, compared with 60% of its deoxy analog, TDCA. Likewise, TCDCA had almost no detectable channeling, whereas 35–50% of TαMCA and TβMCA originated from channeled cholesterol. Cholesterol channeling increased after 24 h of refeeding, particularly in TCA (Fig. 5H). This response is consistent with prior studies demonstrating that hepatic uptake of chylomicron remnant cholesterol is efficiently coupled to BA synthesis, suggesting that dietary cholesterol can be directly channeled to BAs ^46,47^.

The substantial contribution of channeled cholesterol during fasting suggests that channeling does not depend exclusively on postprandial cholesterol delivery. Indeed, HDL-derived cholesterol is efficiently utilized for BA synthesis ^20,48^, and the hepatic distribution of the HDL receptor SR-B1 is maintained during fasting and refeeding ^49^. However, it remains unclear why cholesterol-source contributions differ so markedly among biochemically related BAs. Hepatic zonation may spatially separate cholesterol synthesis and BA synthesis across hepatocyte populations ^50^, and earlier transhepatic tracer studies demonstrated marked gradients in acetate enrichment across the liver lobule ^51^. Bederman and colleagues further demonstrated that spatial gradients in acetyl-CoA enrichment influence the MIDs of hepatic lipids and sterols and estimates of their fractional synthesis ^52,53^. Thus, discordance between whole-liver cholesterol and BA labeling could reflect selective delivery of a distinct cholesterol pool to BA synthesis, spatial segregation of cholesterol synthesis and utilization, or both.

### Kinetic analysis reveals pathway-specific cholesterol channeling and bile acid turnover

Although differences in BA labeling and cholesterol-source contributions may reflect compartment-specific cholesterol utilization, they could also reflect differences in BA turnover. To distinguish these possibilities, we analyzed the fasting-refeeding time course using nonstationary MFA. The kinetic model incorporated three turnover pools: body water, hepatic cholesterol, and BA (Fig. 6A). Body-water enrichment constrained the time-dependent ^2^H precursor, hepatic cholesterol enrichment constrained cholesterol synthesis and turnover, and BA enrichment constrained BA turnover and the relative contributions from hepatic and channeled cholesterol. Modeling began 12 h after refeeding (36 h after ^2^H_2_O administration) and extended over the following 108 h.

**Figure 6.**
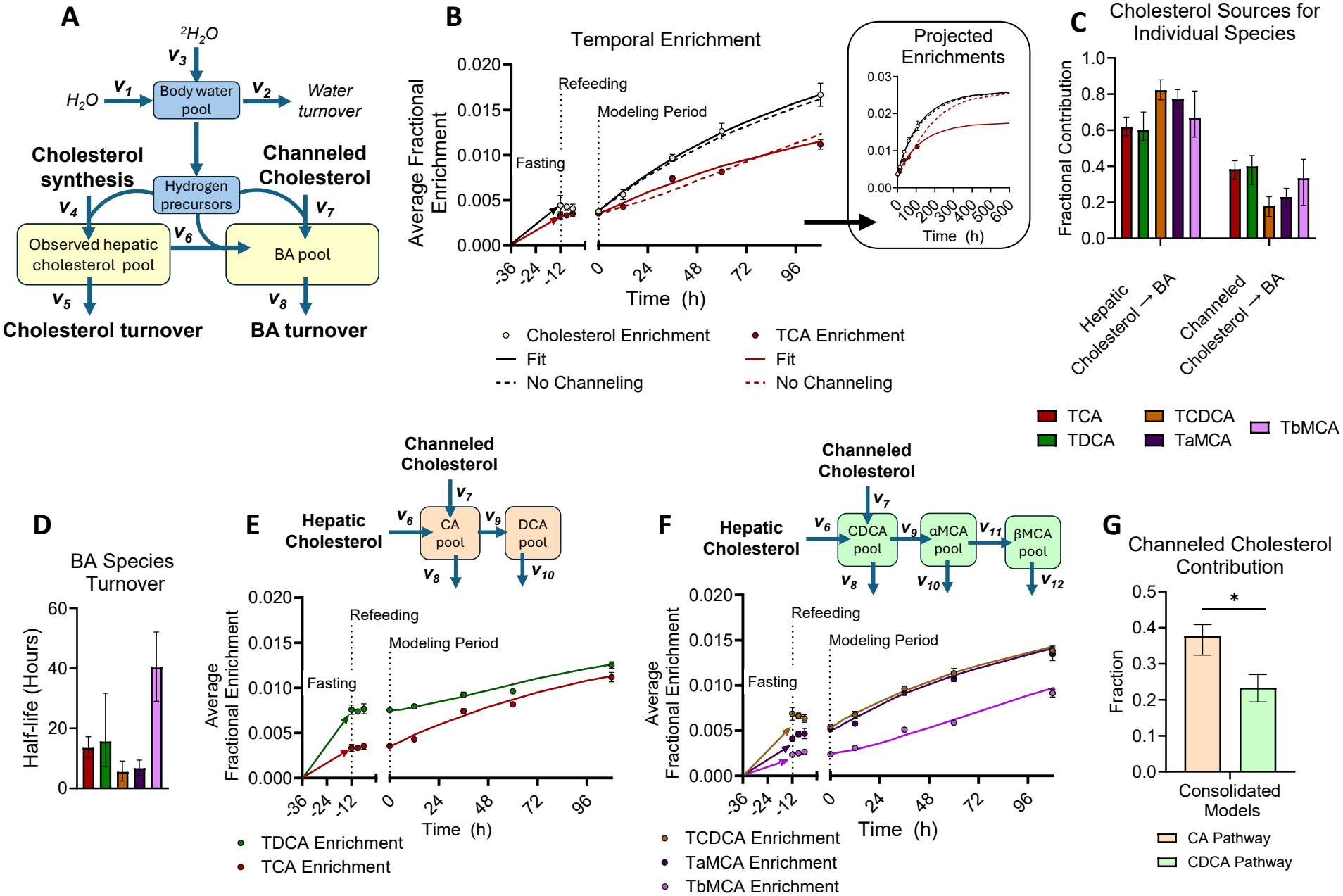
Time-resolved metabolic flux analysis of cholesterol channeling and bile acid turnover. Mice (n = 24) received ^2^H_2_O at the onset of a 24-h fast, followed by refeeding and serial tissue collection over the subsequent 120 h (see also Fig. 5D). The final 108 h (beginning 36 h after ^2^H_2_O administration) were modeled, with preceding measurements illustrating enrichment established during fasting and immediate refeeding. (A) Compartmental model incorporating body-water turnover, hepatic cholesterol synthesis and turnover, cholesterol channeling, and BA synthesis and turnover. Hydrogen transitions used in the model are described in Supplemental Fig. 4 and Supplemental Table 9. (B) Temporal enrichment of hepatic cholesterol and TCA, with model fits including (solid lines) or excluding (dashed lines) channeled cholesterol. The inset shows enrichment trajectories projected through 600 h. (C) Fractional contributions of the hepatic cholesterol pool and channeled cholesterol to synthesis of individual BA species, estimated using individual kinetic models. (D) Apparent turnover half-lives of individual BAs determined from the same models. (E) Consolidated precursor-product model of the CA-derived pathway, using TCA and TDCA labeling to resolve their shared cholesterol precursor. (F) Consolidated model of the CDCA-derived pathway, incorporating TCDCA, TαMCA, and TβMCA labeling. Both consolidated models retain the body-water and hepatic cholesterol turnover depicted in panel A. (G) Fractional contribution of channeled cholesterol to the CA- and CDCA-derived pathways estimated from the consolidated models. Symbols indicate measured enrichment (mean ± SEM, n = 2–3), and lines indicate model simulations. Average fractional enrichment represents ^2^H enrichment per modeled labeling site. Bars in C, D, and G indicate best-fit estimates with 95% profile-likelihood confidence intervals. Statistical significance was assessed only for panel G using a Bonferroni-adjusted confidence interval comparison (*p < 0.05).

Body-water enrichment declined toward a plateau maintained by ^2^H_2_O drinking water, which was reproduced by the model (Supplemental Fig. 6A). Cholesterol channeling was required to reproduce the temporal labeling of TCA, and excluding it produced poor agreement with experimental enrichment (Fig. 6B). Simulations extending the labeling period to 600 h predicted convergence of TCA and hepatic cholesterol enrichments without channeling, whereas an additional unlabeled cholesterol input maintained lower TCA enrichment (Fig. 6B, inset). Across all five BA species, including channeling markedly improved goodness of fit (Supplemental Fig. 6B). Parameter continuation demonstrated that the contributions of hepatic and channeled cholesterol to TCA turnover were independently resolved (Supplemental Fig. 6C).

Fractional turnover rates differed substantially among BA species (Supplemental Fig. 6D), with apparent half-lives ranging from approximately 6 to 40 h (Fig. 6D). Thus, differences in labeling at a fixed time point may reflect species-specific turnover as well as compartmentation. Nevertheless, the kinetic models revealed differences in cholesterol-source utilization (Fig. 6C). The channeled contribution was similar for TCA and TDCA but considerably lower for TCDCA, TαMCA, and TβMCA.

The faster turnover of TCDCA than TCA is consistent with earlier radiotracer studies in mice ^54^ and may be facilitated by the conversion of CDCA to muricholates through CYP2C70-dependent metabolism ^55^. Indeed, TCDCA and TαMCA exhibited the shortest apparent half-lives among the BAs examined. Interestingly, despite their sequential biochemical relationship, TβMCA turned over approximately sixfold more slowly than TαMCA. TβMCA was also considerably more abundant in liver (Supplemental Fig. 6E) and is a major contributor to ileal BA absorption in mice ^56^. These differences in muricholate turnover may have physiological implications, given the role of taurine-conjugated muricholates as FXR antagonists and their regulation by intestinal microbes^57^.

To test whether differences in cholesterol-source contributions among related BA species could be explained by precursor–product kinetics, we fitted TCA/TDCA and TCDCA/TαMCA/TβMCA to consolidated BA turnover models in which a common CA or CDCA pool served as the product of cholesterol and precursor for downstream BAs (Fig. 6E,F). Despite the markedly different cholesterol-source contributions estimated during fasting and early refeeding (Fig. 5H), the consolidated model reproduced the TCA and TDCA labeling trajectories using a common CA precursor (Fig. 6E). Similarly, a consolidated model of the CDCA-derived pathway reproduced the labeling kinetics of TCDCA, TαMCA, and TβMCA (Fig. 6F), despite marked differences in their apparent turnover half-lives.

Hence, differences in tracer incorporation among BA species within a biosynthetic pathway may reflect BA turnover and precursor–product kinetics rather than compartmentalized metabolism. Importantly, however, the contribution of channeled cholesterol was significantly greater in the CA-derived pathway than in the CDCA-derived pathway (Fig. 6G; Supplemental Fig. 6F), providing evidence for pathway-specific compartmentalization of cholesterol utilization. These findings are consistent with earlier radiotracer studies in rats that suggested distinct cholesterol precursor pools for CA and CDCA or muricholate synthesis ^16,18,58^. Hepatic zonation may contribute to this compartmentation. Indeed, CA accounted for a greater proportion of BA synthesis in isolated periportal hepatocytes than in perivenous hepatocytes, whereas the opposite was true for βMCA ^35^. Similarly, the lobular distribution of CYP8B1 expression is spatially distinct from that of CYP7A1 in mice ^22^.

### SREBP-2 activation increases bile acid synthesis partly through cholesterol channeling

Cholesterol and BA synthesis are functionally coordinated to maintain cholesterol homeostasis through transcriptionally distinct mechanisms. SREBP-2 activates cholesterol synthesis genes in response to low cellular cholesterol, whereas cholesterol-derived oxysterols induce BA synthesis genes via the nuclear receptor LXR in mice ^10^. To test whether activation of cholesterol synthesis promotes BA synthesis, we examined mice expressing a constitutively active form of SREBP-2 (TgSREBP-2) that preferentially activates cholesterol synthesis genes ^59,60^. TgSREBP-2 mice had ∼2-fold higher hepatic cholesterol concentrations (Fig. 7A). After 2 h of ^2^H_2_O exposure, TgSREBP-2 mice exhibited approximately 30-fold greater hepatic cholesterol ^2^H labeling and a 70-fold higher absolute cholesterol synthesis rate than WT mice (Fig. 7B,C). Despite elevated cholesterol synthesis, total BA content summed across liver, gallbladder, and intestine was unchanged (Fig. 7D).

**Figure 7.**
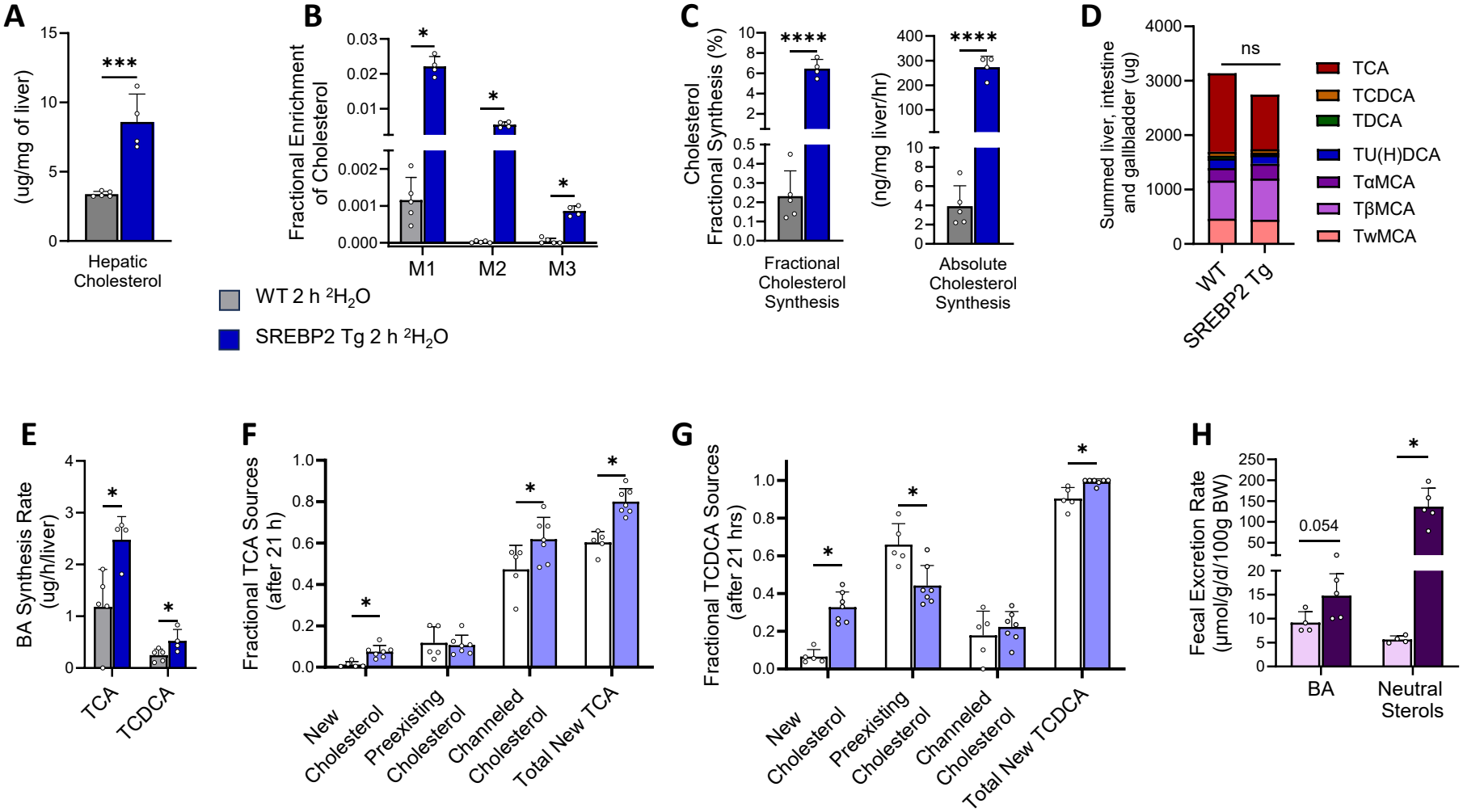
Constitutive SREBP-2 activation increases BA synthesis with species-dependent effects on cholesterol source utilization. (A) Hepatic cholesterol concentration. (B) Hepatic cholesterol ^2^H isotopologue enrichment and (C) fractional and absolute cholesterol synthesis after 2 h of ^2^H_2_O exposure. (D) Total BA content summed across liver, intestine, and gallbladder. (E) Hepatic TCA and TCDCA synthesis rates after 2 h of ^2^H_2_O exposure. Fractional contributions of newly synthesized hepatic cholesterol, preexisting hepatic cholesterol, and channeled cholesterol to the pools of (F) TCA and (G) TCDCA after 21 h of ^2^H_2_O exposure. (H) Fecal excretion rates of BAs and neutral sterols measured in an independent cohort of WT and TgSREBP-2 mice. Data are shown as mean ± SD. Significance was determined by unpaired two-tailed t tests. WT, wild type; TgSREBP-2, SREBP-2 transgenic.

To determine whether BA synthesis was altered, we examined synthesis of TCA and TCDCA. After 2 h of ^2^H_2_O exposure, TCA labeling was dominated by the M1 isotopologue in both WT and TgSREBP-2 mice, consistent with synthesis primarily from preexisting cholesterol (Supplemental Fig. 7A). In contrast, TCDCA was more highly enriched, particularly in TgSREBP-2 liver, consistent with its faster turnover (Fig. 6D; Supplemental Fig. 7B). Hepatic TCA and TCDCA contents were unchanged by SREBP-2 activation (Supplemental Fig. 7C), but after accounting for pool size and labeling time, synthesis rates of both BAs were elevated ∼2-fold in TgSREBP-2 livers (Fig. 7E).

We next extended ^2^H_2_O exposure to 21 h to distinguish the cholesterol sources used for BA synthesis. TgSREBP-2 mice exhibited increased ^2^H incorporation into both TCA and TCDCA (Supplemental Fig. 7E,F). SREBP-2 activation increased the contribution of newly synthesized hepatic cholesterol to TCA synthesis from 1% to 7%, but most of the increase in TCA synthesis was accounted for by cholesterol channeling (Fig. 7F). In contrast, increased TCDCA synthesis was supported primarily by the hepatic cholesterol pool (newly synthesized and preexisting cholesterol; Fig. 7G). These findings are consistent with the pathway-specific cholesterol utilization observed in the kinetic analysis (Fig. 6G) and earlier tracer studies demonstrating greater utilization of newly synthesized cholesterol for CDCA than CA synthesis in rats ^18^. Complete TCA, TCDCA, and cholesterol MIDs are provided in Supplemental Table 7, and body-water enrichment is shown in Supplemental Table 5.

Despite not directly regulating BA synthesis genes, SREBP-2 may increase cholesterol disposal through secondary mechanisms. First, SREBP-2 upregulates the LDL receptor (LDLR) ^59^, which promotes LDL and chylomicron remnant uptake and could facilitate cholesterol channeling. Second, SREBP-2 activation may promote production of an unidentified ligand for LXR ^61^, thereby stimulating CYP7A1-mediated BA synthesis and ABCG5/8-mediated cholesterol secretion into bile ^8,10^. In addition, cholesterol can be eliminated by transintestinal cholesterol excretion ^62^. Consistent with these alternative routes of cholesterol disposal, TgSREBP-2 mice had elevated gallbladder cholesterol (Supplemental Fig. 7D) and a 24-fold increase in fecal neutral sterol excretion (Fig. 7H). Thus, SREBP-2 activation stimulates cholesterol catabolism through BA synthesis, with distinct cholesterol-source utilization by TCA and TCDCA, but promotes cholesterol disposal to a much greater extent through neutral sterol excretion.

### Exercise and bile acid sequestration stimulate catabolism of different cholesterol pools

Exercise and BA sequestration both stimulate BA synthesis and reduce atherosclerosis despite increasing cholesterol synthesis ^25,26,63^. However, it is unknown whether these interventions engage the same cholesterol-clearance mechanisms. To test this, we examined voluntary wheel running (VWR) and BASeq treatment in mice during 4 weeks of a high-fat diet (HFD). Mice ran similar distances regardless of BASeq treatment (Supplemental Fig. 8A). As expected, VWR increased food intake, reduced body weight, and decreased the proportion of fat mass relative to lean mass (Supplemental Fig. 8B–E).

Both exercise and BASeq treatment increased cholesterol synthesis (Fig. 8A) and fractional TCA synthesis, but the increase in TCA synthesis was greater with BASeq and was not further augmented by simultaneous VWR (Fig. 8B). These findings were consistent with prior analyses of the VWR/vehicle data using a single-N model ^25^ and the sedentary/BASeq groups using the model in Fig. 4.

**Figure 8.**
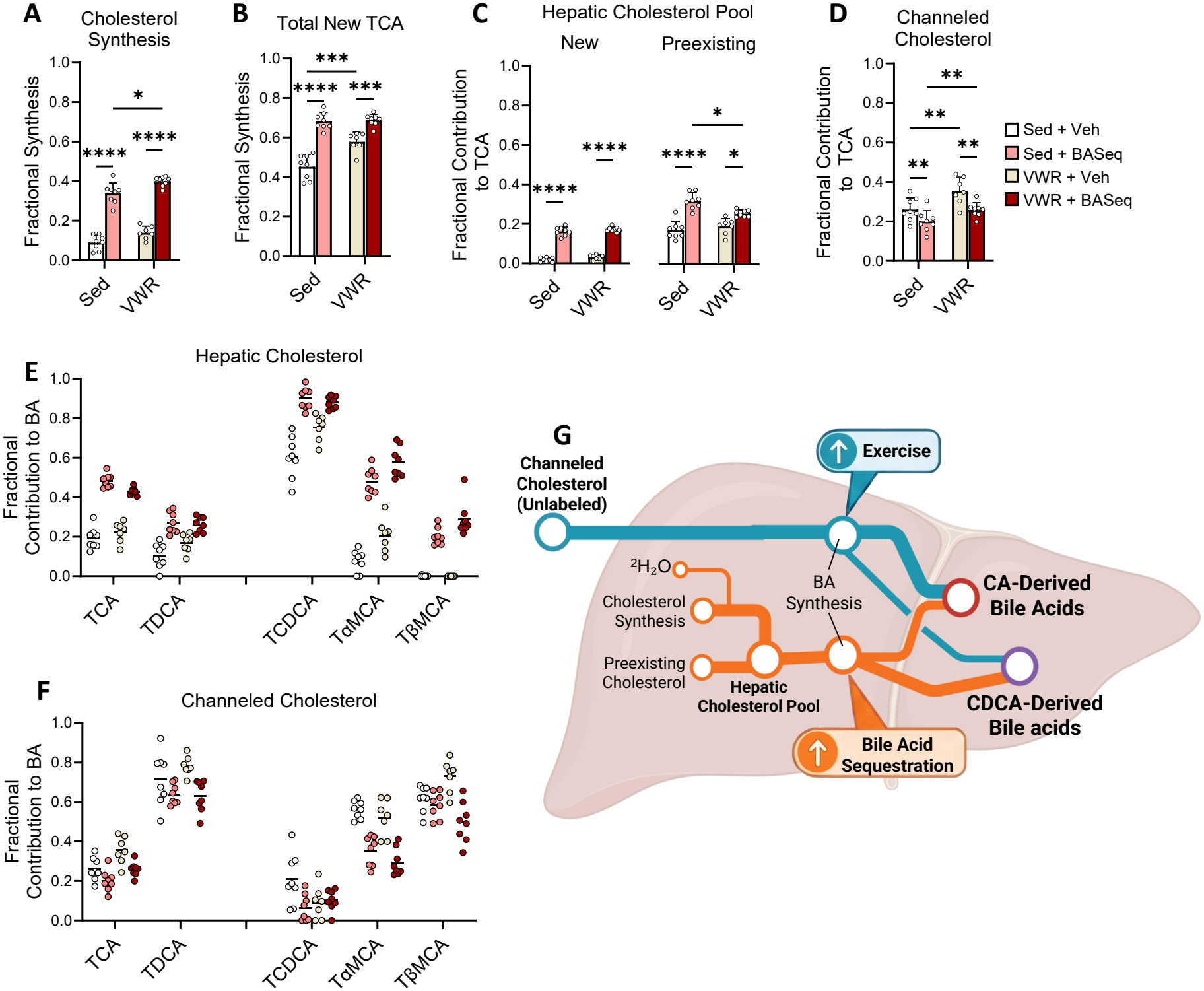
Exercise and bile acid sequestration activate BA synthesis by acting on different pools of cholesterol. Male mice were fed a high-fat diet (HFD) ± cholestyramine (BASeq) in cages with voluntary running wheels (VWR) or locked wheels (sedentary, SED). After one month, mice were administered ^2^H_2_O and allowed overnight access to food. Cholesterol, BA, and body-water labeling were analyzed using the model shown in Fig. 5E to determine: (A) fractional hepatic cholesterol synthesis; (B) total fractional TCA synthesis; (C) contributions of newly synthesized and preexisting hepatic cholesterol to the TCA pool; (D) contribution of channeled cholesterol to the TCA pool; and fractional contributions to TCA, TαMCA, TβMCA, TCDCA, and TDCA pools from (E) the hepatic cholesterol pool, defined as newly synthesized plus preexisting hepatic cholesterol, and (F) channeled cholesterol. (G) Proposed model of compartmentalized cholesterol utilization for BA synthesis and its differential regulation by exercise and BA sequestration. Bars show mean ± SD (n = 7-8 per group); symbols in E and F indicate individual mice with horizontal lines indicating means. Significance was determined by two-way ANOVA with Holm-Šídák’s multiple-comparisons test. No statistical comparisons were performed for panels E and F.

Surprisingly, the induction of TCA synthesis by BASeq and VWR relied on different cholesterol pools. VWR alone did not significantly alter utilization of hepatic cholesterol (newly synthesized or preexisting) for TCA synthesis (Fig. 8C) but increased cholesterol channeling (Fig. 8D). In contrast, BASeq increased utilization of the hepatic cholesterol pool while decreasing cholesterol channeling. When BASeq treatment was combined with VWR, cholesterol channeling increased at the expense of preexisting hepatic cholesterol without further increasing total TCA synthesis (Fig. 8B–D). Importantly, the balance between hepatic and channeled cholesterol sources varied markedly among BA species (Fig. 8E,F), consistent with differential access to cholesterol precursor pools (Supplemental Table 8). The corresponding BA and cholesterol MIDs and body-water enrichments are provided in Supplemental Tables 4 and 5.

It is unclear why exercise and BASeq both increase BA synthesis but engage distinct cholesterol sources. Inasmuch as BASeq treatment reduces intestinal cholesterol absorption, it may mitigate cholesterol channeling from postprandial lipoproteins to BAs ^64^. In contrast, exercise increases hepatic expression of LDLR and SR-B1 and promotes cholesterol transport from macrophages to the liver ^29^, which could contribute to increased cholesterol channeling. Nevertheless, exercise in combination with BASeq provides no added protection from atherosclerotic lesions in LDLR-deficient mice ^63^.

Hepatic zonation may also contribute to the distinct effects of these interventions. Cholesterol synthesis is normally enriched in periportal hepatocytes, whereas BA synthesis is predominantly pericentral ^35,50,65,66^, providing a spatial rationale for differential BA and cholesterol isotopic enrichments. BA sequestration increases the number of hepatocytes expressing HMG-CoA reductase ^23,65^ and also expands BA synthesis into the periportal region ^35,66^. The resulting increase in spatial overlap between hepatic cholesterol and BA synthesis could diminish the metabolic distinction between the measured hepatic cholesterol pool and channeled cholesterol. Our findings are consistent with this mechanism, although the present data cannot distinguish it from a reduction in selective cholesterol trafficking.

### Potential for noninvasive investigation of BA dynamics

Stable-isotope dilution studies have demonstrated that BA pool sizes, turnover and synthesis rates determined from circulating BA enrichment closely reproduce those obtained from bile in humans ^67,68^ and rats ^36^. In mice, estimates of fractional BA synthesis from newly synthesized and preexisting cholesterol derived independently from plasma TCA and TDCA MIDs closely reproduced those obtained from the corresponding liver species (Supplemental Fig. 9B; Supplemental Table 4). These findings support the use of circulating BA MIDs as noninvasive surrogates for hepatic BA labeling.

However, because circulating cholesterol labeling does not necessarily reflect hepatic cholesterol labeling, we examined whether cholesterol channeling could be determined without measuring hepatic cholesterol enrichment. When hepatic cholesterol enrichment was excluded from the kinetic model, the confidence interval for cholesterol channeling widened and its contribution could not be distinguished from zero. However, the projected enrichment trajectories (Fig. 6B) suggested that BA labeling becomes increasingly sensitive to cholesterol channeling at later time points. We therefore simulated extended sampling to test whether cholesterol channeling could be resolved without hepatic cholesterol measurements (Supplemental Fig. 9A). Inclusion of a single simulated TCA MID at 200 h was sufficient to distinguish cholesterol channeling, and later simulated measurements further improved precision.

Previous investigations of hepatic cholesterol precursor pools supplying BA synthesis in humans employed biliary drainage and multiple radiotracers ^19,69^. Moreover, BA kinetic studies in humans demonstrated increased CA synthesis in type 2 diabetes and preferential stimulation of CA synthesis by BA sequestration ^70^. Our findings suggest that kinetic modeling of plasma BA labeling and body-water enrichment alone may permit noninvasive investigation of how disease, lifestyle, and pharmacological interventions alter the cholesterol sources used for BA synthesis.

### Conclusions

The extent and pattern of deuterium labeling in BAs depend on whether they originate from cholesterol that acquired ^2^H during its synthesis or from preexisting unlabeled cholesterol. These labeling patterns allowed the isotopic composition of BAs to be compared directly with that of their cholesterol precursor pools. Importantly, the isotopic composition of BAs failed to match hepatic cholesterol indicating metabolically distinct precursor compartments.

MFA revealed heterogeneous sources of cholesterol across BA species in mice. A distinct unlabeled cholesterol source was channeled to BA synthesis without equilibrating with the measured hepatic pool. Nonstationary MFA confirmed the requirement for cholesterol channeling after accounting for cholesterol and BA turnover and revealed differential channeling to the CA- and CDCA-derived pathways. Cholesterol channeling was responsive to physiological and experimental interventions. Importantly, exercise increased TCA synthesis primarily by increasing the channeled contribution, whereas BA sequestration increased utilization of the hepatic cholesterol pool. Thus, interventions that stimulate cholesterol catabolism through BA synthesis do not necessarily promote the disposal of cholesterol from the same precursor pools (Fig. 8G).

The precise origin and mechanisms underlying this compartmentation remain unresolved. Selective lipoprotein delivery, intracellular cholesterol trafficking, and hepatic zonation could each contribute. Although the present measurements cannot distinguish among them, the modeling approach can incorporate additional compartment-specific data to test their contributions. Nevertheless, the cholesterol-lowering and antiatherogenic effects of interventions that stimulate BA synthesis may depend not only on the net amount of cholesterol disposal but also on the cholesterol pools that are catabolized. The potential to quantify cholesterol channeling noninvasively in humans provides an opportunity to test this possibility and determine how compartmentalized cholesterol utilization is altered in metabolic disease.

## Materials and Methods

Deuterated BA and cholesterol standards were purchased from Avanti Polar Lipids (Birmingham, AL). ^2^H_2_O (99% enriched) was obtained from Cambridge Isotope Laboratories (Andover, MA). All other solvents and chemicals were obtained from Sigma-Aldrich.

### Cholesterol synthesis using various ^2^H_2_O doses in mice (Fig. 2)

Twenty male C57BL/6J mice (16–18 weeks old) from the UTSW Mouse Breeding Core were studied at UT Southwestern under standard room-temperature conditions (22°C; 50–70% humidity; 12-h light/dark cycle). Animal protocols were approved by the UT Southwestern Institutional Animal Care and Use Committee (APN 2018-102548). After a 16-h fast, mice were refed standard chow (Teklad Diet 2016; Harlan Laboratories) ad libitum for 2 h before receiving intraperitoneal injections of 20, 5, 2.5, or 1 µL/g body weight of ^2^H_2_O with 0.9% NaCl (n = 5 per group). Mice were subsequently provided drinking water containing 3, 0.75, 0.375, or 0.15% ^2^H_2_O, respectively, corresponding to the expected body-water enrichment estimated from previous studies ^43^. After 24 h, mice were anesthetized with isoflurane, the liver was excised and flash frozen in liquid nitrogen, and a final plasma sample was collected. These mice were previously studied for lipogenesis ^37^.

### Extended ^2^H_2_O labeling during fasting and refeeding (Figs. 5 and 6)

A separate cohort of 24 male C57BL/6J mice was maintained under the same housing conditions described above for the UTSW studies. Mice received an intraperitoneal injection of 20 µL/g body weight of ^2^H_2_O with 0.9% NaCl and were subsequently provided drinking water containing 4% ^2^H_2_O. Mice were fasted for 24 h, after which three mice were euthanized. The remaining mice were refed standard chow ad libitum, and groups of three mice were euthanized at 3, 6, 12, 24, 48, 72, and 120 h after refeeding. Plasma and liver were collected at each time point for measurement of body-water, hepatic cholesterol, and BA ^2^H enrichment.

### BA and cholesterol synthesis during exercise and BA sequestration (Figs. 4, 5, and 8)

Male C57BL/6J mice (10–12 weeks old; The Jackson Laboratory) were studied at the University of Kansas Medical Center and singly housed near thermoneutrality (∼30°C; 12-h reverse light/dark cycle) with ad libitum access to food and water. Animal experiments conducted at the University of Kansas Medical Center were approved by its Institutional Animal Care and Use Committee (APN 2021-2614). Half of the mice (n = 16) were given access to voluntary running wheels (VWR), while the other half were housed with the wheels locked in a sedentary condition (SED). Within each activity condition, mice were fed HFD or HFD containing 2% cholestyramine (BASeq; D07111301: 45% kcal fat, 17% kcal sucrose, 4.63 kcal/g, and 17.6 g cholestyramine resin; Research Diets) (n = 8/group). Mice were maintained under these conditions for 4–5 weeks before administration of 20 µL/g body weight of ^2^H_2_O and were provided 4% ^2^H_2_O drinking water for the remainder of the study. Mice were euthanized after a 16-h overnight labeling period with ad libitum access to food, and tissue and plasma were collected for analysis.

### BA and cholesterol synthesis in SREBP-2 transgenic mice (Fig. 7)

SREBP-2 transgenic (TgSREBP-2) mice overexpress a truncated, constitutively active form of SREBP-2 under control of the PEPCK promoter ^59^. TgSREBP-2 and littermate control mice were housed at UT Southwestern under standard room-temperature conditions (∼22°C) and fed a low-carbohydrate diet (Research Diets D17101704) for 7 days to induce maximal expression of the PEPCK promoter-driven SREBP-2 transgene. Mice were administered 20 µL/g body weight of ^2^H_2_O/saline, followed by access to drinking water containing 4% ^2^H_2_O. In the long-duration protocol, ^2^H_2_O was administered at 1:30 pm, food was removed at 6:30 am the following morning, and tissues were collected 4 h later (∼21 h after ^2^H_2_O administration). In the short-duration protocol, food was removed at 6:30 am, ^2^H_2_O was administered 2 h later, and tissues were collected 2 h after injection.

### In vitro cholesterol synthesis

HepG2 cells were maintained at 37°C in low-glucose (5.5 mM) Dulbecco’s modified Eagle’s medium containing 5% fetal calf serum and 1% penicillin-streptomycin. After reaching ∼60% confluence (∼8 × 10^5^ cells/plate), the medium was replaced with incubation medium containing 0, 0.02, 0.05, 0.1, 0.15, 0.2, 0.5, 1, 2, 3, or 5% ^2^H_2_O. Cells were incubated for 24 h, washed twice with phosphate-buffered saline (PBS), scraped in 1 mL PBS, transferred to 10-mL glass tubes, and stored at −80°C.

### Extraction of cholesterol from mouse liver, plasma, and cells

Approximately 20 mg of liver tissue was homogenized with 1 mL of methanol (MeOH)/dichloromethane (DCM; 1:1, v/v) in 2.0-mL pre-filled Bead Ruptor tubes (2.8-mm ceramic beads; Omni International, Kennesaw, GA, USA). Tubes were washed twice with 1 mL MeOH/DCM, and the combined solutions were vortexed and centrifuged for 5 min at 1635 × g. Plasma was extracted using the same procedure. Fifty microliters of 50 µg/mL d7-cholesterol was added to an aliquot of supernatant corresponding to 2 mg of liver tissue or plasma, and the sample was dried under N2. Dried extracts were saponified with 1 mL of 0.5 M KOH in MeOH at 80°C for 1 h. Lipids were extracted with 2 mL of DCM/water (1:1, v/v). The lower layer was collected and divided between two vials before solvent evaporation. One sample was dissolved in 1 mL MeOH for cholesterol ^2^H enrichment analysis by HR-Orbitrap-LC-MS. The other was derivatized to cholesterol acetate with 100 µL acetyl chloride at 75°C for 1 h, evaporated to dryness under N2 at 40°C, and reconstituted in 100 µL iso-octane for HR-Orbitrap-GC-MS analysis.

Cells were pelleted in 16 × 100-mm screw-top, PTFE-lined glass tubes at 1635 × g for 5 min. The supernatant was discarded, and 3 mL MeOH was added before sonication for 5 min. The remainder of the sample preparation was identical to that described above.

### Cholesterol ^2^H enrichment by HR-Orbitrap-GC-MS

Cholesterol ^2^H isotopologues (M0–M4) were measured using a Q Exactive GC-Orbitrap mass spectrometer (Thermo Scientific). One µL of sample was injected onto an HP-5ms capillary column (60 m × 0.32 mm i.d., 0.25 µm film thickness) in split mode. The helium flow rate was 1 mL/min for 14 min, followed by 0.4 mL/min for 5 min and then 1 mL/min for the remainder of the method. The injector and transfer line temperatures were set at 250°C and 290°C, respectively. The column temperature was held at 200°C for 1 min and increased by 20°C/min to 320°C. Samples were analyzed at 70 eV in electron ionization mode by targeted selected-ion monitoring (t-SIM) at a mass resolution of 240,000 (FWHM, m/z 200). The mass spectrometer was tuned and calibrated using perfluorotributylamine (FC-43) to achieve a mass accuracy of <0.5 ppm. The quadrupole was set to pass ions between m/z 246.24 and 252.24. The Orbitrap automatic gain control (AGC) target was set to 2 × 10^4^ with a maximum injection time of 54 ms. Cholesterol concentrations were calculated from the peak area ratio of cholesterol (m/z 247.242) to the internal standard d7-cholesterol (m/z 254.286) by scanning m/z 240–260.

### Cholesterol ^2^H enrichment by HR-Orbitrap-LC-MS

Samples were resolved with an LC-30 Nexera HPLC (Shimadzu) equipped with an Agilent Poroshell 120 EC-C18 column (150 × 2.1 mm, 2.7 µm; Santa Clara, CA) at a flow rate of 0.4 mL/min. Solvent A was water/MeOH (5:95, v/v) with 5 mM ammonium acetate, and solvent B was MeOH with 5 mM ammonium acetate. The gradient increased from 30% to 100% B over 12 min, followed by washing at 100% B for 6 min and equilibration for 5 min.

Mass spectrometric analysis was performed using an Orbitrap Fusion Lumos Tribrid mass spectrometer (Thermo Scientific) equipped with an interchangeable electrospray ionization source and APCI probe. The APCI source was operated in positive-ion mode with a spray current of 20 µA. The vaporizer and ion-transfer tube temperatures were set at 325°C. Sheath, auxiliary, and sweep gas pressures were set at 40, 10, and 5 arbitrary units, respectively. Samples were analyzed by targeting the pseudomolecular ion at m/z 369 at a mass resolution of 500,000 (FWHM, m/z 200). The quadrupole was set to pass ions between m/z 368.3 and 374.3. The Orbitrap AGC target was set to 2 × 10^4^ with a maximum injection time of 1014 ms. Detailed instrumental parameters are available at lipidomicstandards.org.

### Sample preparation for BA quantitation and ^2^H enrichment

Hepatic BA quantitation was based on a previously reported method ^71^. Frozen tissue samples (∼30 mg) were placed in 2-mL pre-filled Bead Ruptor tubes (2.8-mm ceramic beads; Omni International, Kennesaw, GA, USA). For BA concentration measurements, 20 µL of d4-labeled internal standard solution (IS) and 500 µL ice-cold MeOH/H_2_O (85:15, v/v) were added. The IS was omitted for BA enrichment measurements. Samples were homogenized and centrifuged at 3000 × g for 10 min at 4°C. The supernatant was transferred to a new tube, dried under N_2_ at 40°C, and reconstituted in 150 µL MeOH/H_2_O (50:50, v/v) containing 0.1% formic acid before MS analysis. Plasma BAs were extracted using the same procedure.

For gallbladder, the entire tissue was homogenized in a 2-mL pre-filled Bead Ruptor tube containing 1.5 mL cold MeOH/H_2_O (85:15, v/v). Tubes were washed with an additional 1.5 mL MeOH/H_2_O, and the combined solutions were centrifuged. A 20-µL aliquot of supernatant was mixed with 20 µL IS, dried, and reconstituted for MS analysis. For small intestine, the entire frozen sample was weighed and ground into a fine powder. Approximately 20 mg was homogenized with 0.5 mL MeOH/H_2_O for 1 min in a 2-mL pre-filled Bead Ruptor tube. Tubes were washed twice with 0.5 mL MeOH/H_2_O, and the combined solutions were centrifuged. The supernatant was transferred to 8.5 mL MeOH/H_2_O. A 20-µL aliquot was mixed with 20 µL IS for MS quantitation.

### BA quantitation and ^2^H enrichment by LC-MS/MS

BAs were separated using a BEH C18 column (2.1 × 150 mm, 1.7 µm; Waters Inc., Milford, MA) at a flow rate of 0.35 mL/min. Mobile phase A was acetonitrile/H_2_O (25:75, v/v) with 0.1% formic acid, and mobile phase B was acetonitrile with 0.1% formic acid. The gradient increased from 0% to 10% B over 12 min and from 10% to 30% B over the next 8 min. The column was washed with 100% B for 4 min and equilibrated with 0% B for 4 min between injections. BAs were detected using a 5500+ QTRAP mass spectrometer (AB Sciex) operated in negative multiple reaction monitoring (MRM) mode. Ion-source parameters were: curtain gas, 35 psi; ion-spray voltage, −4500 V; source temperature, 350°C; nebulizing gas, 30 psi; and drying gas, 40 psi. A 20-ms dwell time was used for each transition. For BA quantitation and preliminary enrichment measurements (Supplemental Fig. 1), the taurine-derived SO3− product ion at m/z 80 was monitored (Supplemental Table 1).

For source-resolved analysis of ^2^H-labeled taurine-conjugated BAs, the same chromatographic conditions were used, but the product ion was fixed at m/z 124 (NH(CH_2_)2SO^3^−). The declustering potential was −140 V, collision energy −120 V, entrance potential −10 V, and cell exit potential −8 V. MRM transitions are summarized in Supplemental Table 3. Fixing the mass of the taurine-derived product ion excluded taurine-derived ^2^H from measurements of sterol-moiety enrichment.

### Natural-abundance correction

All cholesterol and BA MIDs used for fractional synthesis and metabolic flux analyses were corrected for natural isotope abundance using experimentally measured unenriched samples and the matrix-based correction described by Fernandez et al. ^72^.

### Body-water enrichment measurement

A 5-µL aliquot of plasma, 2 µL of 10 M sodium hydroxide, and 5 µL of acetone were combined in a GC autosampler vial as previously described ^25,37^. Samples were incubated overnight at room temperature before analysis. Calibration standards of known ^2^H mole-fraction excess were prepared by mixing weighed amounts of naturally abundant water and 99.9% ^2^H_2_O. Acetone enrichment was measured by GC-Orbitrap-HRMS in negative chemical ionization mode as previously described ^73^.

### Calculations of fractional synthesis

Fractional cholesterol synthesis was calculated as follows:

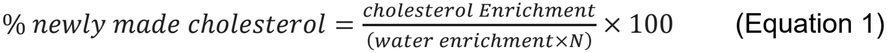

Cholesterol enrichment was calculated as the weighted sum of the fractional abundances of its ^2^H isotopologues:

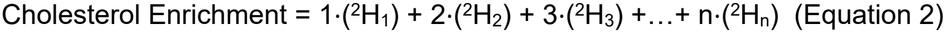

The number of potential 2H-labeling sites (N) was determined from the binomial distribution of cholesterol isotopologues as previously described ^31–33,39^:

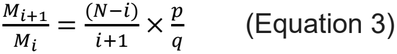

where Mi+1/Mi is the ratio of consecutive isotopologues, and p and q are the respective fractions of deuterium and hydrogen in body water or culture medium (p + q = 1). For determination of N, ratios of labeled isotopologues were used to avoid contributions from preexisting unlabeled cholesterol to M0. Calculations were performed using data from mice administered 20 µL/g body weight of ^2^H_2_O and HepG2 cells incubated in medium containing 2%, 3%, or 5% ^2^H_2_O (Fig. 3; Supplemental Fig. 3). The resulting N values for cholesterol ions at m/z 369 and m/z 247 are provided in Supplemental Table 2.

### Determination of NADPH/H^+^ and acetyl-CoA-specific N values

As summarized in Fig. 3 and Supplemental Table 2, the cholesterol ion at m/z 369 contains 23 hydrogens derived from acetyl-CoA and 22 derived from NADPH or H^+^ (NADPH/H^+^), whereas the m/z 247 fragment contains 17 and 14, respectively. The N value of each ion was determined according to Equation 3, and the number of missing labeling sites was calculated as Missing N369 = 45 − N369 and Missing N247 = 31 − N247. The fractions of missing labeling sites originating from acetyl-CoA and NADPH/H^+^ were determined by solving the simultaneous equations:

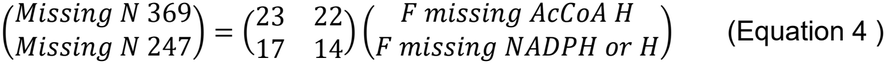

The effective N value of a sterol derived from cholesterol can subsequently be calculated as:

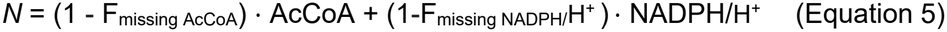

where AcCoA and NADPH/H^+^ denote the numbers of hydrogen positions in the sterol derived from the respective sources.

### Calculated MIDs of BAs produced from newly synthesized or preexisting cholesterol

Theoretical MIDs resulting from ^2^H labeling were calculated using the binomial relationship described in Equation 3 and the source-specific N values determined from the hydrogen transitions during BA synthesis (Fig. 3E,F; Supplemental Fig. 4). These N values and measured body-water enrichment were used to calculate the expected MIDs of BAs synthesized from newly synthesized or preexisting cholesterol. Preexisting BAs were assigned an MID containing only M0.

### Fractional BA synthesis from newly synthesized and preexisting cholesterol

The fraction of each BA species derived from newly synthesized cholesterol, preexisting cholesterol, or preexisting BA was determined as:

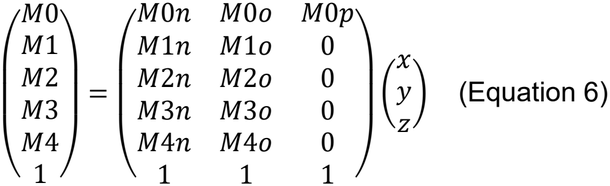

where M0–M4 represent the BA MID used for regression, M0n–M4n represent the theoretical MID of BA derived from newly synthesized cholesterol, and M0o–M4o represent the theoretical MID of BA derived from preexisting cholesterol. The measured BA MIDs extended through M3, with M4 assigned a value of zero when not detected. M4o was also set to zero. Following correction for natural isotope abundance, preexisting BA was represented by M0p = 1 and M1p–M4p = 0.

The fractions of BA derived from newly synthesized cholesterol (x), preexisting cholesterol (y), and preexisting BA (z) were determined by linearly constrained least-squares regression using the lsqlin function in MATLAB. The first five rows of Equation 6 were fitted by least-squares regression, with each fraction bounded between 0 and 1 and the final row enforced as an equality constraint (x + y + z = 1).

### Determination of cholesterol channeling to BA synthesis

The model depicted in Fig. 5E was implemented in INCA 2.5 (Vanderbilt University) ^74,75^. Reaction equations, hydrogen atom mappings, and model constraints are provided in Supplemental Table 9. Input measurements included the MID of the hepatic cholesterol fragment at m/z 247, the MID of the analyzed BA species, and body-water ^2^H enrichment. Newly synthesized cholesterol was modeled with 30 effective 2H-labeling sites (N = 30). During conversion to BAs, species-specific N values were assigned according to the hydrogen transitions described above and in Supplemental Fig. 4. BAs derived from newly synthesized cholesterol were modeled with N = 25 for TCA, TαMCA, and TβMCA and N = 26 for TCDCA and TDCA. BAs derived from preexisting cholesterol were modeled with N = 3, except TDCA. For TDCA, microbial 7α-dehydroxylation of CA was modeled as loss of the 6β hydrogen followed by hydrogen addition at C6 and C7, yielding five labeling sites in the DCA moiety derived from preexisting cholesterol ^76^ (Supplemental Fig. 4). Channeled cholesterol was modeled as an unlabeled cholesterol source that contributed directly to BA synthesis without equilibrating with the measured hepatic cholesterol pool.

### Analytical precision and model parameter estimation

Analytical precision was estimated separately for each measured isotopologue using technical replicates. For each sample, the root-mean-square deviation (RMSD) of replicate measurements from their within-sample mean was calculated, and sample-specific RMSDs were averaged across all samples to estimate isotopologue-specific analytical variability. The hepatic cholesterol m/z 247 fragment was measured in triplicate in 80 liver samples, body-water enrichment in duplicate in 80 plasma samples, and TCA by LC-MS/MS in triplicate in 40 liver samples. Because very small replicate-derived errors for some low-abundance isotopologues could give small absolute residuals disproportionate weight, practical lower limits were applied when specifying the final errors. Errors supplied to INCA for the stationary models were 0.001 for body-water measurements; 0.002, 0.002, 0.0007, and 0.0005 for BA M_0_–M_3_, respectively; and 0.001 for each isotopologue (M_0_–M_4_) of the cholesterol m/z 247 fragment.

Complete MIDs of unenriched liver BAs and cholesterol are provided in Supplemental Table 10. Natural-abundance MIDs of unenriched TCA and TDCA were reproducible across independent experiments with differing endogenous BA abundances and closely matched their theoretical distributions (Supplemental Table 11). Cholesterol isotopologues were acquired by targeted-SIM under fixed acquisition conditions. It was assumed that observed enrichments were independent of concentration effects between samples.

Model parameters were estimated by minimizing the error-weighted sum of squared residuals (SSR) using the Levenberg-Marquardt optimization algorithm implemented in INCA. Each dataset was subjected to 100 multistart optimizations using randomized initial parameter values. Starting values were allowed to vary by up to five orders of magnitude in either direction from their initial values, and the relative convergence tolerance was 0.001. Following the randomized restarts, a final optimization beginning from the solution with the lowest SSR was performed.

Goodness-of-fit was assessed by comparing the minimized weighted SSR with the expected chi-square range based on model degrees of freedom (Supplemental Figs. 5 and 6). Robustness to cholesterol measurement was assessed by fitting the m/z 247 ion, the m/z 369 ion, or both simultaneously (Supplemental Fig. 5B). Parameter uncertainty was assessed by continuation analysis, with 95% confidence limits defined by the corresponding increase in SSR.

### Time-resolved metabolic flux analysis of BA synthesis and turnover

Time-dependent MIDs obtained during the fasting-refeeding study were fitted using nonstationary metabolic flux analysis in INCA 2.5. The model incorporated turnover of body water, hepatic cholesterol, and individual BA pools, with hydrogen transitions assigned as described above (Fig. 6A; Supplemental Fig. 4). Complete reaction equations and hydrogen atom transitions are provided in Supplemental Table 9. Modeling was initiated 12 h after refeeding (36 h after ^2^H_2_O administration) and extended over the following 108 h.

Drinking-water enrichment was set to 4%, and initial body-water enrichment was set to the first measured value. Initial cholesterol and BA MIDs were reconstructed from mixtures of unlabeled and binomially labeled populations, incorporating populations with different N values where necessary. The abundance and enrichment of these populations were estimated from the measured initial MIDs using the binomial and mixing relationships described in Equations 3 and 6. These populations were used to initialize the respective metabolite pools in INCA.

Kinetic models were fitted to mean MIDs obtained from multiple mice (n = 2-3) at each time point. Technical replicates were averaged for each mouse, but unlike the stationary models fitted to individual mice, isotopologue-specific errors were determined from the pooled SEM across the five modeled time points to account for biological variation among mice. These errors were subject to the minimum analytical errors described above. Goodness-of-fit was assessed using the degrees of freedom reported by INCA. The individual BA model fits incorporating cholesterol channeling had 35 degrees of freedom (Fig. 6A), whereas the consolidated TCA/TDCA and TCDCA/TαMCA/TβMCA pathway models had 50 and 63 degrees of freedom, respectively.

Individual BA pool sizes were constrained to 100 arbitrary units to determine turnover rates (% pool/h; Fig. 6D and Supplemental Fig. 6D). To determine fractional cholesterol source contributions, the combined flux of hepatic and channeled cholesterol to BA synthesis was constrained to unity. Apparent BA half-lives were calculated as t1/2 = ln(2)/k, where k is the fractional turnover rate. The body-water pool was assigned an arbitrarily large size to minimize the influence of precursor utilization by synthetic pathways on body-water enrichment. The hepatic cholesterol pool size was set to the measured mean hepatic cholesterol content and was allowed to turn over independently of its utilization for BA synthesis. Models with and without cholesterol channeling were compared, and simulations were extended to 600 h to examine the long-term consequences of cholesterol channeling on BA enrichment.

To evaluate whether differences in BA labeling kinetics could be explained by precursor-product relationships, consolidated models of the CA- and CDCA-derived pathways were developed (Fig. 6E,F). The CA-derived pathway incorporated a common CA precursor supplying TCA and TDCA, whereas the CDCA-derived pathway incorporated sequential conversion of CDCA to αMCA and βMCA. The models were constrained by the MIDs of all measured BA species within each pathway, body-water enrichment, and hepatic cholesterol MIDs. The combined flux of hepatic and channeled cholesterol into each pathway was constrained to unity, while BA pool sizes were estimated by the model. Differences in the fractional contribution of channeled cholesterol to the two pathways were assessed by comparing Bonferroni-adjusted 97.5% confidence intervals obtained by parameter continuation (ΔSSR = 5.024; Supplemental Fig. 6F).

### Software

Individual high-resolution m/z values representing each isotopologue were extracted using TraceFinder 4.1 (Thermo Scientific, Waltham, MA) with a 4-ppm mass tolerance. LC-MS/MS BA data were acquired and processed using Analyst 1.7.1 (Sciex, Marlborough, MA). Graph preparation and statistical analyses were performed using GraphPad Prism 10.4 (GraphPad Software, Boston, MA). MATLAB R2024b (MathWorks, Natick, MA) was used to solve matrix equations and run INCA 2.5 (Vanderbilt University, Nashville, TN). Figures were created with assistance from BioRender.com. ChatGPT (OpenAI) was used to assist with manuscript editing, literature searches and data organization. The authors reviewed and verified the work and take full responsibility for the scientific content, interpretation of data, and final manuscript.

## Data availability

Data supporting the findings of this study are provided in the article, supplemental information, and accompanying source data files.

## Code availability

Metabolic flux analyses were performed using INCA 2.5. Model reaction equations, hydrogen atom mappings, and constraints are provided in Supplemental Table 9.

## Author contributions

XF developed the mass spectrometry methodology, performed sample analyses and modeling, and wrote the initial manuscript draft. BAK and AM performed the KUMC mouse experiments. JAF, BK, MIV, AA, and SD performed the UT Southwestern mouse experiments. SR performed experiments comparing hepatic and plasma bile acid labeling. MV assisted with data analysis. MAM supervised and SS performed the cell culture experiments. JGM supervised the mass spectrometry facility. JDH conceived the SREBP-2 transgenic mouse experiments and contributed to the interpretation of cholesterol metabolism. SFQ designed and conducted studies undertaken during manuscript revision. JPT designed and supervised the KUMC experiments. SCB designed the tracer experiments, developed the metabolic models, performed metabolic flux analyses, supervised the UT Southwestern experiments, and wrote subsequent manuscript drafts. JPT and SCB obtained funding. All authors reviewed and edited the manuscript.

## Acknowledgments

The authors acknowledge the UT Southwestern NORC Metabolic Phenotyping and Quantitative Metabolism Cores (NIH P30DK127984). Financial support was provided by the EFSD and Novo Nordisk A/S Programme for Diabetes Research in Europe 2025 (SFQ) and Orion Research Foundation sr (SFQ). NIH R01DK078184 (SCB), R01DK128168 (SCB), R01DK121497 (JPT, SCB), UL1TR003163 (JGM), P01HL-160487 (JGM and JDH), an endowment from the Dr. Robert C. and Veronica Atkins Foundation (SCB), and the UT Southwestern Center for Human Nutrition.

We thank Altti Laakso, Daniel Segercrantz, Päivi Ihamuotila, and Sabrina Belgasem for valuable technical assistance.

## Competing interests

The authors declare no competing interests.

## Supplemental Data

**Supplemental Figure 1.**
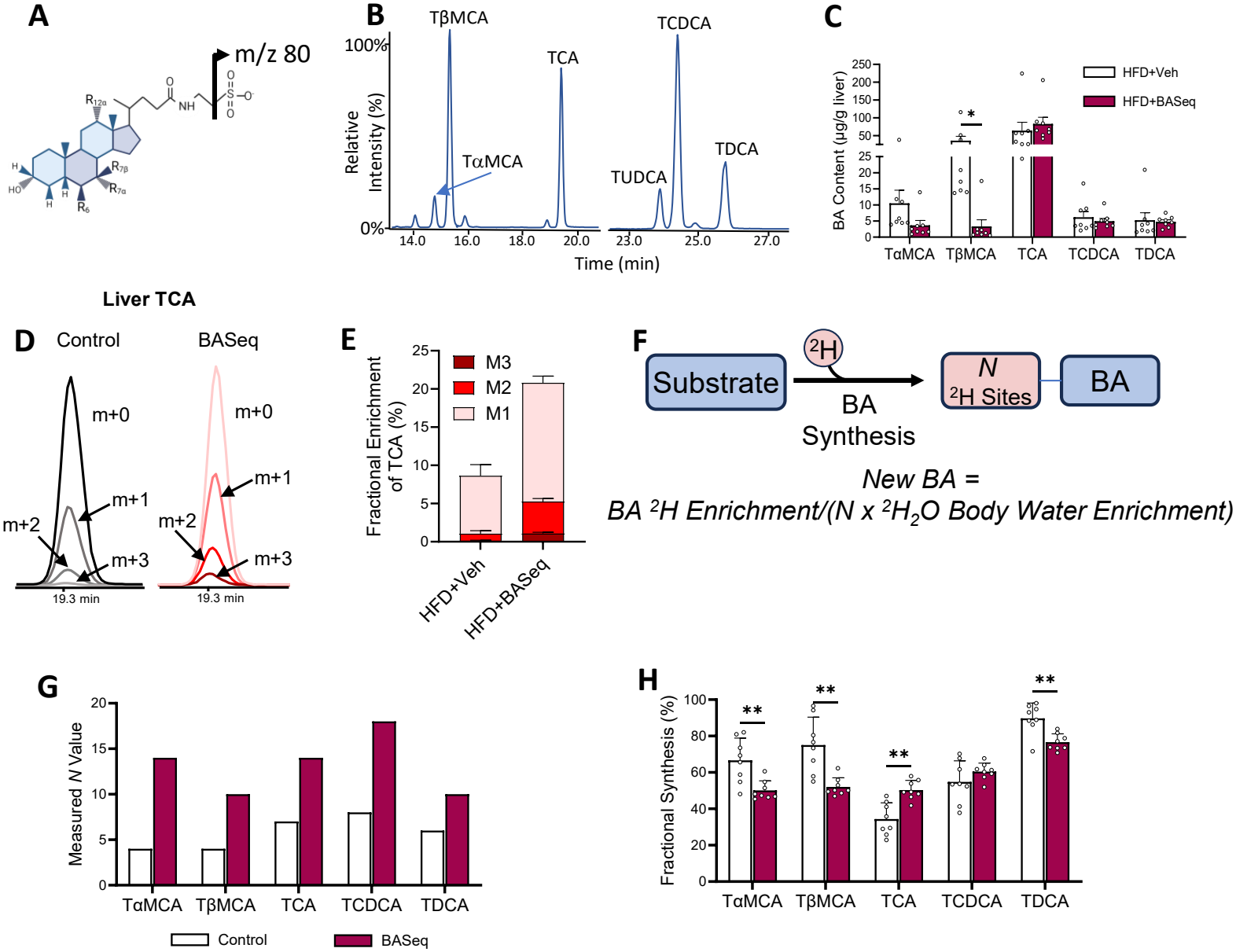
Conventional analysis of ^2^H incorporation into bile acids fails. Male mice fed a high-fat diet (HFD) with or without cholestyramine treatment (BASeq) were administered ^2^H_2_O and given overnight access to food. (A) The SO3− anion (m/z 80), derived from the taurine moiety, was selected as the product ion for multiple reaction monitoring (MRM) of taurine-conjugated BAs. (B) Representative LC-MS/MS chromatograms of hepatic BAs. (C) Total BA concentrations in liver. (D) Extracted ion chromatograms showing the mass isotopologue distribution (MID) of taurocholic acid (TCA). (E) Fractional enrichment of TCA isotopologues. (F) Conventional fractional synthesis of hepatic BAs, calculated by normalizing BA enrichment to body-water ^2^H enrichment and the number of labeling sites (N). (G) Nominal N values for individual BAs assuming a single binomial labeling distribution. (H) Fractional synthesis of taurine-conjugated BAs calculated using the N values from panel G. These preliminary measurements used the m/z 80 product ion and illustrate the failure of the conventional single-binomial analysis. Subsequent source-resolved analyses used the m/z 124 product ion to measure labeling of the cholesterol-derived sterol moiety. Data are shown as mean ± SEM (n = 8 per group). Where indicated, statistical significance was determined by unpaired two-tailed t tests.

**Supplemental Figure 2.**
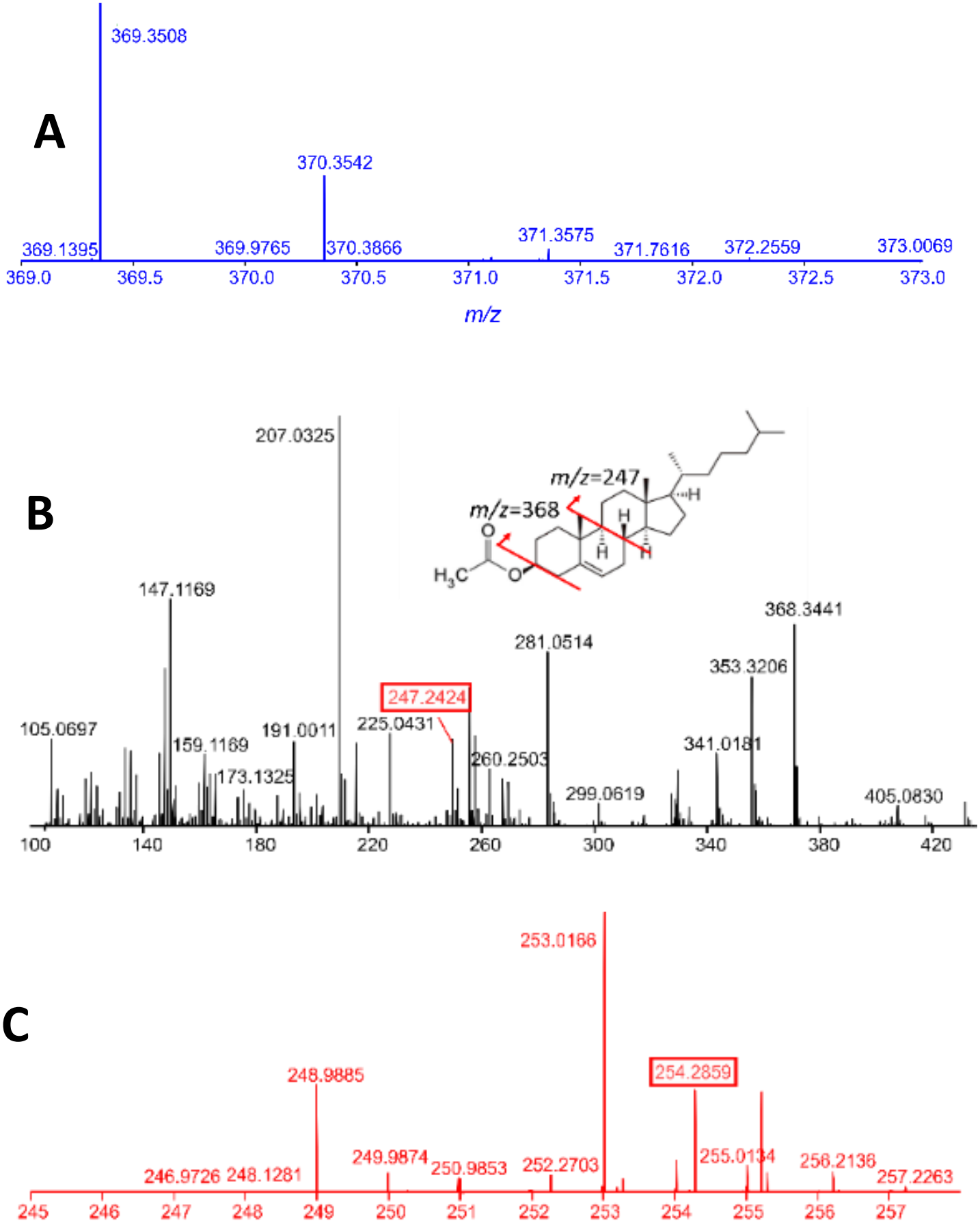
Detection of ^2^H incorporation into cholesterol by HR-LC-MS and HR-GC-MS. (A) APCI (+) mass spectrum of cholesterol acquired by LC-MS. (B) EI mass spectrum of acetylated cholesterol acquired at a resolution of 60,000. The fragment at m/z 247.2422 was selected for measurement of cholesterol labeling by HR-GC-MS. (C) EI mass spectrum of [25,26,26,26,27,27,27-2H7]cholesterol, confirming the identity of the m/z 247 fragment by the expected M+7 mass shift.

**Supplemental Figure 3.**
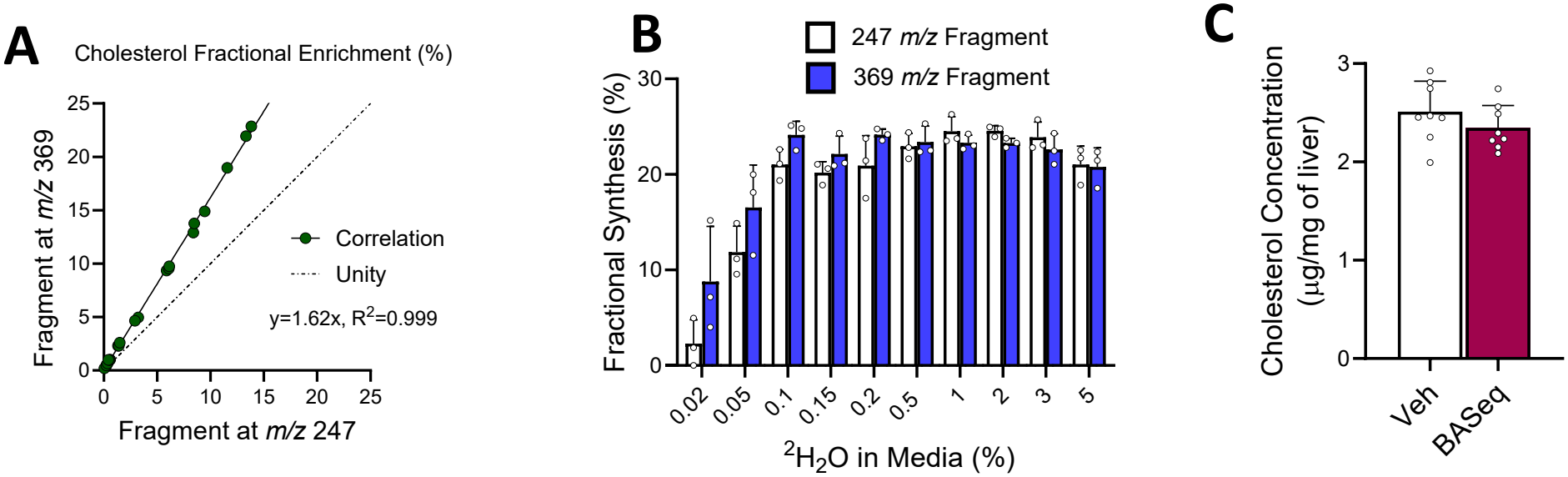
Determination of cholesterol synthesis from two cholesterol fragments in HepG2 cells. HepG2 cells were incubated for 24 h in medium containing 0–5% ^2^H_2_O, and cholesterol enrichment was measured by HR-GC-MS and HR-LC-MS. (A) Correlation between the weighted molecular ^2^H enrichments of the m/z 247 and m/z 369 cholesterol fragments. (B) Fractional cholesterol synthesis in HepG2 cells as a function of ^2^H_2_O concentration. (C) Hepatic cholesterol concentration in mice fed HFD ± BASeq. Data are shown as mean ± SD (n = 3 HepG2 experiments; n = 8 per HFD ± BASeq group).

**Supplemental Figure 4.**
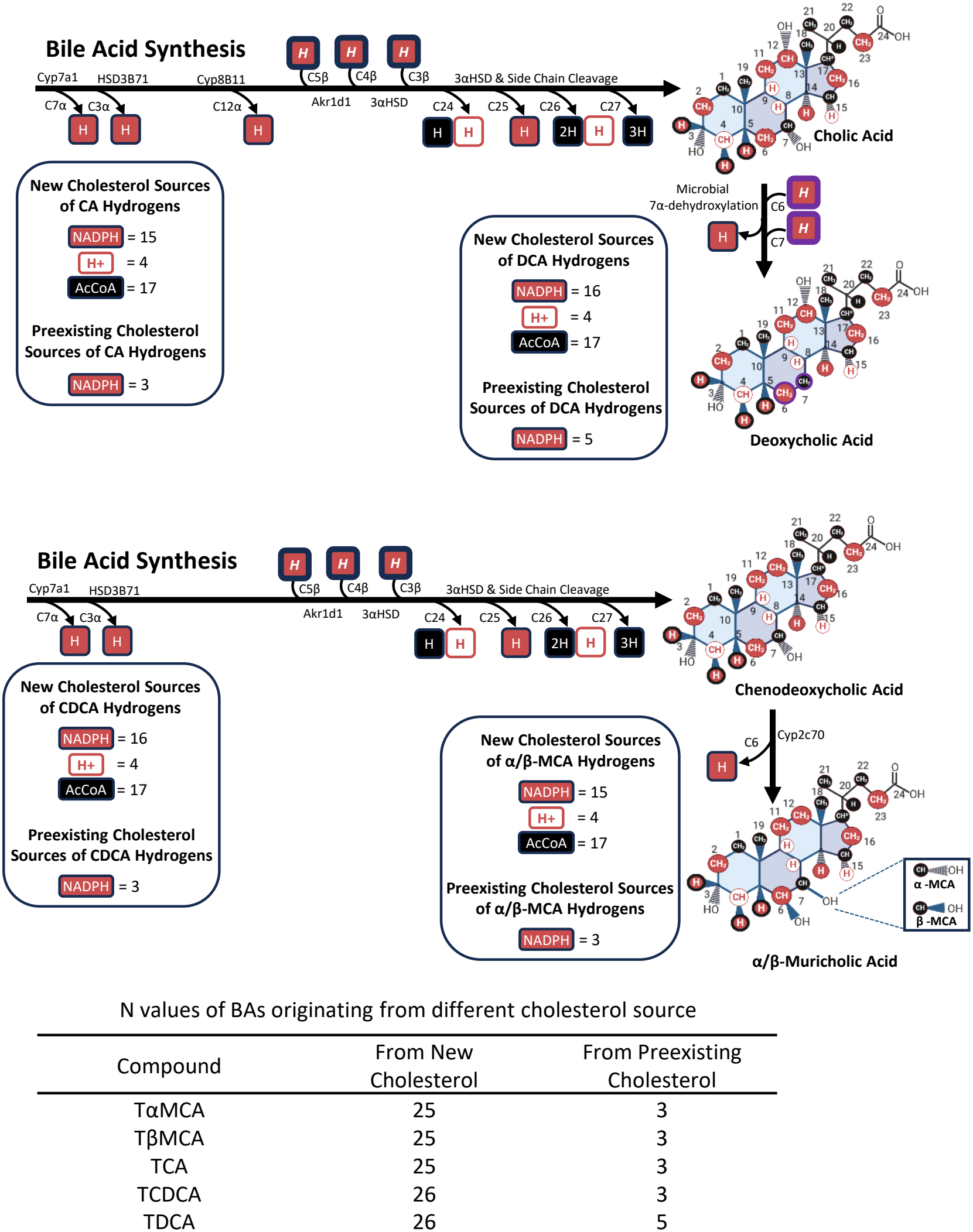
Sources of hydrogen incorporated during synthesis of taurine-conjugated bile acids. Hydrogen transitions are shown for synthesis of cholic acid (CA), chenodeoxycholic acid (CDCA), α/β-muricholic acid (MCA), and deoxycholic acid (DCA). For BAs derived from newly synthesized cholesterol, effective N values were calculated from the numbers of NADPH/H^+^- and acetyl-CoA-derived hydrogens retained in each BA using the source-specific labeling efficiencies determined in Fig. 3. For BAs derived from preexisting cholesterol, N values reflect only hydrogens introduced during BA synthesis. The resulting N values used for modeling TαMCA, TβMCA, TCA, TCDCA, and TDCA are summarized in the table.

**Supplemental Figure 5.**
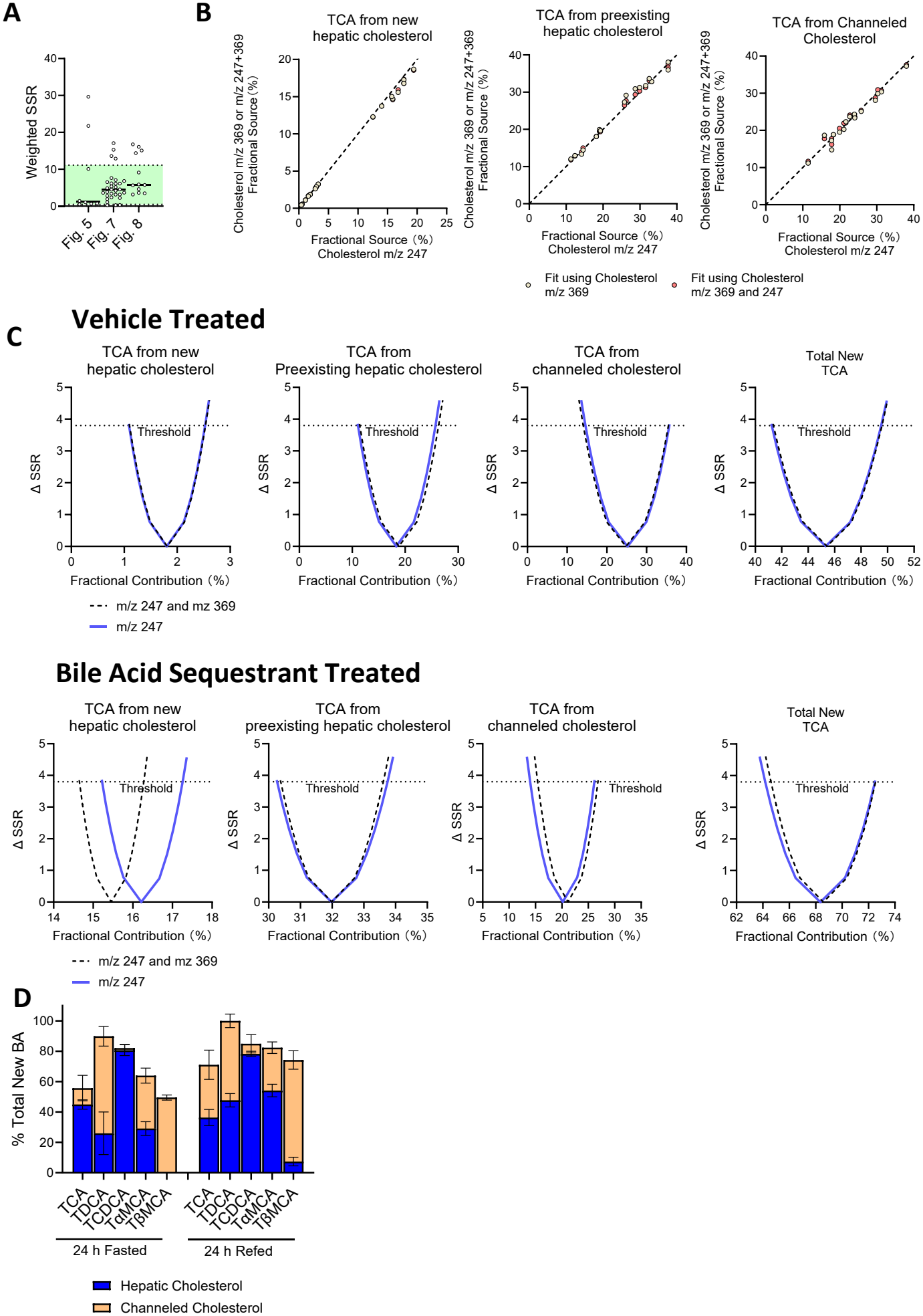
Goodness-of-fit, cholesterol-fragment robustness, and parameter resolution of the INCA channeling model. (A) Weighted sums of squared residuals (SSR) for individual INCA fits used in the indicated main-text figures. The shaded region denotes the expected 95% SSR range (0.48–11.14) for four degrees of freedom; horizontal lines indicate medians. (B) Comparison of fitted contributions to TCA synthesis from newly synthesized hepatic cholesterol, preexisting hepatic cholesterol, and channeled cholesterol using the cholesterol m/z 247 fragment alone, the m/z 369 ion alone, or both measurements simultaneously. Dashed lines indicate identity. Individual HFD-fed vehicle- and BASeq-treated mice are shown (n = 8 per group). (C) Parameter-continuation profiles from group-averaged vehicle- and BASeq-treated datasets fitted using m/z 247 alone or both m/z 247 and 369. Curves show the increase in SSR as each indicated source contribution was varied from its best-fit value. Horizontal dotted lines indicate the threshold defining the 95% profile-likelihood confidence interval. (D) Fractional synthesis of individual BAs from hepatic and channeled cholesterol after 24 h of fasting or 24 h of subsequent refeeding.

**Supplemental Figure 6.**
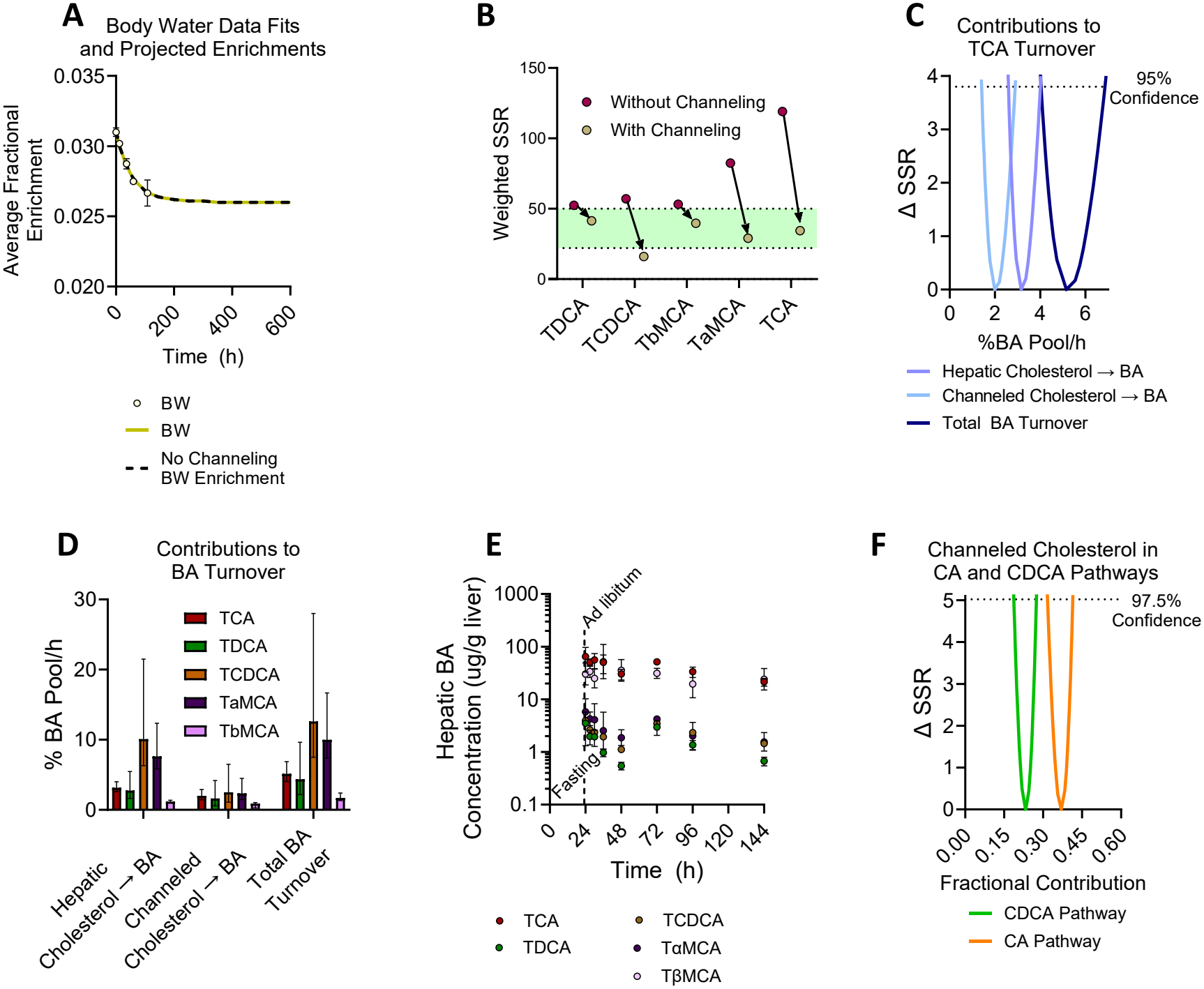
Kinetic model validation. (A) Body-water enrichment time course and model fits projected to 600 h. (B) Comparison of weighted SSRs for individual BA kinetic models with and without cholesterol channeling. The shaded region indicates the approximate expected 95% goodness-of-fit range. (C) Parameter-continuation profiles for contributions of hepatic cholesterol and channeled cholesterol to TCA turnover and total TCA turnover. Fluxes are expressed relative to BA pool size (% pool/h). Curves indicate the increase in weighted SSR from the best-fit estimate, with the dotted line indicating the 95% confidence threshold. (D) Contributions of hepatic and channeled cholesterol to individual BA turnover and total BA turnover, expressed as % pool/h. Bars indicate best-fit estimates with 95% profile-likelihood confidence intervals. (E) Hepatic concentrations of individual BAs during fasting and refeeding (mean ± SD, n=3/time point). (F) Parameter-continuation profiles for the fractional contribution of channeled cholesterol to the CA- and CDCA-derived pathways, estimated from the consolidated kinetic models. The dotted line indicates the Bonferroni-adjusted 97.5% confidence threshold (ΔSSR = 5.024) used to assess statistical significance in Fig. 6G.

**Supplemental Figure 7.**
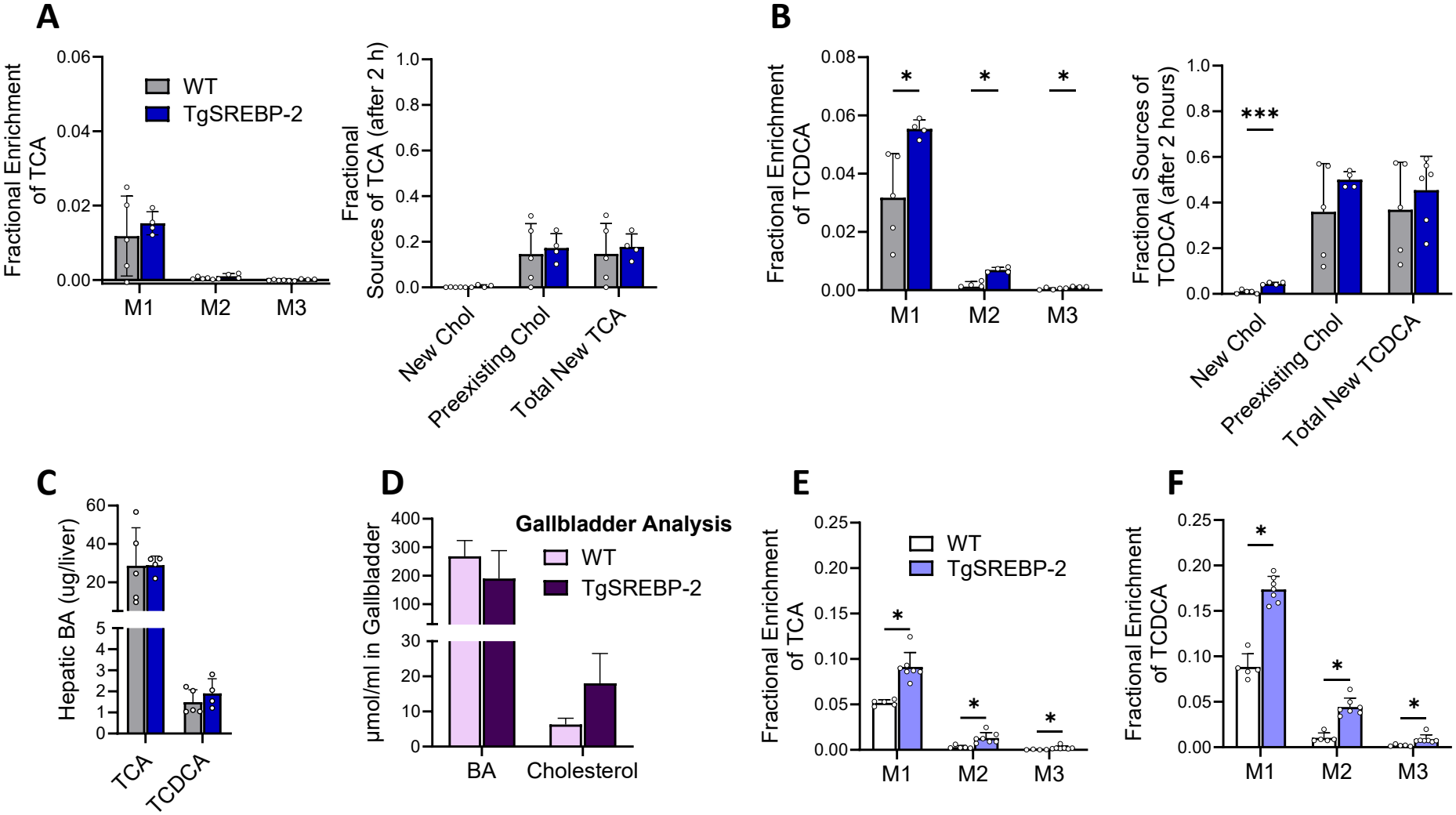
Bile acid labeling and pool measurements in TgSREBP-2 mice. (A) TCA isotopologue enrichment and fractional contributions of newly synthesized cholesterol, preexisting cholesterol, and total newly synthesized TCA after 2 h of ^2^H_2_O exposure. (B) TCDCA isotopologue enrichment and corresponding fractional source contributions after 2 h of ^2^H_2_O exposure. (C) Hepatic TCA and TCDCA content. (D) Gallbladder BA and cholesterol concentrations. (E) TCA and (F) TCDCA isotopologue enrichment after 21 h of ^2^H_2_O exposure. Data are shown as mean ± SD. Significance was determined by unpaired two-tailed t tests. WT, wild type; TgSREBP-2, SREBP-2 transgenic.

**Supplemental Figure 8.**
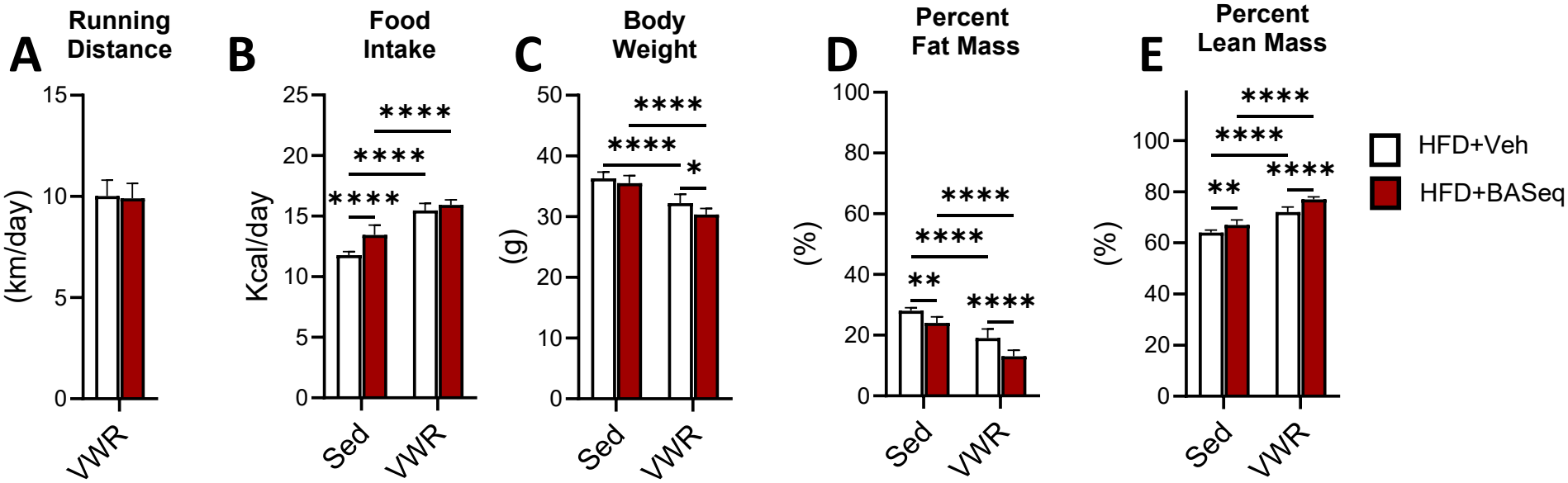
Effect of exercise and BA sequestration on food intake and body composition. Male mice were fed HFD ± cholestyramine (BASeq) in cages with voluntary running wheels (VWR) or locked wheels (sedentary, SED). After one month, mice were administered ^2^H_2_O and allowed overnight access to food. (A) Daily running distance. (B) Food intake. (C) Body weight. (D) Percent fat mass and (E) percent lean mass. Data are shown as mean ± SD (n = 8 per group). Significance was determined by two-way ANOVA with Holm-Šídák’s multiple-comparisons test.

**Supplemental Figure 9.**
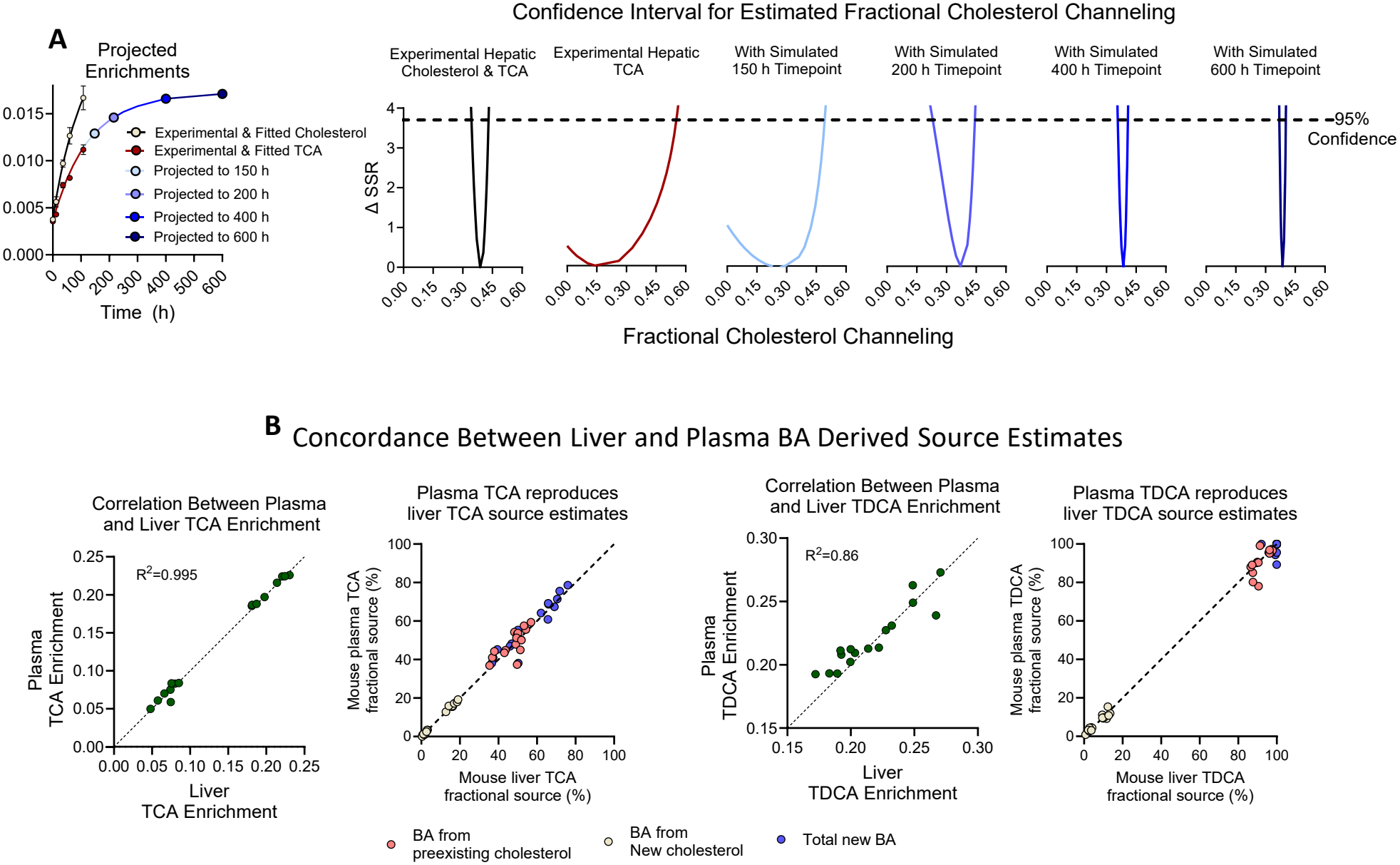
Potential for noninvasive assessment of bile acid dynamics. (A) Simulated extension of the TCA labeling time course to assess the potential for resolving cholesterol channeling independently of hepatic cholesterol enrichment measurements. Left, experimental and fitted hepatic cholesterol and TCA enrichments through 108 h, with projected enrichments at 150, 200, 400, and 600 h. Right, parameter-continuation profiles for fractional cholesterol channeling estimated using experimental hepatic cholesterol and TCA measurements, TCA measurements alone, or TCA measurements supplemented with a single simulated MID at the indicated later time point. Simulated measurements were generated from the original model fitted with hepatic cholesterol and TCA data. Dotted lines indicate the 95% confidence threshold. (B) Comparison of ^2^H enrichment and fractional BA source contributions estimated independently from matched plasma and liver TCA and TDCA MIDs using the cholesterol-source regression model. Contributions from preexisting cholesterol, newly synthesized cholesterol, and total newly synthesized BA are shown. Dashed lines indicate identity.

## Supplemental Tables

**Supplemental Table 1.**
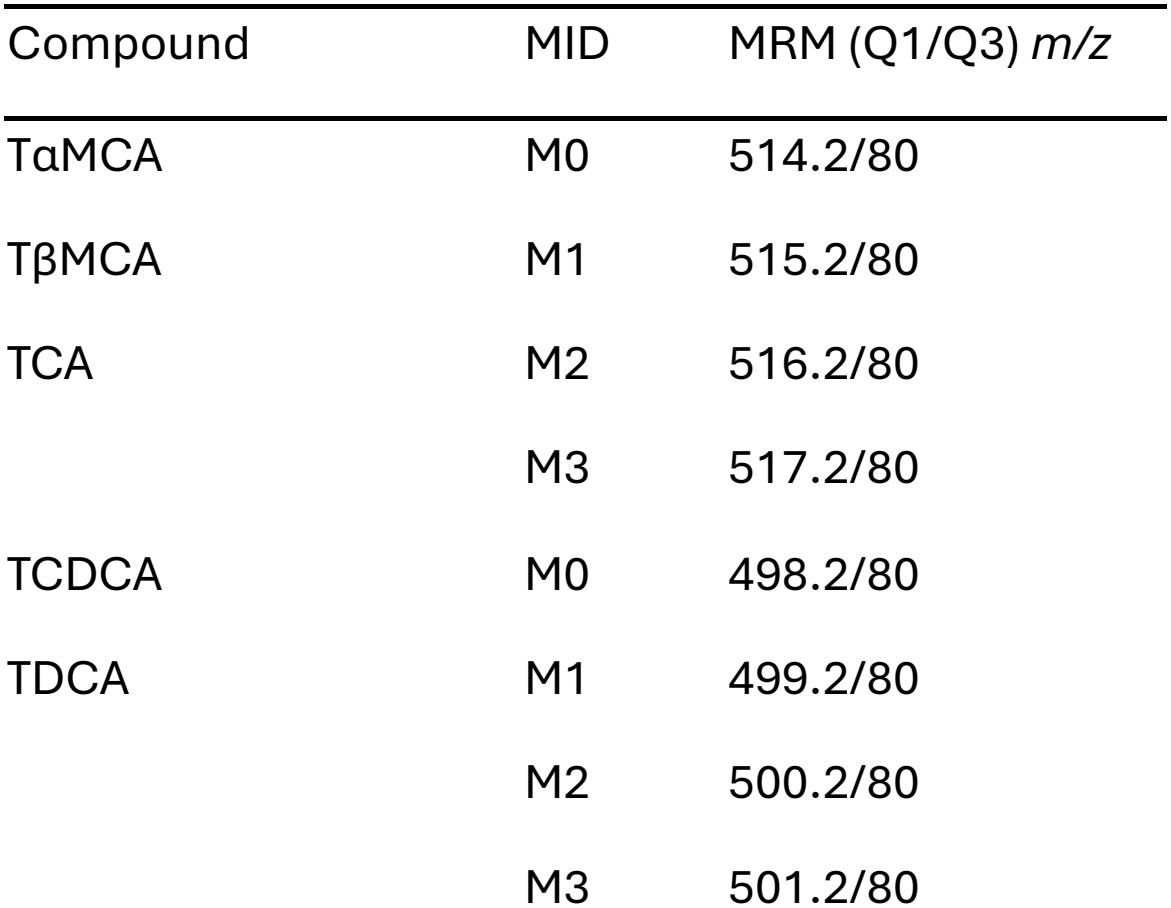
MRM transitions for ^2^H-labeled bile acids monitored using the SO_3_⁻ product ion.

| Compound | MID | MRM (Q1/Q3) *m/z* |
|---|---|---|
| TαMCA | M0 | 514.2/80 |
| TβMCA | M1 | 515.2/80 |
| TCA | M2 | 516.2/80 |
|  | M3 | 517.2/80 |
| TCDCA | M0 | 498.2/80 |
| TDCA | M1 | 499.2/80 |
|  | M2 | 500.2/80 |
|  | M3 | 501.2/80 |

**Supplemental Table 2.** Estimated number of exchangeable hydrogens in cholesterol fragment ions detected by HR-LC-MS / HR-GC-MS.

| **Sample** | **Fragment Ion *m/z*** | **Fragment** | **H From Acetyl-CoA** | **H From NADPH/**H<sup>+</sup> | **Theoretical *N*** | **Observed *N*** | **Missing N** | **Detection Method** |
|---|---|---|---|---|---|---|---|---|
| Mouse Liver | 369 (C<sub>27</sub>H<sub>45</sub>) | Intact | 23 | 22 | 45 | 30.0±1.5 | 15.0±1.5 | HR-LC-MS |
| Mouse Liver | 247 (C<sub>18</sub>H<sub>31</sub>) | C/D Rings and Side-Chain | 17 | 14 | 31 | 20.2±0.5 | 10.8±0.5 | HR-GC-MS |
| HepG2 cells | 369 (C<sub>27</sub>H<sub>45</sub>) | Intact | 23 | 22 | 45 | 20.2±0.4 | 24.8±0.4 | HR-LC-MS |
| HepG2 cells | 247 (C<sub>18</sub>H<sub>31</sub>) | C/D Rings and Side-Chain | 17 | 14 | 31 | 12.7±0.5 | 18.3±0.5 | HR-GC-MS |

**Supplemental Table 3.** MRM transitions for ^2^H-labeled BAs monitored using the taurine-derived NH(CH₂)₂SO₃⁻ product ion.

| Compound | MID | MRM (Q1/Q3) *m/z* |
|---|---|---|
| TαMCA | M0 | 514.2/124 |
| TβMCA | M1 | 515.2/124 |
| TCA | M2 | 516.2/124 |
|  | M3 | 517.2/124 |
| TCDCA | M0 | 498.2/124 |
| TDCA | M1 | 499.2/124 |
|  | M2 | 500.2/124 |
|  | M3 | 501.2/124 |

**Supplemental Table 4.** Mass isotopologue distributions associated with Figures 4, 5A–B, and 8, and Supplemental Figure 9B.

| **Group** | **Analyte** | **n** | **M+0** | **M+1** | **M+2** | **M+3** | **M+4** |
|---|---|---|---|---|---|---|---|
| SED | TCA | 8 | 0.93779 ± 0.009950 | 0.055550 ± 0.008240 | 0.005440 ± 0.001920 | 0.001220 ± 0.000480 | — |
| SED + BASeq | TCA | 8 | 0.843760 ± 0.014050 | 0.116280 ± 0.009280 | 0.031580 ± 0.003800 | 0.008390 ± 0.001420 | — |
| VWR | TCA | 8 | 0.924970 ± 0.007450 | 0.066310 ± 0.005900 | 0.007250 ± 0.001860 | 0.001480 ± 0.000590 | — |
| VWR + BASeq | TCA | 8 | 0.850690 ± 0.006210 | 0.113310 ± 0.004220 | 0.029390 ± 0.001840 | 0.006620 ± 0.000610 | — |
| SED | TDCA | 8 | 0.826040 ± 0.008750 | 0.157780 ± 0.007500 | 0.014880 ± 0.001710 | 0.001300 ± 0.000520 | — |
| SED + BASeq | TDCA | 8 | 0.797820 ± 0.013610 | 0.168590 ± 0.007980 | 0.027980 ± 0.004480 | 0.005610 ± 0.001530 | — |
| VWR | TDCA | 8 | 0.830390 ± 0.015710 | 0.153170 ± 0.012290 | 0.014720 ± 0.002950 | 0.001720 ± 0.000830 | — |
| VWR + BASeq | TDCA | 8 | 0.805350 ± 0.011690 | 0.163250 ± 0.008920 | 0.026250 ± 0.002580 | 0.005150 ± 0.001010 | — |
| SED | TCDCA | 8 | 0.876330 ± 0.015940 | 0.105490 ± 0.010100 | 0.014470 ± 0.004960 | 0.003710 ± 0.001450 | — |
| SED + BASeq | TCDCA | 8 | 0.740810 ± 0.016210 | 0.182740 ± 0.009890 | 0.059960 ± 0.006060 | 0.016500 ± 0.002380 | — |
| VWR | TCDCA | 8 | 0.861620 ± 0.020670 | 0.112420 ± 0.014520 | 0.020640 ± 0.005100 | 0.005320 ± 0.001440 | — |
| VWR + BASeq | TCDCA | 8 | 0.731280 ± 0.009920 | 0.192920 ± 0.007200 | 0.060150 ± 0.002900 | 0.015650 ± 0.000690 | — |
| SED | TαMCA | 8 | 0.921360 ± 0.008020 | 0.073600 ± 0.006350 | 0.004170 ± 0.001540 | 0.000875 ± 0.000447 | — |
| SED + BASeq | TαMCA | 8 | 0.827090 ± 0.016610 | 0.132360 ± 0.010280 | 0.031980 ± 0.005420 | 0.008570 ± 0.001550 | — |
| VWR | TαMCA | 8 | 0.911580 ± 0.008680 | 0.079760 ± 0.006910 | 0.007250 ± 0.002270 | 0.001410 ± 0.000500 | — |
| VWR + BASeq | TαMCA | 8 | 0.804200 ± 0.020080 | 0.147420 ± 0.013510 | 0.039050 ± 0.005340 | 0.009330 ± 0.001840 | — |
| SED | TβMCA | 8 | 0.928360 ± 0.005090 | 0.069170 ± 0.004860 | 0.002430 ± 0.000660 | 0.000036 ± 0.000168 | — |
| SED + BASeq | TβMCA | 8 | 0.878920 ± 0.012210 | 0.102100 ± 0.008820 | 0.015470 ± 0.003640 | 0.003510 ± 0.000850 | — |
| VWR | TβMCA | 8 | 0.925920 ± 0.007250 | 0.072000 ± 0.007090 | 0.001980 ± 0.000460 | 0.000102 ± 0.000082 | — |
| VWR + BASeq | TβMCA | 8 | 0.866170 ± 0.020240 | 0.107980 ± 0.013620 | 0.020860 ± 0.006070 | 0.004980 ± 0.001240 | — |
| SED | Chol. m/z 247 | 8 | 0.951340 ± 0.019750 | 0.033860 ± 0.013360 | 0.011640 ± 0.005240 | 0.002900 ± 0.001050 | 0.000263 ± 0.000151 |
| SED + BASeq | Chol. m/z 247 | 8 | 0.819430 ± 0.022020 | 0.122800 ± 0.017640 | 0.046740 ± 0.004810 | 0.010250 ± 0.001240 | 0.000775 ± 0.000191 |
| VWR | Chol. m/z 247 | 7 | 0.929630 ± 0.016900 | 0.051040 ± 0.011670 | 0.015690 ± 0.004370 | 0.003460 ± 0.001030 | 0.000214 ± 0.000069 |
| VWR + BASeq | Chol. m/z 247 | 8 | 0.800790 ± 0.010330 | 0.141200 ± 0.008090 | 0.048040 ± 0.002350 | 0.009250 ± 0.000630 | 0.000675 ± 0.000104 |
| SED | Chol. m/z 369 | 8 | 0.939460 ± 0.024180 | 0.032150 ± 0.012890 | 0.018560 ± 0.007860 | 0.007990 ± 0.002760 | 0.001830 ± 0.000860 |
| SED + BASeq | Chol. m/z 369 | 8 | 0.775670 ± 0.026660 | 0.118100 ± 0.018390 | 0.071430 ± 0.008060 | 0.027580 ± 0.003060 | 0.007220 ± 0.001390 |
| SED | Plasma TCA | 8 | 0.937494 ± 0.009730 | 0.055973 ± 0.007420 | 0.004875 ± 0.002137 | 0.001658 ± 0.000942 | — |
| SED + BASeq | Plasma TCA | 8 | 0.842473 ± 0.013064 | 0.117494 ± 0.009186 | 0.031683 ± 0.003451 | 0.008350 ± 0.001330 | — |
| SED | Plasma TDCA | 8 | 0.816039 ± 0.008071 | 0.166454 ± 0.007720 | 0.016227 ± 0.001650 | 0.001280 ± 0.000677 | — |
| SED + BASeq | Plasma TDCA | 8 | 0.799293 ± 0.016948 | 0.168177 ± 0.014168 | 0.027201 ± 0.003315 | 0.005329 ± 0.002112 | — |

Values are mean ± SD. All analytes are hepatic unless identified as plasma. —, not measured.

**Supplemental Table 5.** Body-water ^2^H enrichment in mouse studies.

| **Mouse Experiments** |  |  |  |  |
| **Experiment** | **Conditions** | **N** | **M+0** | **M+1** |
|---|---|---|---|---|
| HFD SED/VWR ± BASeq | SED | 8 | 0.95880 ± 0.00273 | 0.04120 ± 0.00273 |
| HFD SED/VWR ± BASeq | SED + BASeq | 8 | 0.96126 ± 0.00316 | 0.03874 ± 0.00316 |
| HFD SED/VWR ± BASeq | VWR | 8 | 0.96405 ± 0.00340 | 0.03595 ± 0.00340 |
| HFD SED/VWR ± BASeq | VWR + BASeq | 8 | 0.96507 ± 0.00128 | 0.03493 ± 0.00128 |
| SREBP2 transgenic | 21 h D<sub>2</sub>O, WT | 5 | 0.97112 ± 0.00333 | 0.02888 ± 0.00333 |
| SREBP2 transgenic | 21 h D<sub>2</sub>O, SREBP2 Tg | 7 | 0.96584 ± 0.00881 | 0.03416 ± 0.00881 |
| SREBP2 transgenic | 2 h D<sub>2</sub>O, WT | 5 | 0.97118 ± 0.00093 | 0.02882 ± 0.00093 |
| SREBP2 transgenic | 2 h D<sub>2</sub>O, SREBP2 Tg | 4 | 0.97240 ± 0.00055 | 0.02760 ± 0.00055 |
| Fasting/refeeding | 24 h (0 h refeed) | 3 | 0.96063 ± 0.00220 | 0.03937 ± 0.00220 |
| Fasting/refeeding | 27 h (3 h refeed) | 3 | 0.96370 ± 0.00301 | 0.03630 ± 0.00301 |
| Fasting/refeeding | 30 h (6 h refeed) | 3 | 0.96463 ± 0.00357 | 0.03537 ± 0.00357 |
| Fasting/refeeding | 36 h (12 h refeed) | 3 | 0.96897 ± 0.00049 | 0.03103 ± 0.00049 |
| Fasting/refeeding | 48 h (24 h refeed) | 3 | 0.96980 ± 0.00020 | 0.03020 ± 0.00020 |
| Fasting/refeeding | 72 h (48 h refeed) | 3 | 0.97127 ± 0.00061 | 0.02873 ± 0.00061 |
| Fasting/refeeding | 96 h (72 h refeed) | 3 | 0.97250 ± 0.00026 | 0.02750 ± 0.00026 |
| Fasting/refeeding | 144 h (120 h refeed) | 3 | 0.97337 ± 0.00162 | 0.02663 ± 0.00162 |

**Supplemental Table 6.** Mass isotopologue distributions associated with the fasting-refeeding experiment in Figures 5 and 6. *Mean ± SD of natural*-*abundance*-*corrected fractional MIDs*.

| **Labeling (h)** | **Refeed (h)** | **Analyte** | **n** | **M+0** | **M+1** | **M+2** | **M+3** | **M+4** |
|---|---|---|---|---|---|---|---|---|
| 24 | 0 | TCA | 3 | 0.929607 ± 0.012370 | 0.059318 ± 0.008766 | 0.009236 ± 0.002790 | 0.001840 ± 0.000833 | — |
| 27 | 3 | TCA | 3 | 0.929472 ± 0.006273 | 0.059622 ± 0.004875 | 0.009049 ± 0.001410 | 0.001857 ± 0.000109 | — |
| 30 | 6 | TCA | 3 | 0.925842 ± 0.009591 | 0.062182 ± 0.004941 | 0.009793 ± 0.003852 | 0.002184 ± 0.000843 | — |
| 36 | 12 | TCA | 3 | 0.924293 ± 0.003036 | 0.064287 ± 0.002315 | 0.009733 ± 0.000843 | 0.001687 ± 0.000397 | — |
| 48 | 24 | TCA | 3 | 0.907523 ± 0.002896 | 0.079596 ± 0.003632 | 0.011003 ± 0.001370 | 0.001879 ± 0.000293 | — |
| 72 | 48 | TCA | 3 | 0.848733 ± 0.008174 | 0.122385 ± 0.005315 | 0.023959 ± 0.002402 | 0.004923 ± 0.000862 | — |
| 96 | 72 | TCA | 2 | 0.836385 ± 0.000898 | 0.128882 ± 0.001047 | 0.028949 ± 0.000197 | 0.005784 ± 0.000048 | — |
| 144 | 120 | TCA | 3 | 0.779693 ± 0.017333 | 0.169203 ± 0.012769 | 0.042918 ± 0.003957 | 0.008186 ± 0.000654 | — |
| 24 | 0 | TDCA | 3 | 0.824463 ± 0.019281 | 0.156133 ± 0.015357 | 0.017412 ± 0.003907 | 0.001992 ± 0.000888 | — |
| 27 | 3 | TDCA | 3 | 0.829300 ± 0.008334 | 0.151926 ± 0.006941 | 0.016524 ± 0.001436 | 0.002251 ± 0.000081 | — |
| 30 | 6 | TDCA | 3 | 0.825440 ± 0.019212 | 0.151987 ± 0.015234 | 0.019936 ± 0.004110 | 0.002637 ± 0.001166 | — |
| 36 | 12 | TDCA | 3 | 0.827792 ± 0.000477 | 0.151419 ± 0.001064 | 0.018069 ± 0.001077 | 0.002719 ± 0.000653 | — |
| 48 | 24 | TDCA | 3 | 0.818965 ± 0.007156 | 0.158431 ± 0.005705 | 0.019890 ± 0.000688 | 0.002714 ± 0.001009 | — |
| 72 | 48 | TDCA | 3 | 0.801336 ± 0.011563 | 0.163443 ± 0.009831 | 0.029473 ± 0.001571 | 0.005748 ± 0.000985 | — |
| 96 | 72 | TDCA | 2 | 0.796095 ± 0.001486 | 0.164842 ± 0.000293 | 0.032233 ± 0.002039 | 0.006830 ± 0.000260 | — |
| 144 | 120 | TDCA | 2 | 0.741433 ± 0.010725 | 0.200990 ± 0.007836 | 0.048195 ± 0.002849 | 0.009382 ± 0.000040 | — |
| 24 | 0 | TCDCA | 3 | 0.857144 ± 0.019680 | 0.114055 ± 0.009850 | 0.022303 ± 0.008056 | 0.006498 ± 0.002268 | — |
| 27 | 3 | TCDCA | 3 | 0.858262 ± 0.009412 | 0.116385 ± 0.005700 | 0.019855 ± 0.003187 | 0.005497 ± 0.000585 | — |
| 30 | 6 | TCDCA | 3 | 0.864712 ± 0.012753 | 0.111287 ± 0.007692 | 0.018257 ± 0.004187 | 0.005743 ± 0.001145 | — |
| 36 | 12 | TCDCA | 3 | 0.882140 ± 0.004015 | 0.098430 ± 0.003676 | 0.015811 ± 0.000880 | 0.003619 ± 0.000937 | — |
| 48 | 24 | TCDCA | 3 | 0.858411 ± 0.012643 | 0.113426 ± 0.009274 | 0.022770 ± 0.002635 | 0.005393 ± 0.001496 | — |
| 72 | 48 | TCDCA | 3 | 0.805356 ± 0.008260 | 0.147742 ± 0.004243 | 0.037553 ± 0.003505 | 0.009349 ± 0.000626 | — |
| 96 | 72 | TCDCA | 3 | 0.774958 ± 0.016385 | 0.166793 ± 0.010136 | 0.046891 ± 0.004622 | 0.011358 ± 0.002126 | — |
| 144 | 120 | TCDCA | 2 | 0.723773 ± 0.013823 | 0.205377 ± 0.009475 | 0.058522 ± 0.003453 | 0.012328 ± 0.000895 | — |
| 24 | 0 | TαMCA | 3 | 0.910446 ± 0.009137 | 0.078664 ± 0.006900 | 0.008620 ± 0.001771 | 0.002270 ± 0.000663 | — |
| 27 | 3 | TαMCA | 3 | 0.900500 ± 0.008522 | 0.086128 ± 0.005181 | 0.010572 ± 0.002601 | 0.002800 ± 0.000743 | — |
| 30 | 6 | TαMCA | 3 | 0.901274 ± 0.018490 | 0.083856 ± 0.013442 | 0.011875 ± 0.004130 | 0.002995 ± 0.001288 | — |
| 36 | 12 | TαMCA | 3 | 0.891078 ± 0.004301 | 0.092183 ± 0.002000 | 0.013477 ± 0.002138 | 0.003262 ± 0.000320 | — |
| 48 | 24 | TαMCA | 3 | 0.882533 ± 0.006424 | 0.098439 ± 0.004321 | 0.015444 ± 0.001738 | 0.003584 ± 0.000391 | — |
| 72 | 48 | TαMCA | 3 | 0.819052 ± 0.010440 | 0.139315 ± 0.007109 | 0.033982 ± 0.003136 | 0.007650 ± 0.000326 | — |
| 96 | 72 | TαMCA | 3 | 0.793090 ± 0.009350 | 0.155447 ± 0.007201 | 0.041735 ± 0.000899 | 0.009728 ± 0.001276 | — |
| 144 | 120 | TαMCA | 3 | 0.739963 ± 0.023158 | 0.195493 ± 0.016052 | 0.052813 ± 0.006064 | 0.011731 ± 0.001135 | — |
| 24 | 0 | TβMCA | 3 | 0.943913 ± 0.004205 | 0.054164 ± 0.003821 | 0.001818 ± 0.000340 | 0.000105 ± 0.000128 | — |
| 27 | 3 | TβMCA | 3 | 0.940191 ± 0.001491 | 0.057604 ± 0.001681 | 0.001950 ± 0.000477 | 0.000255 ± 0.000176 | — |
| 30 | 6 | TβMCA | 3 | 0.937772 ± 0.006525 | 0.058924 ± 0.005782 | 0.002817 ± 0.000545 | 0.000486 ± 0.000322 | — |
| 36 | 12 | TβMCA | 3 | 0.942819 ± 0.000864 | 0.054608 ± 0.000692 | 0.002176 ± 0.000580 | 0.000396 ± 0.000050 | — |
| 48 | 24 | TβMCA | 3 | 0.927870 ± 0.000793 | 0.067776 ± 0.000430 | 0.003901 ± 0.000944 | 0.000453 ± 0.000151 | — |
| 72 | 48 | TβMCA | 3 | 0.885391 ± 0.006351 | 0.099190 ± 0.003950 | 0.012867 ± 0.002049 | 0.002552 ± 0.000628 | — |
| 96 | 72 | TβMCA | 3 | 0.879464 ± 0.005520 | 0.101726 ± 0.003499 | 0.015591 ± 0.001978 | 0.003218 ± 0.000177 | — |
| 144 | 120 | TβMCA | 3 | 0.805470 ± 0.019371 | 0.153186 ± 0.012970 | 0.034332 ± 0.005490 | 0.007011 ± 0.000920 | — |
| 24 | 0 | Cholesterol (m/z 247) | 3 | 0.936682 ± 0.025832 | 0.042333 ± 0.016521 | 0.016713 ± 0.007168 | 0.003818 ± 0.001983 | 0.000454 ± 0.000323 |
| 27 | 3 | Cholesterol (m/z 247) | 3 | 0.937754 ± 0.009715 | 0.042834 ± 0.006644 | 0.015716 ± 0.002845 | 0.003291 ± 0.000933 | 0.000405 ± 0.000178 |
| 30 | 6 | Cholesterol (m/z 247) | 3 | 0.940936 ± 0.011668 | 0.040441 ± 0.008235 | 0.014963 ± 0.003358 | 0.003382 ± 0.001041 | 0.000278 ± 0.000226 |
| 36 | 12 | Cholesterol (m/z 247) | 3 | 0.942943 ± 0.004146 | 0.041682 ± 0.003786 | 0.013021 ± 0.000594 | 0.002212 ± 0.000400 | 0.000142 ± 0.000126 |
| 48 | 24 | Cholesterol (m/z 247) | 3 | 0.914700 ± 0.013912 | 0.061974 ± 0.009267 | 0.019309 ± 0.004226 | 0.003879 ± 0.000487 | 0.000139 ± 0.000127 |
| 72 | 48 | Cholesterol (m/z 247) | 3 | 0.854083 ± 0.008308 | 0.105116 ± 0.004699 | 0.034034 ± 0.002800 | 0.006196 ± 0.001210 | 0.000571 ± 0.000099 |
| 96 | 72 | Cholesterol (m/z 247) | 3 | 0.809830 ± 0.020437 | 0.136849 ± 0.012732 | 0.044444 ± 0.006164 | 0.008162 ± 0.001331 | 0.000715 ± 0.000343 |
| 144 | 120 | Cholesterol (m/z 247) | 3 | 0.745300 ± 0.032106 | 0.186827 ± 0.021569 | 0.057786 ± 0.008939 | 0.009198 ± 0.001664 | 0.000889 ± 0.000048 |

Labeling time started at <sup>2</sup>H<sub>2</sub>O administration; refeeding begins 24 h later. M+4 not measured for BAs.

**Supplemental Table 7.** Mass isotopologue distributions associated with Figure 7.

| **Group** | **Analyte** | **n** | **M+0** | **M+1** | **M+2** | **M+3** | **M+4** |
|---|---|---|---|---|---|---|---|
| 21 h exp, WT | TCA | 5 | 0.944910<br>±0.004090 | 0.051820<br>±0.003190 | 0.003040<br>±0.001700 | 0.000224<br>±0.000389 | — |
| 21 h exp, SREBP2 Tg | TCA | 7 | 0.893130<br>±0.023490 | 0.091380<br>±0.015900 | 0.013090<br>±0.006010 | 0.002393<br>±0.001956 | — |
| 2 h exp, WT | TCA | 5 | 0.987840<br>±0.010960 | 0.011810<br>±0.010750 | 0.000441<br>±0.000321 | -0.000093<br>±0.000140 | — |
| 2 h exp, SREBP2 Tg | TCA | 4 | 0.983660<br>±0.002900 | 0.015260<br>±0.003100 | 0.000999<br>±0.000728 | 0.000082<br>±0.000230 | — |
| 21 h exp, WT | TCDCA | 5 | 0.897910<br>±0.018569 | 0.090337<br>±0.013658 | 0.010060<br>±0.004452 | 0.001693<br>±0.000876 | — |
| 21 h exp, SREBP2 Tg | TCDCA | 7 | 0.772179<br>±0.026048 | 0.174574<br>±0.014316 | 0.044362<br>±0.009354 | 0.008888<br>±0.004961 | — |
| 2 h exp, WT | TCDCA | 5 | 0.965040<br>±0.012472 | 0.033460<br>±0.012160 | 0.001390<br>±0.000812 | 0.000100<br>±0.000197 | — |
| 2 h exp, SREBP2 Tg | TCDCA | 4 | 0.937075<br>±0.004698 | 0.055188<br>±0.004622 | 0.006750<br>±0.001114 | 0.001025<br>±0.000443 | — |
| 21 h exp, WT | Chol. m/z 247 | 5 | 0.963340<br>±0.017730 | 0.029500<br>±0.013200 | 0.006430<br>±0.004120 | 0.000740<br>±0.000446 | 0.000030<br>±0.000045 |
| 21 h exp, SREBP2 Tg | Chol. m/z 247 | 7 | 0.810790<br>±0.025650 | 0.139340<br>±0.026750 | 0.041490<br>±0.007340 | 0.007621<br>±0.004014 | 0.000743<br>±0.000932 |
| 2 h exp, WT | Chol. m/z 247 | 5 | 0.998780<br>±0.000690 | 0.001150<br>±0.000610 | 0.000020<br>±0.000027 | 0.000050<br>±0.000071 | 0.000000<br>±0.000000 |
| 2 h exp, SREBP2 Tg | Chol. m/z 247 | 4 | 0.971580<br>±0.003740 | 0.022140<br>±0.002850 | 0.005438<br>±0.000810 | 0.000863<br>±0.000138 | 0.000013<br>±0.000025 |

mean ± SD

**Supplemental Table 8.**
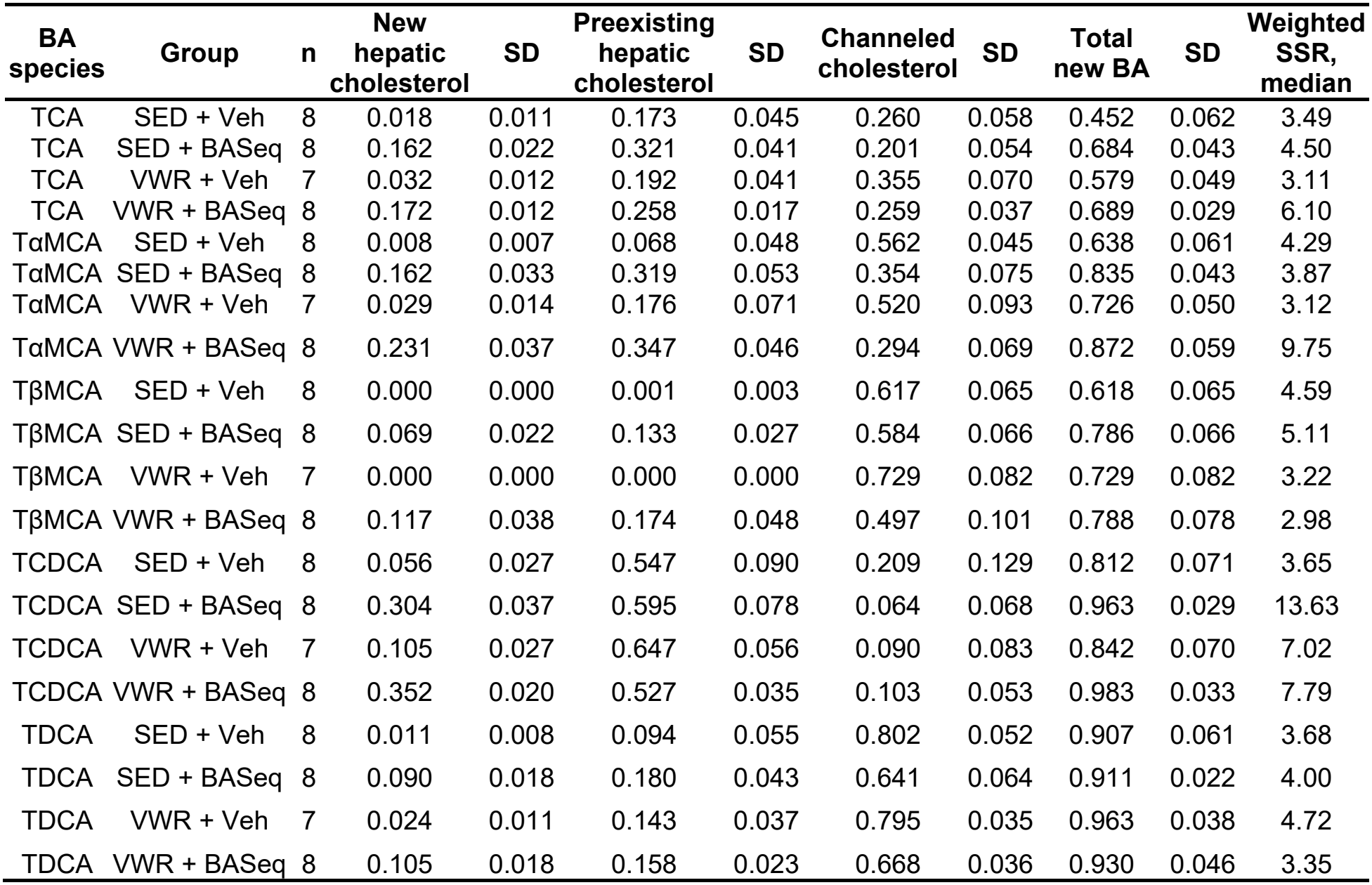
Cholesterol sources contributing to synthesis of taurine-conjugated bile acid species.

**Supplemental Table 9.** Reaction equations and hydrogen atom mappings for stationary and kinetic BA models.

| **Reaction ID and description** | **Reaction equation and hydrogen atom mapping** |
|---|---|
| **A. Stationary BA synthesis model (Fig. 5E; TCA shown)** |  |
| **R1** Labeled water input | D2O.source (A) → P (A) |
| **R2** Unlabeled water input | H<sub>2</sub>O (A) → P (A) |
| **R3** Hydrogen precursor removal | P (A) → H.sink (A) |
| **R4** Hepatic cholesterol synthesis | P (A) + P (B) + P (C) + P (D) + P (E) + P (F) + P (G) + P (H) + P (I) + P (J) + P (K) + P (L) + P (M) + P (N) + P (O) + P (P) + P (Q) + P (R) + P (S) + P (T) + P (U) + P (V) + P (W) + P (X) + P (Y) + P (Z) + P (a) + P (b) + P (c) + P (d) → Chol.obs (ABCDEFGHIJKLMNOPQRSTUVWXYZabcd) |
| **R5** Preexisting hepatic cholesterol input | Chol.pre (ABCDEFGHIJKLMNOPQRSTUVWXYZabcd) → Chol.obs (ABCDEFGHIJKLMNOPQRSTUVWXYZabcd) |
| **R6** BA synthesis from hepatic cholesterol | P (e) + P (f) + P (g) + Chol.obs (ABCDEFGHIJKLMNOPQRSTUVWXYZabcd) → BA.new (efgDEFGHIJKLMNOPQRSTUVWXY) + P (A) + P (B) + P (C) + P (Z) + P (a) + P (b) + P (c) + P (d) |
| **R7** BA synthesis from channeled cholesterol | P (e) + P (f) + P (g) + Chol.chan (ABCDEFGHIJKLMNOPQRSTUVWXYZabcd) → BA.new (efgDEFGHIJKLMNOPQRSTUVWXY) + P (A) + P (B) + P (C) + P (Z) + P (a) + P (b) + P (c) + P (d) |
| **R8** Total newly synthesized BA | BA.new (ABCDEFGHIJKLMNOPQRSTUVWXY) → BA.liver (ABCDEFGHIJKLMNOPQRSTUVWXY) |
| **R9** Preexisting BA input | BA.pre (efgDEFGHIJKLMNOPQRSTUVWXY) → BA.liver (efgDEFGHIJKLMNOPQRSTUVWXY) |
| **R10** Total hepatic BA output | BA.liver (ABCDEFGHIJKLMNOPQRSTUVWXY) → BA.sink (ABCDEFGHIJKLMNOPQRSTUVWXY) |
| **Reaction ID and description** | **Reaction equation and hydrogen atom mapping** |
| **B. Common body-water and hepatic cholesterol reactions (all kinetic models)** |  |
| **v1** Unlabeled water input | H<sub>2</sub>O (A) → P (A) |
| **v2** Body-water turnover | P (A) → H.sink (A) |
| **v3** Enriched drinking-water input | DW (A) → P (A) |
| **v4** Hepatic cholesterol synthesis | P (A) + P (B) + P (C) + P (D) + P (E) + P (F) + P (G) + P (H) + P (I) + P (J) + P (K) + P (L) + P (M) + P (N) + P (O) + P (P) + P (Q) + P (R) + P (S) + P (T) + P (U) + P (V) + P (W) + P (X) + P (Y) + P (Z) + P (a) + P (b) + P (c) + P (d) → Chol.obs (ABCDEFGHIJKLMNOPQRSTUVWXYZabcd) |
| **v5** Hepatic cholesterol turnover | Chol.obs (ABCDEFGHIJKLMNOPQRSTUVWXYZabcd) → Chol.sink (ABCDEFGHIJKLMNOPQRSTUVWXYZabcd) |
| **a1** Transfer of hepatic cholesterol labeling | 0 Chol.obs (ABCDEFGHIJKLMNOPQRSTUVWXYZabcd) → Chol.liver (ABCDEFGHIJKLMNOPQRSTUVWXYZabcd) |
| **C. Individual BA models (Fig. 6A)** |  |
| **v6** TCA, TαMCA, TβMCA: synthesis from hepatic cholesterol | P (e) + P (f) + P (g) + Chol.liver (ABCDEFGHIJKLMNOPQRSTUVWXYZabcd) → BA (efgDEFGHIJKLMNOPQRSTUVWXY) + P (A) + P (B) + P (C) + P (Z) + P (a) + P (b) + P (c) + P (d) |
| **v7** TCA, TαMCA, TβMCA: synthesis from channeled cholesterol | P (e) + P (f) + P (g) + Chol.chan (ABCDEFGHIJKLMNOPQRSTUVWXYZabcd) → BA (efgDEFGHIJKLMNOPQRSTUVWXY) + P (A) + P (B) + P (C) + P (Z) + P (a) + P (b) + P (c) + P (d) |
| **v8** TCA, TαMCA, TβMCA: turnover | BA (ABCDEFGHIJKLMNOPQRSTUVWXY) → BA.sink (ABCDEFGHIJKLMNOPQRSTUVWXY) |
| **v6** TCDCA: synthesis from hepatic cholesterol | P (e) + P (f) + P (g) + Chol.liver (ABCDEFGHIJKLMNOPQRSTUVWXYZabcd) → CDCA (efgDEFGHIJKLMNOPQRSTUVWXYZ) + P (A) + P (B) + P (C) + P (a) + P (b) + P (c) + P (d) |
| **v7** TCDCA: synthesis from channeled cholesterol | P (e) + P (f) + P (g) + Chol.chan (ABCDEFGHIJKLMNOPQRSTUVWXYZabcd) → CDCA (efgDEFGHIJKLMNOPQRSTUVWXYZ) + P (A) + P (B) + P (C) + P (a) + P (b) + P (c) + P (d) |
| **v8** TCDCA: turnover | CDCA (ABCDEFGHIJKLMNOPQRSTUVWXYZ) → CDCA.sink (ABCDEFGHIJKLMNOPQRSTUVWXYZ) |
| **v6** TDCA: synthesis from hepatic cholesterol | P (e) + P (f) + P (g) + P (h) + P (i) + Chol.liver (ABCDEFGHIJKLMNOPQRSTUVWXYZabcd) → DCA (efghiDEFGHIJKLMNOPQRSTUVWX) + P (A) + P (B) + P (C) + P (a) + P (b) + P (c) + P (d) + P (Y) + P (Z) |
| **v7** TDCA: synthesis from channeled cholesterol | P (e) + P (f) + P (g) + P (h) + P (i) + Chol.chan (ABCDEFGHIJKLMNOPQRSTUVWXYZabcd) → DCA (efghiDEFGHIJKLMNOPQRSTUVWX) + P (A) + P (B) + P (C) + P (a) + P (b) + P (c) + P (d) + P (Y) + P (Z) |
| **v8** TDCA: turnover | DCA (ABCDEFGHIJKLMNOPQRSTUVWXYZ) → DCA.sink (ABCDEFGHIJKLMNOPQRSTUVWXYZ) |
| **Reaction ID and description** | **Reaction equation and hydrogen atom mapping** |
| **D. Consolidated CA-derived pathway (Fig. 6E)** |  |
| **v6** CA synthesis from hepatic cholesterol | P (e) + P (f) + P (g) + Chol.liver (ABCDEFGHIJKLMNOPQRSTUVWXYZabcd) → BA.CA (efgDEFGHIJKLMNOPQRSTUVWXY) + P (A) + P (B) + P (C) + P (Z) + P (a) + P (b) + P (c) + P (d) |
| **v7** CA synthesis from channeled cholesterol | P (e) + P (f) + P (g) + Chol.chan (ABCDEFGHIJKLMNOPQRSTUVWXYZabcd) → BA.CA (efgDEFGHIJKLMNOPQRSTUVWXY) + P (A) + P (B) + P (C) + P (Z) + P (a) + P (b) + P (c) + P (d) |
| **a2** Transfer of CA to the TCA pool | BA.CA (ABCDEFGHIJKLMNOPQRSTUVWXY) → TCA (ABCDEFGHIJKLMNOPQRSTUVWXY) |
| **v8** TCA turnover | TCA (ABCDEFGHIJKLMNOPQRSTUVWXY) → TCA.sink (ABCDEFGHIJKLMNOPQRSTUVWXY) |
| **v9** CA conversion to DCA | P (d) + P (e) + BA.CA (ABCDEFGHIJKLMNOPQRSTUVWXY) → TDCA (ABCDdeFGHIJKLMNOPQRSTUVWXY) + P (E) |
| **v10** TDCA turnover | TDCA (ABCDEFGHIJKLMNOPQRSTUVWXYZ) → TDCA.sink (ABCDEFGHIJKLMNOPQRSTUVWXYZ) |
| **E. Consolidated CDCA-derived pathway (Fig. 6F)** |  |
| **v6** CDCA synthesis from hepatic cholesterol | P (e) + P (f) + P (g) + Chol.liver (ABCDEFGHIJKLMNOPQRSTUVWXYZabcd) → BA.CDCA (efgDEFGHIJKLMNOPQRSTUVWXYZ) + P (A) + P (B) + P (C) + P (a) + P (b) + P (c) + P (d) |
| **v7** CDCA synthesis from channeled cholesterol | P (e) + P (f) + P (g) + Chol.chan (ABCDEFGHIJKLMNOPQRSTUVWXYZabcd) → BA.CDCA (efgDEFGHIJKLMNOPQRSTUVWXYZ) + P (A) + P (B) + P (C) + P (a) + P (b) + P (c) + P (d) |
| **a2** Combined cholesterol input to CDCA | BA.CDCA (ABCDEFGHIJKLMNOPQRSTUVWXYZ) → TCDCA (ABCDEFGHIJKLMNOPQRSTUVWXYZ) |
| **v8** TCDCA turnover | TCDCA (ABCDEFGHIJKLMNOPQRSTUVWXYZ) → TCDCA.sink (ABCDEFGHIJKLMNOPQRSTUVWXYZ) |
| **v9** CDCA conversion to αMCA | TCDCA (ABCDEFGHIJKLMNOPQRSTUVWXYZ) → TaMCA (ABCDEFGHIJKLMOPQRSTUVWXYZ) + P (N) |
| **v10** TαMCA turnover | TaMCA (ABCDEFGHIJKLMNOPQRSTUVWXY) → TaMCA.sink (ABCDEFGHIJKLMNOPQRSTUVWXY) |
| **v11** αMCA conversion to βMCA | TaMCA (ABCDEFGHIJKLMNOPQRSTUVWXY) → TbMCA (ABCDEFGHIJKLMNOPQRSTUVWXY) |
| **v12** TβMCA turnover | TbMCA (ABCDEFGHIJKLMNOPQRSTUVWXY) → TbMCA.sink (ABCDEFGHIJKLMNOPQRSTUVWXY) |

**Notation.** Letters in parentheses are mapped hydrogen positions; uppercase and lowercase letters are distinct. P denotes the body-water-derived hydrogen precursor, D2O.source and H_2_O denote labeled and unlabeled water inputs, respectively, and DW denotes enriched drinking water in the kinetic models. Chol.obs is the observed hepatic cholesterol pool; Chol.pre and Chol.chan denote preexisting hepatic and channeled cholesterol, respectively. BA.new, BA.pre, and BA.liver denote newly synthesized, preexisting, and total hepatic BA. The .sink states represent removal. BA labels refer to the modeled sterol moieties of the measured taurine conjugates.
**Stationary model.** Chol.pre, Chol.chan, and BA.pre are unlabeled sources. All reactions are irreversible; R10 was fixed at 100 and the remaining fluxes were free. For the representative TCA model, measurements were assigned to P (atom 1), Chol.obs (atoms 1–20, m/z 247), and BA.liver (atoms 1–25). Species-specific effective N values are described in the Methods and Supplemental Fig. 4. Measurement errors are given in the Methods.
**Kinetic model notation.** Chol.liver delivers labeling of Chol.obs into BA synthesis without consuming Chol.obs (zero substrate coefficient). Other symbols are defined in section A.
**Individual models.** TCA, TαMCA, and TβMCA share effective stoichiometries and are represented by BA in section C, with each species fitted separately. For fractional source contributions, the corresponding v8 flux measurement was set to 1. For turnover estimates (Fig. 6D; Supplemental Fig. 6D), the corresponding BA pool-size measurement was set to 100 arbitrary units.
**Consolidated models.** Both pathway models include the common reactions in section B. Only the respective CA- or CDCA-derived branch is active at once. The combined cholesterol input to each pathway (v6 + v7) was constrained to unity. Pool sizes of the taurine-conjugated BA species were estimated by the model. The intermediate states BA.CA and BA.CDCA were assigned zero pool sizes. The models assume that taurine-conjugated BAs have MIDs representative of their unconjugated counterparts.
**Atom mappings.** Reactions represent lumped labeling reactions (not complete biochemical reactions). IDs R1–R10 identify stationary model reactions; v1–v12 identify corresponding fluxes across kinetic model sections; a1 and a2 identify auxiliary reactions not depicted in Fig. 6.

**Supplemental Table 10.**
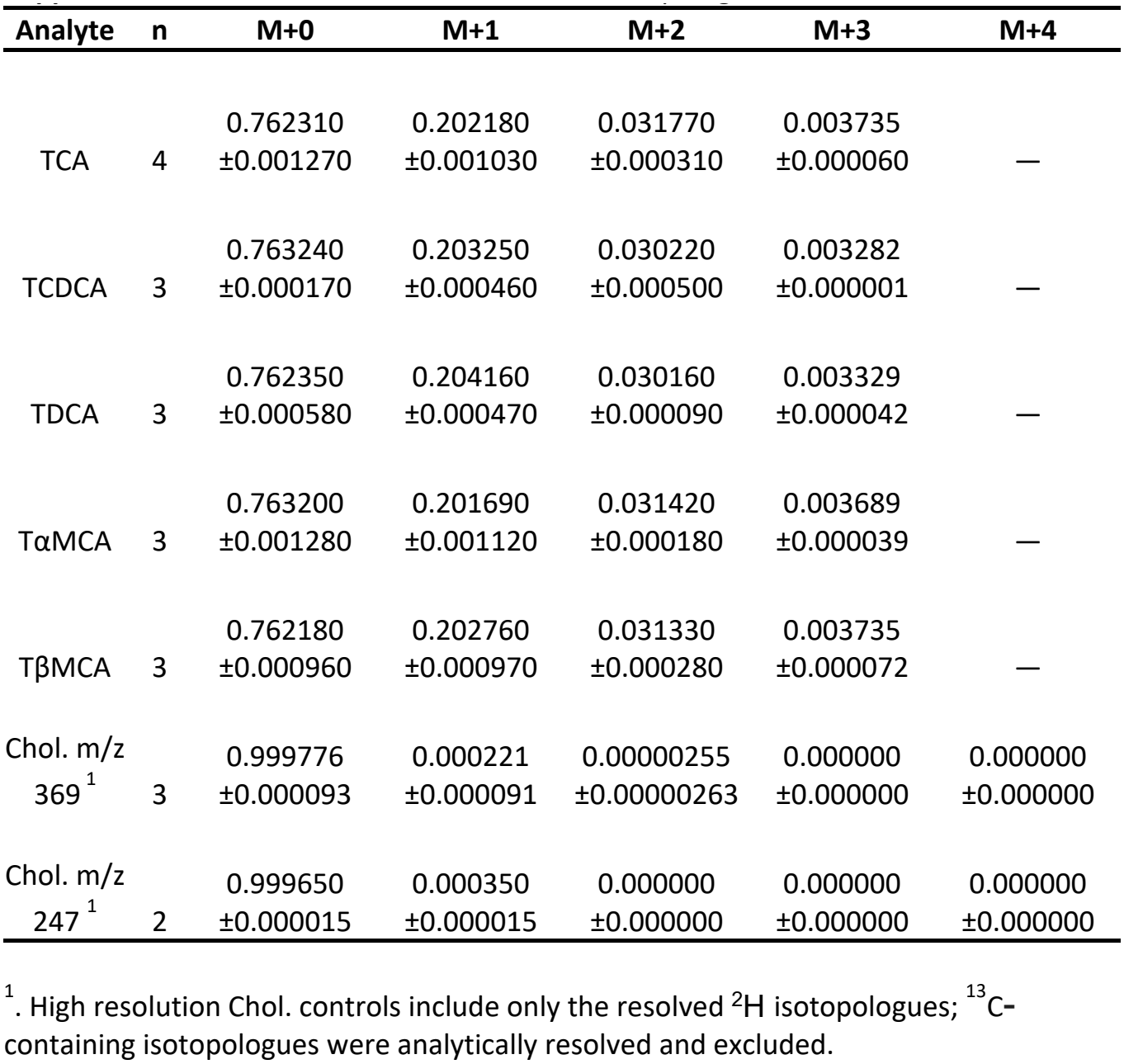
Unenriched liver mass isotopologue distributions.

| **Analyte** | **n** | **M+0** | **M+1** | **M+2** | **M+3** | **M+4** |
|---|---|---|---|---|---|---|
| TCA | 4 | 0.762310 ±0.001270 | 0.202180 ±0.001030 | 0.031770 ±0.000310 | 0.003735 ±0.000060 | — |
| TCDCA | 3 | 0.763240 ±0.000170 | 0.203250 ±0.000460 | 0.030220 ±0.000500 | 0.003282 ±0.000001 | — |
| TDCA | 3 | 0.762350 ±0.000580 | 0.204160 ±0.000470 | 0.030160 ±0.000090 | 0.003329 ±0.000042 | — |
| TαMCA | 3 | 0.763200 ±0.001280 | 0.201690 ±0.001120 | 0.031420 ±0.000180 | 0.003689 ±0.000039 | — |
| TβMCA | 3 | 0.762180 ±0.000960 | 0.202760 ±0.000970 | 0.031330 ±0.000280 | 0.003735 ±0.000072 | — |
| Chol. m/z 369<sup>1</sup> | 3 | 0.999776 ±0.000093 | 0.000221 ±0.000091 | 0.00000255 ±0.00000263 | 0.000000 ±0.000000 | 0.000000 ±0.000000 |
| Chol. m/z 247<sup>1</sup> | 2 | 0.999650 ±0.000015 | 0.000350 ±0.000015 | 0.000000 ±0.000000 | 0.000000 ±0.000000 | 0.000000 ±0.000000 |

<sup>1</sup>. High resolution Chol. controls include only the resolved <sup>2</sup>H isotopologues; <sup>13</sup>C-containing isotopologues were analytically resolved and excluded.

**Supplemental Table 11.**
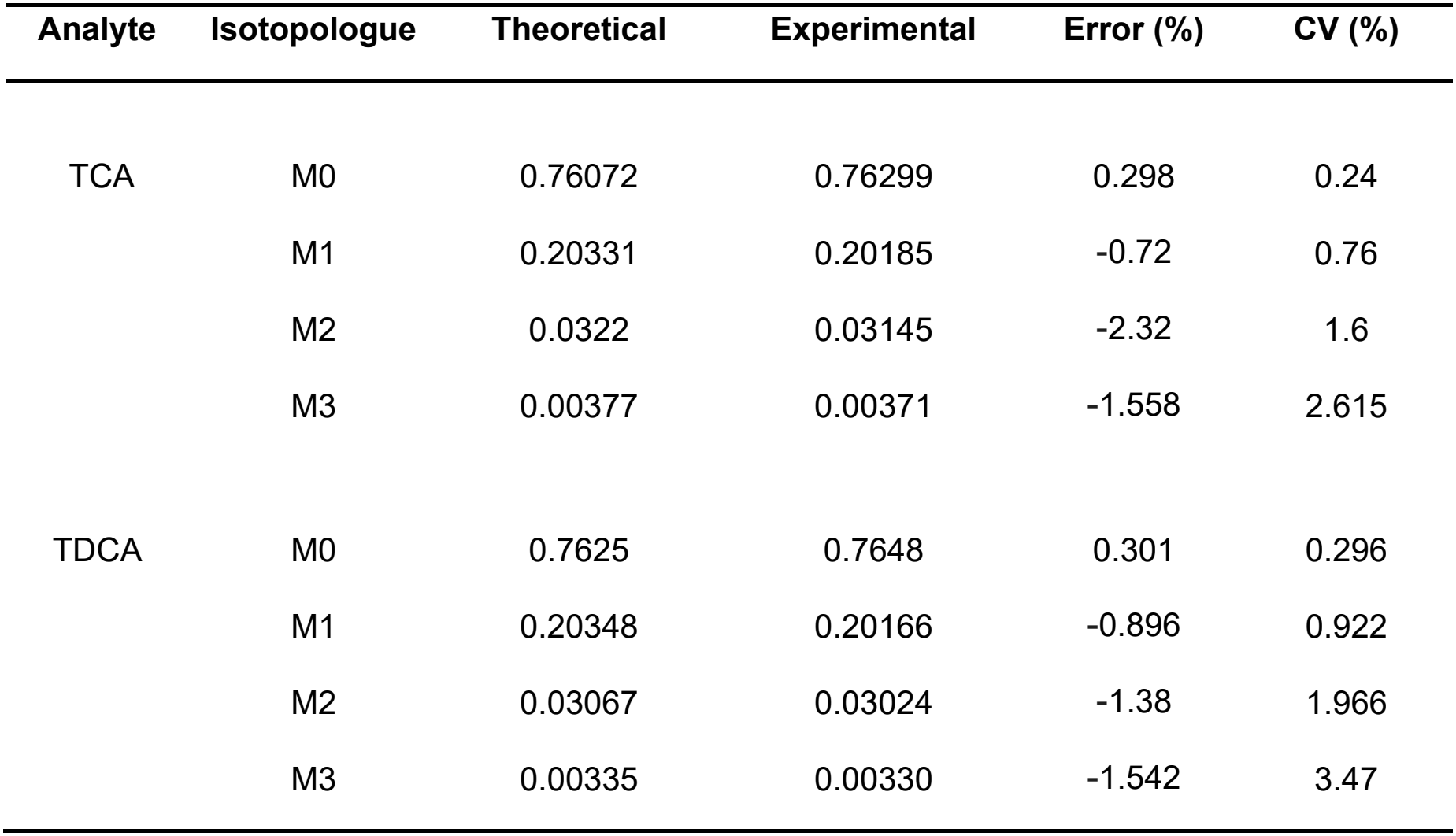
Theoretical versus measured natural-abundance MIDs of TCA and TDCA.

## Notes

### Competing Interest Statement

The authors have declared no competing interest.

## Reference

1 Dietschy, J. M. & Spady, D. K. Measurement of rates of cholesterol synthesis using tritiated water. J Lipid Res 25, 1469–1476 (1984).

2 Horton, J. D., Goldstein, J. L. & Brown, M. S. SREBPs: activators of the complete program of cholesterol and fatty acid synthesis in the liver. J. Clin. Invest. 109, 1125–1131 (2002).

3 Silvente-Poirot, S. & Poirot, M. Cancer. Cholesterol and cancer, in the balance. Science 343, 1445–1446 (2014). 10.1126/science.1252787

4 Saher, G. Cholesterol Metabolism in Aging and Age-Related Disorders. Annu Rev Neurosci 46, 59–78 (2023). 10.1146/annurev-neuro-091922-034237

5 Min, H. K. et al. Increased hepatic synthesis and dysregulation of cholesterol metabolism is associated with the severity of nonalcoholic fatty liver disease. Cell Metab 15, 665–674 (2012). 10.1016/j.cmet.2012.04.004

6 Goldstein, J. L. & Brown, M. S. A century of cholesterol and coronaries: from plaques to genes to statins. Cell 161, 161–172 (2015). 10.1016/j.cell.2015.01.036

7 Russell, D. W. Fifty years of advances in bile acid synthesis and metabolism. J Lipid Res 50 **Suppl**, S120–125 (2009). 10.1194/jlr.R800026-JLR200

8 Yu, L. et al. Disruption of Abcg5 and Abcg8 in mice reveals their crucial role in biliary cholesterol secretion. Proc Natl Acad Sci U S A 99, 16237–16242 (2002). 10.1073/pnas.252582399

9 Small, D. M. Role of ABC transporters in secretion of cholesterol from liver into bile. Proc Natl Acad Sci U S A 100, 4–6 (2003). 10.1073/pnas.0237205100

10 Russell, D. W. The enzymes, regulation, and genetics of bile acid synthesis. Annu Rev Biochem 72, 137–174 (2003). 10.1146/annurev.biochem.72.121801.161712

11 Ahmad, T. R. & Haeusler, R. A. Bile acids in glucose metabolism and insulin signalling -mechanisms and research needs. Nat Rev Endocrinol 15, 701–712 (2019). 10.1038/s41574-019-0266-7

12 de Boer, J. F., Bloks, V. W., Verkade, E., Heiner-Fokkema, M. R. & Kuipers, F. New insights in the multiple roles of bile acids and their signaling pathways in metabolic control. Curr Opin Lipidol 29, 194–202 (2018). 10.1097/mol.0000000000000508

13 Perino, A. & Schoonjans, K. Metabolic Messengers: bile acids. Nature Metabolism 4, 416–423 (2022). 10.1038/s42255-022-00559-z

14 Kliewer, S. A. & Mangelsdorf, D. J. Bile Acids as Hormones: The FXR-FGF15/19 Pathway. Digestive diseases (Basel, Switzerland) 33, 327–331 (2015). 10.1159/000371670

15 Botham, K. M. & Bravo, E. The role of lipoprotein cholesterol in biliary steroid secretion. Studies with in vivo experimental models. Progress in Lipid Research 34, 71–97 (1995). 10.1016/0163-7827(94)00007-9

16 Kempen, H. J., Vos Van Holstein, M. & De Lange, J. Bile acids and lipids in isolated rat hepatocytes. II. Source of cholesterol used for bile acid formation, estimated by incorporation of tritium from tritiated water, and by the effect of ML-236B. Journal of Lipid Research 24, 316–323 (1983).

17 Long, T. T., Jakoi, L., Stevens, R. & Quarfordt, S. The sources of rat biliary cholesterol and bile acid. Journal of Lipid Research 19, 872–878 (1978).

18 Scheibner, J. et al. Bile acid synthesis from newly synthesized vs. preformed cholesterol precursor pools in the rat. Hepatology 17, 1095–1102 (1993).

19 Schwartz, C. C. et al. Multicompartmental Analysis of Cholesterol Metabolism in Man: CHARACTERIZATION OF THE HEPATIC BILE ACID AND BILIARY CHOLESTEROL PRECURSOR SITES. The Journal of Clinical Investigation 61, 408–423 (1978). 10.1172/JCI108952

20 Bravo, E., et al. The contribution of lipoprotein cholesterol to hepatic precursor pools for bile acid synthesis. Biochemical Society Transactions 20, 338S–338S (1992). 10.1042/bst020338s

21 Bandsma, R. H. et al. The contribution of newly synthesized cholesterol to bile salt synthesis in rats quantified by mass isotopomer distribution analysis. Biochim Biophys Acta 1483, 343–351 (2000). 10.1016/s1388-1981(99)00192-4

22 Halpern, K. B. et al. Single-cell spatial reconstruction reveals global division of labour in the mammalian liver. Nature 542, 352–356 (2017). 10.1038/nature21065

23 Robins, S. J., Fasulo, J. M., Lessard, P. D. & Patton, G. M. Hepatic cholesterol synthesis and the secretion of newly synthesized cholesterol in bile. Biochem J 289 (Pt 1), 41–44 (1993). 10.1042/bj2890041

24 Mercer, K. E. et al. Exercise training and diet-induced weight loss increase markers of hepatic bile acid (BA) synthesis and reduce serum total BA concentrations in obese women. Am J Physiol Endocrinol Metab 320, E864–e873 (2021). 10.1152/ajpendo.00644.2020

25 Kugler, B. A. et al. Aerobic Capacity and Exercise Mediate Protection Against Hepatic Steatosis via Enhanced Bile Acid Metabolism. Function (Oxf) 6 (2025). 10.1093/function/zqaf019

26 Meissner, M. et al. Voluntary wheel running increases bile acid as well as cholesterol excretion and decreases atherosclerosis in hypercholesterolemic mice. Atherosclerosis 218, 323–329 (2011). 10.1016/j.atherosclerosis.2011.06.040

27 Rosenkilde, M., Rygaard, L., Nordby, P., Nielsen, L. B. & Stallknecht, B. Exercise and weight loss effects on cardiovascular risk factors in overweight men. J Appl Physiol (1985) 125, 901–908 (2018). 10.1152/japplphysiol.01092.2017

28 Meissner, M., Nijstad, N., Kuipers, F. & Tietge, U. J. Voluntary exercise increases cholesterol efflux but not macrophage reverse cholesterol transport in vivo in mice. Nutrition & metabolism 7, 54 (2010).

29 Pinto, P. R. et al. Aerobic exercise training enhances the in vivo cholesterol trafficking from macrophages to the liver independently of changes in the expression of genes involved in lipid flux in macrophages and aorta. Lipids Health Dis 14, 109 (2015). 10.1186/s12944-015-0093-3

30 Lakshmanan, M. R. & Veech, R. L. Measurement of rate of rat liver sterol synthesis in vivo using tritiated water. J Biol Chem 252, 4667–4673 (1977).

31 Diraison, F., Pachiaudi, C. & Beylot, M. Measuring Lipogenesis and Cholesterol Synthesis in Humans with Deuterated Water: Use of Simple Gas Chromatographic/Mass Spectrometric Techniques. Journal of Mass Spectrometry 32, 81–86 (1997). 10.1002/(sici)1096-9888(199701)32:1<81::Aid-jms454>3.0.Co;2-2

32 Lee, W. N. et al. Measurement of fractional lipid synthesis using deuterated water (2H2O) and mass isotopomer analysis. Am J Physiol Endocrinol Metab 266, E372–383 (1994).

33 Lee, W. N. et al. In vivo measurement of fatty acids and cholesterol synthesis using D2O and mass isotopomer analysis. Am J Physiol 266, E699–708 (1994). 10.1152/ajpendo.1994.266.5.E699

34 Kelleher, J. K. et al. Isotopomer spectral analysis of cholesterol synthesis: applications in human hepatoma cells. Am J Physiol 266, E384–395 (1994). 10.1152/ajpendo.1994.266.3.E384

35 Ugele, B. et al. Heterogeneity of rat liver parenchyma in cholesterol 7 alpha-hydroxylase and bile acid synthesis. Biochem J 276 (Pt 1), 73–77 (1991). 10.1042/bj2760073

36 Hulzebos, C. V. et al. Measurement of parameters of cholic acid kinetics in plasma using a microscale stable isotope dilution technique: application to rodents and humans. J Lipid Res 42, 1923–1929 (2001).

37 Fu, X. et al. Measurement of lipogenic flux by deuterium resolved mass spectrometry. Nat Commun 12, 3756 (2021). 10.1038/s41467-021-23958-4

38 Xia, M., Chandrasekaran, P., Rong, S., Fu, X. & Mitsche, M. A. Hepatic deletion of Mboat7 (LPIAT1) causes activation of SREBP-1c and fatty liver. J Lipid Res 62, 100031 (2021). 10.1194/jlr.RA120000856

39 Diraison, F., Pachiaudi, C. & Beylot, M. In vivo measurement of plasma cholesterol and fatty acid synthesis with deuterated water: determination of the average number of deuterium atoms incorporated. Metabolism 45, 817–821 (1996). 10.1016/s0026-0495(96)90152-3

40 Belew, G. D. et al. Transfer of glucose hydrogens via acetyl-CoA, malonyl-CoA, and NADPH to fatty acids during de novo lipogenesis. J Lipid Res 60, 2050–2056 (2019). 10.1194/jlr.RA119000354

41 Zhang, Z., Chen, L., Liu, L., Su, X. & Rabinowitz, J. D. Chemical Basis for Deuterium Labeling of Fat and NADPH. J Am Chem Soc 139, 14368–14371 (2017). 10.1021/jacs.7b08012

42 Wallace, M. & Metallo, C. M. Tracing insights into de novo lipogenesis in liver and adipose tissues. Semin Cell Dev Biol (2020). 10.1016/j.semcdb.2020.02.012

43 Duarte, J. A. et al. A high-fat diet suppresses de novo lipogenesis and desaturation but not elongation and triglyceride synthesis in mice. J Lipid Res 55, 2541–2553 (2014). 10.1194/jlr.M052308

44 Bloch, K. E., Berg, B. N. & Rittenberg, D. THE BIOLOGICAL CONVERSION OF CHOLESTEROL TO CHOLIC ACID. Journal of Biological Chemistry 149, 511–517 (1943).

45 Alnouti, Y., Csanaky, I. L. & Klaassen, C. D. Quantitative-profiling of bile acids and their conjugates in mouse liver, bile, plasma, and urine using LC-MS/MS. J Chromatogr B Analyt Technol Biomed Life Sci 873, 209–217 (2008). 10.1016/j.jchromb.2008.08.018

46 van Dijk, M. C., Pieters, M. & van Berkel, T. J. Kinetics of biliary secretion of chylomicron remnant cholesterol (esters) in the rat. Eur J Biochem 211, 781–787 (1993). 10.1111/j.1432-1033.1993.tb17609.x

47 Smit, M. J. et al. Effects of dietary cholesterol on bile formation and hepatic processing of chylomicron remnant cholesterol in the rat. Hepatology 17, 445–454 (1993).

48 Pieters, M. N. et al. Selective uptake of cholesteryl esters from apolipoprotein-E-free high-density lipoproteins by rat parenchymal cells in vivo is efficiently coupled to bile acid synthesis. Biochem J 280 (Pt 2), 359–365 (1991). 10.1042/bj2800359

49 Fruhwürth, S. et al. Differential basolateral-apical distribution of scavenger receptor, class B, type I in cultured cells and the liver. Histochem Cell Biol 142, 645–655 (2014). 10.1007/s00418-014-1251-9

50 Schleicher, J. et al. Zonation of hepatic fatty acid metabolism - The diversity of its regulation and the benefit of modeling. Biochim Biophys Acta 1851, 641–656 (2015). 10.1016/j.bbalip.2015.02.004

51 Puchowicz, M. A. et al. Zonation of acetate labeling across the liver: implications for studies of lipogenesis by MIDA. Am J Physiol 277, E1022–1027 (1999). 10.1152/ajpendo.1999.277.6.E1022

52 Bederman, I. R. et al. In Vitro Modeling of Fatty Acid Synthesis under Conditions Simulating the Zonation of Lipogenic [13C]Acetyl-CoA Enrichment in the Liver*. Journal of Biological Chemistry 279, 43217–43226 (2004). 10.1074/jbc.M403837200

53 Bederman, I. R. et al. Zonation of labeling of lipogenic acetyl-CoA across the liver: implications for studies of lipogenesis by mass isotopomer analysis. J Biol Chem 279, 43207–43216 (2004). 10.1074/jbc.M403838200

54 Beher, W. T., Filus, A. M., Rao, B. & Beher, M. E. A comparative study of bile acid metabolism in the rat, mouse, hamster, and gerbil. Proc Soc Exp Biol Med 130, 1067–1074 (1969). 10.3181/00379727-130-33722

55 de Boer, J. F. et al. A human-like bile acid pool induced by deletion of hepatic Cyp2c70 modulates effects of FXR activation in mice. J Lipid Res 61, 291–305 (2020). 10.1194/jlr.RA119000243

56 Sudo, K. et al. Quantifying Forms and Functions of Enterohepatic Bile Acid Pools in Mice. Cell Mol Gastroenterol Hepatol 18, 101392 (2024). 10.1016/j.jcmgh.2024.101392

57 Sayin, S. I. et al. Gut microbiota regulates bile acid metabolism by reducing the levels of tauro-beta-muricholic acid, a naturally occurring FXR antagonist. Cell Metab 17, 225–235 (2013). 10.1016/j.cmet.2013.01.003

58 Mitropoulos, K. A., Myant, N. B., Gibbons, G. F., Balasubramaniam, S. & Reeves, B. E. Cholesterol precursor pools for the synthesis of cholic and chenodeoxycholic acids in rats. Journal of Biological Chemistry 249, 6052–6056 (1974).

59 Horton, J. D. et al. Activation of cholesterol synthesis in preference to fatty acid synthesis in liver and adipose tissue of transgenic mice overproducing sterol regulatory element-binding protein-2. J Clin Invest 101, 2331–2339 (1998). 10.1172/jci2961

60 Horton, J. D. et al. Combined analysis of oligonucleotide microarray data from transgenic and knockout mice identifies direct SREBP target genes. Proceedings of the National Academy of Sciences 100, 12027–12032 (2003). doi:10.1073/pnas.1534923100

61 Rong, S. et al. Expression of SREBP-1c Requires SREBP-2-mediated Generation of a Sterol Ligand for LXR in Livers of Mice. Elife 6 (2017). 10.7554/eLife.25015

62 de Boer, J. F., Kuipers, F. & Groen, A. K. Cholesterol Transport Revisited: A New Turbo Mechanism to Drive Cholesterol Excretion. Trends Endocrinol Metab 29, 123–133 (2018). 10.1016/j.tem.2017.11.006

63 Meissner, M. et al. Bile acid sequestration normalizes plasma cholesterol and reduces atherosclerosis in hypercholesterolemic mice. No additional effect of physical activity. Atherosclerosis 228, 117–123 (2013). 10.1016/j.atherosclerosis.2013.02.021

64 Maugeais, C., Annema, W., Blum, D., Mary, J. L. & Tietge, U. J. rHDL administration increases reverse cholesterol transport in mice, but is not additive on top of ezetimibe or cholestyramine treatment. Atherosclerosis 229, 94–101 (2013). 10.1016/j.atherosclerosis.2013.04.009

65 Singer, II et al. Hydroxymethylglutaryl-coenzyme A reductase-containing hepatocytes are distributed periportally in normal and mevinolin-treated rat livers. Proc Natl Acad Sci U S A 81, 5556–5560 (1984). 10.1073/pnas.81.17.5556

66 Twisk, J. et al. Heterogeneous expression of cholesterol 7 alpha-hydroxylase and sterol 27-hydroxylase genes in the rat liver lobulus. J Clin Invest 95, 1235–1243 (1995). 10.1172/jci117773

67 Stellaard, F., Sackmann, M., Sauerbruch, T. & Paumgartner, G. Simultaneous determination of cholic acid and chenodeoxycholic acid pool sizes and fractional turnover rates in human serum using 13C-labeled bile acids. J Lipid Res 25, 1313–1319 (1984).

68 Everson, G. T. Steady-state kinetics of serum bile acids in healthy human subjects: single and dual isotope techniques using stable isotopes and mass spectrometry. J Lipid Res 28, 238–252 (1987).

69 Schwartz, C. C., Zech, L. A., VandenBroek, J. M. & Cooper, P. S. Cholesterol kinetics in subjects with bile fistula. Positive relationship between size of the bile acid precursor pool and bile acid synthetic rate. The Journal of Clinical Investigation 91, 923–938 (1993). 10.1172/JCI116314

70 Brufau, G. et al. Improved glycemic control with colesevelam treatment in patients with type 2 diabetes is not directly associated with changes in bile acid metabolism. Hepatology 52, 1455–1464 (2010). 10.1002/hep.23831

71 Han, J. et al. Metabolic profiling of bile acids in human and mouse blood by LC-MS/MS in combination with phospholipid-depletion solid-phase extraction. Anal Chem 87, 1127–1136 (2015). 10.1021/ac503816u

72 Fernandez, C. A., Des Rosiers, C., Previs, S. F., David, F. & Brunengraber, H. Correction of 13C mass isotopomer distributions for natural stable isotope abundance. Journal of mass spectrometry : JMS 31, 255–262 (1996). 10.1002/(sici)1096-9888(199603)31:3<255::aid-jms290>3.0.co;2-3

73 Shah, V., Herath, K., Previs, S. F., Hubbard, B. K. & Roddy, T. P. Headspace analyses of acetone: a rapid method for measuring the 2H-labeling of water. Anal Biochem 404, 235–237 (2010). 10.1016/j.ab.2010.05.010

74 Young, J. D. INCA: a computational platform for isotopically non-stationary metabolic flux analysis. Bioinformatics 30, 1333–1335 (2014). 10.1093/bioinformatics/btu015

75 Rahim, M. et al. INCA 2.0: A tool for integrated, dynamic modeling of NMR- and MS-based isotopomer measurements and rigorous metabolic flux analysis. Metab Eng 69, 275–285 (2022). 10.1016/j.ymben.2021.12.009

76 Ridlon, J. M., Kang, D.-J. & Hylemon, P. B. Bile salt biotransformations by human intestinal bacteria. Journal of Lipid Research 47, 241–259 (2006). 10.1194/jlr.R500013-JLR200

